# Distributed encoding of behavioral variables in auditory cortex shows structured laminar and subregional organization

**DOI:** 10.64898/2026.12.09.772759

**Authors:** Mingxuan Wang, Patrick O. Kanold

## Abstract

Sensory decision-making requires transforming sensory input into a motor choice by linking sensory and task-relevant information. Which neurons support this integration and whether they are enriched in certain cortical areas remains unclear. Here we performed in vivo 2-photon imaging of more than 200,000 neurons across different subregions, layers, and projection-defined populations of the mouse auditory cortex during ∼400 sessions of a two-alternative forced-choice task. Sensory, motor, and outcome information emerged sequentially, with sensory information flowing from deeper to superficial layers, consistent with a canonical processing pathway. By contrast, motor and outcome information propagated in opposite directions in higher-order subregions. Neurons encoding sensory, motor, or outcome information were broadly distributed across subregions and layers. Similarly, associative neurons encoding both sensory stimuli and motor outputs reflected learned task rules and were also distributed broadly, supporting parallel processing during decision-making. Projection-specific analysis revealed that corticostriatal neurons were more associative and encoded sensory and motor information faster than other excitatory neurons, suggesting specialized roles in sensorimotor integration. In contrast, orbitofrontal cortex-projecting neurons showed rapid sensory encoding but limited functional enrichment consistent with output-specific signaling. Analysis of the activity correlations further revealed homogeneous, antagonistic, and parallel functional circuits for sensory, motor, and outcome encoding, respectively. Together, our results suggest a distributed, yet structured auditory cortical architecture tuned to learned behavioral demands.

## Introduction

Sensory decision-making requires transforming sensory input into a motor choice by linking sensory and task-relevant information. Such sensorimotor integration is essential for survival and enables animals to transform sensory inputs into adaptive behaviors, decisions, and predictions about future outcomes. Sensorimotor integration requires extensive communication between brain regions(*1*) involved in sensory processing(*2*), outcome prediction(*3*), motor control(*4*), and the refinement of sensorimotor mappings based on feedback(*5*). Which neurons support this integration and whether they are enriched in certain cortical areas remains unclear.

Sensory cortices occupy a key initial position(*6, 7*) as the first cortical area in sensorimotor processing(*8*), as primary sensory cortices can encode not only stimulus features, but also movement- and choice-related information during behavior(*9–17*). Moreover, primary sensory areas already contain neurons linking sensory stimuli to behavioral choices(*18*), suggesting that such neurons jointly representing sensory and behavioral information may support the establishment of learned sensorimotor associations.

The auditory cortex (ACtx) contains tonotopically organized subfields, including A1, secondary auditory cortex (A2), and anterior auditory field (AAF), as well as non-tonotopic fields, including the dorsal medial (DM), dorsal anterior (DA), and dorsal posterior (DP) fields(*19–21*). The ACtx subregions play diverse roles in auditory associative behaviors, such as the dynamic encoding of various task features in A1 and other higher-order regions(*18, 22–33*), and the responses and communication between subfields are shaped by learning(*20*).

In parallel to the subfield organization, sensory cortices are organized into layers that support hierarchical computations(*34*) with sensory information flowing from the main input layer 4 (L4), to the integrative layer 2/3 (L2/3), and then to the output layer 5 (L5)(*35*), which targets structures vital to sensory-guided behaviors(*36–38*). Studies in the visual (*39*), somatosensory(*40, 41*), and auditory cortices(*42, 43*) suggested that sensory and task-related signals are differentially encoded across layers.

However, whether neurons that associate sensory and task information are broadly distributed across layers or areas, or preferentially form specific cortical circuits, remains unclear. Addressing this question requires behavioral paradigms that can dissociate sensory representations from their associated motor responses. To overcome these limitations and to identify associative neurons, we trained mice on a two-alternative forced-choice (2AFC) task with symmetric sensorimotor mappings and differing task contingencies. In the 2AFC task, sensory input was decoupled from motor output, which supports analysis of associative neurons, enabling comparison of bidirectional movements (e.g., each stimulus could be associated with opposite actions), and identification of motor signals. We collected a comprehensive dataset of the functional responses of 204,959 neurons across 376 two-photon calcium imaging sessions in different ACtx subareas and layers of mice with broad genetic labeling of excitatory neurons, and projection-based labeling of corticostriatal neurons(*44–46*) and orbitofrontal cortex (OFC) projecting neurons to image circuits involved in decision-making(*47, 48*) and reinforcement learning(*49–51*). We also imaged both hemispheres to identify potential lateralization. This approach enabled us to map how sensory, motor, and outcome information is organized and associated across ACtx during learned behavior.

We found that excitatory neurons encoding sensory, motor, or outcome variables were present across all ACtx subregions and layers. Associative neurons encoding both sensory stimuli and motor outputs reflected the learned sensorimotor mapping rules and were also abundant and broadly distributed. Projection-specific imaging revealed that associative neurons were enriched in corticostriatal but not OFC-projecting neurons. The laminar appearance of sensory information in A1 reflected the canonical sensory processing pathway, while higher-order areas showed a reversed flow direction for motor and outcome information, indicating the unique roles of higher-order areas in sensorimotor integration. Neurons encoding motor but not sensory information showed hemispheric response biases. Moreover, corticostriatal and OFC-projecting neurons were found to have faster motor or sensory encoding, suggesting that these cells might reside in the core sensorimotor integration circuit. Correlation analysis revealed homogeneous, antagonistic, and parallel functional circuits for sensory, motor, and outcome encoding, respectively. Together, our results reveal a distributed yet structured large-scale organization of task-related signals in ACtx, that reflects the learned task.

## Results

### Mice reliably perform 2AFC discrimination task with different task contingencies

To investigate the subregional and laminar encoding differences in ACtx during learned behavior, we trained mice on a 2AFC task where they were required to discriminate between low-frequency (10 kHz) and high-frequency (40 kHz) tones and report their choices by turning a wheel to the left or right (Fig. 1A)(*20*). Rewards were given immediately after the correct choices. This task structure indirectly decouples sensory input from motor output by supporting analysis of associative neurons, enabling comparison of bidirectional movements (e.g., each stimulus could be associated with opposite actions), and identification of motor signals. Moreover, using a wheel instead of dual waterspouts dissociates rewards from choices; e.g., the action of reporting a choice (wheel-turning) differs from the action of consuming the reward (licking), allowing a separation of motor and outcome signals(*20*). Importantly, we trained two separate cohorts of mice on opposite task contingencies to minimize potential bias introduced by the task rules that paired different sensory inputs with motor outputs as the rewarded association. In contingency 0, the low-frequency tone is associated with left turning and the high-frequency tone with right turning as correct choices, while the opposite association is made in contingency 1.

**Fig. 1.**
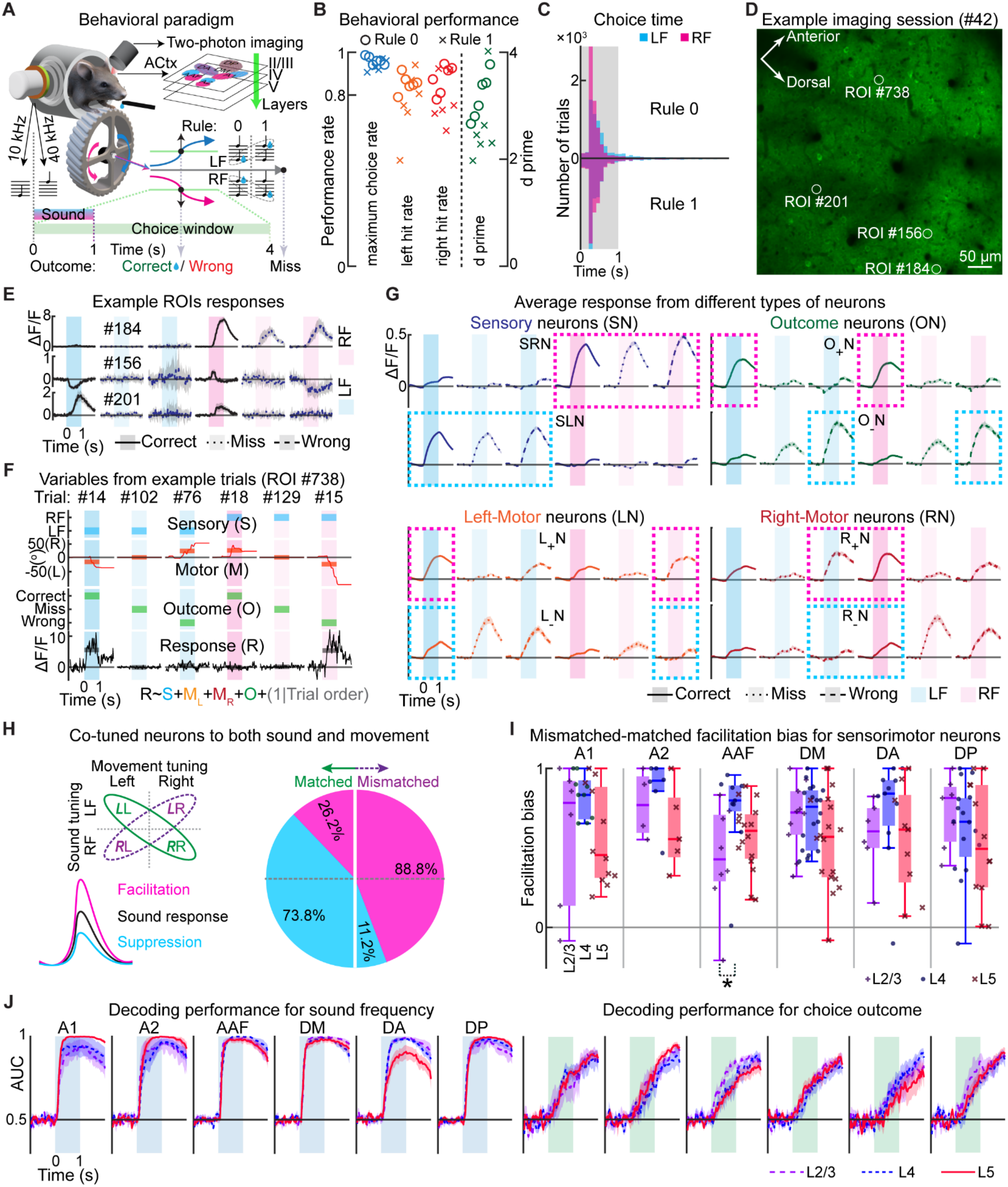
Experiment paradigm and characterization of neuronal responses. (**A**) Paradigm showing two-photon imaging of animals performing a two-alternative forced-choice (2AFC) task. The animals were trained to discriminate between low-frequency (10 kHz) and high-frequency (40 kHz) tones and report their choices by turning the wheel to different directions (left vs. right), and rewards were given right after correct choices. Two separate groups of animals were trained on opposite sound-movement contingencies (0 or 1) to be rewarded. Two-photon imaging was performed to record activities from different subregions in the auditory cortex (ACtx) and various cortical depths while the animal was performing the task. (**B**) Average behavioral performance for each animal across all the recruited experiment sessions. From left to right, results show the maximum choice rate over 100 trials, the conditional hit rate for left trials (excluding miss trials), the conditional hit rate for right trials (excluding miss trials), and the sensitivity index (d’). (**C**) Histogram of the choice time for all the non-miss trials. (**D**) Example field of view (FOV) in a two-photon imaging session. The image was obtained by averaging the whole registered imaging data. Four example regions of interest (ROIs) are circled. (**E**) Average neuronal responses in different trial types of the selected ROIs shown in (D). This example session comes from an animal trained on task contingency 0, where the associated sound frequency of correct choice for the left turning of the wheel (left frequency, LF) is low frequency, and the associated sound frequency of correct choice for the right turning of the wheel (right frequency, RF) is high frequency. Responses of each ROI were averaged across all correct, miss, and wrong trials of each sound frequency, as shown in solid lines. The grey bars indicate the period with sound presentation, and the shaded areas represent 95% confidence intervals. (**F**) Construction of linear regression model for classifying neuron types. Data from 6 selected trials of an example ROI in (D) were shown for illustration. The grey bars indicate the period with sound presentation. In the regression model for each neuron with the average neuronal response during the sound presentation being the response variable (R), sound (S), average left (M_L_) and right (M_R_) rotary degrees during the sound presentation, and choice outcome (O) were fixed effects, and the trial order was considered a random effect. (**G**) Average responses of different types of neurons. Sound responsive neurons (SN) include right frequency responsive neurons, SRN, or left frequency responsive neurons, SLN. Left-movement responsive neurons (LN) include neurons facilitated by left movement, L_+_N, or suppressed by left movement, L_-_N. Right-movement responsive neurons (RN) include neurons facilitated by right movement, R_+_N, or suppressed by right movement, R_-_N. Choice-outcome responsive neurons (ON) include correct outcome responsive neurons, O_+_N, or wrong outcome responsive neurons, O_-_N. Traces were calculated from the average responses of each individual neuron across different trial types, and then averaged across neurons. The shaded areas represent 95% confidence intervals. (**H**) Summary of the number of co-tuned associative neurons to both sound frequency and movement. Matched tuning is the frequency and movement direction pair that corresponds to the rewarded outcome, and mismatched tuning is the pair that corresponds to the wrong outcome. Neuron counts for matched or mismatched tuning pairs that showed facilitatory or suppressive responses are shown. (**I**) The mismatched-matched sensorimotor facilitation bias in different ACtx subregions and layers. The bias is the difference between the facilitation bias in mismatched sensorimotor neurons ((LR_+_ + RL_+_)/(LR_+_ + RL_+_ + LR_-_ + RL_-_)) and in matched sensorimotor neurons ((LL_+_ + RR_+_)/ (LL_+_ + RR_+_ + LL_-_ + RR_-_)). Each point corresponds to the result of an imaging session. We ran the Kruskal–Wallis test separately on the data either in each subregion (significance shown at the bottom) for laminar comparison, or in each layer (significance shown at the top) for comparison across subregions, and post-hoc multiple comparison results are shown, with ∗p < 0.05. (**J**) The decoding performance of sound frequency or choice outcome at different trial timepoints in different ACtx subregions and layers. The area under the receiver operating curve (AUC) is used to evaluate model performance. The solid lines show the average AUC at each time point across sessions in specific ACtx subregions and layers. The shaded areas represent the standard error of the mean (SEM).

We first trained Thy1-GCaMP6s(*52*); Cdh23^Ahl+^ mice, in which early-onset hearing loss common in the C57BL/6 strain has been corrected(*53*), and recorded neural activity across different subregions and layers in the left ACtx during task performance using a two-photon microscope. We identified ACtx subregions, including A1, A2, AAF, DM, DA, and DP, based on widefield imaging and anatomical positions (Fig. S1A; Methods). We chose transgenic lines with even expression of GCaMP6 in Thy1+ or Cux2+ neurons across layers and subregions in ACtx(*20*), which is not achievable by virus injection or commercially available transgenic mouse lines using other GCaMPs. The mouse line we used shows dense GCaMP6s expression throughout the superficial L2/3 to L5(*20*), and we imaged up to 600 μm from the brain surface (Fig. S1B), spanning L2/3 to L5. Based on the imaging depth, median soma size of each session, and ground truth layer labels from a dataset that labeled L2/3 and L5 corticostriatal neurons (Fig. S1C-D, Methods), we assigned our recordings to layers using a Gaussian process regression model (97.04% ± 0.98% accuracy on 5-fold cross-validation for 10,000 repeats; Fig. S1D, Methods).

We first analyzed a total of 182 sessions from 12 animals (N = 6 in each contingency group), with each session containing 156 ± 16 (mean ± standard deviation) trials. All mice showed high behavioral performance (Fig. 1B), with a sensitivity index of 2.89 ± 0.64 (mean ± standard deviation). In addition, mice were highly engaged in the task, and on average achieved a maximum choice rate of 94.99% ± 2.40% (mean ± standard deviation) over 100 consecutive trials, with 92.31% of choices made within 1 second after trial onset (Fig. 1C). Mice also did not exhibit directional preference over wheel turning as indicated by the hit rate conditioned on left or right trial types (p = 0.5186, N = 12, Wilcoxon signed rank test), and such hit rate differences did not differ between the two task contingencies (p = 0.9437, N1 = 6, N2 = 6, Student’s t-test). Thus, mice were reliably performing a 2AFC discrimination task under the two-photon microscope without directional bias.

### Neurons encoding stimulus, movement, or outcome are present in all subregions and layers of ACtx

We imaged 108,547 Thy1+ neurons from various subregions in the left ACtx (see Methods) and identified how various types of behavioral variables, such as the sound stimulus, movement direction, or choice outcome, are represented. We first examined neuronal responses from an example session (Fig. 1D). We averaged the responses (ΔF/F) of each neuron across trial types, including correct, miss, and wrong trials of either left-frequency (LF) or right-frequency (RF) trials (Fig. 1E). The traces show the characteristic responses of 3 example neurons that were bidirectionally tuned to left and right wheel-turning movement, tuned to RF, tuned to correct choice, and selectively tuned to correct choice conditioned on LF, respectively.

To statistically verify whether a neuron was responsive to any features, we characterized neuronal responses using a generalized mixed-effects model (see Methods) with a set of behavioral variables including sound stimulus identity, average wheel turning degree separated for each direction, choice outcome, and the trial order as a random effect to account for systematic response fluctuation or drift during the recording (Fig. 1F). Variables that showed significant effects indicated neuronal responsiveness to those features for each neuron.

By using the above approach, we identified a sensory-encoding ensemble that includes RF- (SRN) and LF-tuned neurons (SLN), a motor-encoding ensemble that includes neurons showing facilitatory (L_+_N) or suppressive (L_-_N) responses to left movement, and facilitatory (R_+_N) or suppressive (R_-_N) responses to right movement, and an outcome-encoding ensemble that includes correct (O_+_N) and wrong (O_-_N) choice outcome responsive neurons.

To examine the classification results, we then plotted the average responses (ΔF/F) of each neuron ensemble across different trial types, including the correct, miss, and wrong trials of either LF or RF trials. SRN showed higher response amplitudes for all RF trials than LF trials, regardless of the behavioral outcomes (Fig. 1G, the top row of SN), and vice versa (Fig. 1G, the bottom row of SN). L_+_N showed higher response amplitudes for trials in which the animals turned the wheel to the left, i.e., correct trials of LF trials and wrong trials of RF trials, than the right, i.e., wrong trials of LF trials and correct trials of RF trials, or no wheel turning movement, i.e., all miss trials, regardless of the sound frequency of the trials (Fig. 1G, the top row of LN), while L_-_N showed lower response amplitudes for trials in which the animals turned the wheel to the left than right or no wheel turning movement, also regardless of the sound frequency of the trials (Fig. 1G, the bottom row of LN). Similarly, R_+_N showed higher response amplitudes for trials in which the animals turned the wheel to the right than left or no wheel turning movement (Fig. 1G, the top row of RN), and vice versa (Fig. 1G, the bottom row of RN). O_+_N showed higher response amplitudes for all correct trials than for wrong or miss trials, regardless of the sound frequency of the trials (Fig. 1G, the top row of ON), while O_-_N showed lower response amplitudes for all correct trials than for wrong or miss trials, also regardless of the sound frequency of the trials (Fig. 1G, the bottom row of ON). These results show that our classification can distinguish neurons encoding different features.

We then asked whether the population composition of these different neuron types differed across subregions and layers. We found that of the Thy1+ neuron population, the distribution of sensory-encoding neurons did not differ across subregions, and only in DM it showed a higher prevalence in L5 than L4 (Fig. S2A, Table S1A). Similarly, the percentage of motor-encoding neurons for the left direction did not show subregional differences, and only a slight laminar difference in DM (Fig. S2A, Table S1B). The right motor-encoding neurons in L5 were more prevalent in DM than in AAF and DP, which also showed a higher percentage in A1 and DM L5 than in their corresponding L4 (Fig. S2A, Table S1C). In contrast, choice-encoding neurons were found with similar prevalence across both subregions and layers (Fig. S2A, Table S1D). Thus, choice encoding seems not to hierarchically emerge across subregions or layers.

Given that we observed more subregional and laminar differences only in the distribution of right, but not left, motor-encoding neurons, we next examined whether this asymmetry reflects a hemispheric bias by performing imaging experiments in the right ACtx (N=4 animals, 34,052 cells). In the right ACtx we did not find any subregional and laminar differences in the distribution of sensory-, right motor-, and outcome-encoding neurons, but the percentage of left motor-encoding neurons in L2/3 was higher in the right AAF than in right A1, and such neurons in right A1 were more prevalent in L5 than in L2/3 (Fig. S3A, Table S2A-D). To further characterize those motor-encoding neurons, we examined the proportion of facilitated vs. suppressed responses to left vs. right movement. For each movement direction, we computed the facilitation-suppression index by dividing the number of facilitated motor-encoding neurons, e.g., L_+_N, by the total number of motor-encoding neurons in that direction, i.e., L_+_N + L_-_N. An index higher than 0.5 indicates a dominance of facilitatory response by the movement. In the left hemisphere, the left motor-encoding ensemble was biased toward facilitation, while the right motor-encoding ensemble showed balanced modulation between facilitation and suppression. However, bias was absent in the right hemisphere (Fig. S3B, Table S2E). To exclude the possibility that such bias was related to behavior, we performed correlation analyses and found no relationship with behavioral performance or choice bias, except for a marginal correlation with absolute choice bias, but for the right motor-encoding ensemble (Fig. S4A). These results suggest a lateralized distribution of motor neurons in the ACtx.

Altogether, our results suggest the existence of neurons that respond to different behavioral variables, including sensory stimuli, movements, and choice outcomes, across all ACtx subregions and layers we recorded, with their laminar and subregional abundances differing slightly. We also uncovered a hemispheric asymmetry, with a bias towards more facilitatory responses in left motor-encoding neurons.

### ACtx contains associative neurons which are shaped by task rules and reflect task proficiency

In addition to single-feature encoding neurons, we found neurons that were responsive to multiple features. For example, of 20,019 motor-encoding neurons, 34.1% (6,836) were also sound-responsive. Neurons that encode and associate both sound and movement might play a direct role in sensorimotor integration by connecting inputs to outputs. Thus, we next aimed to investigate interactions between their responses to different behavioral features.

In associative neurons, different combinations of sound (*L*F or *R*F) and movement (L or R) tunings could be either matched (*L*L and *R*R) or mismatched (*L*R and *R*L) with the rewarded task contingency (Fig. 1H, left). For animals that learned the task, matched tunings could reflect expectations, while mismatched tunings could represent prediction errors. Given that the movement could be either facilitatory (L_+_ and R_+_) or suppressive (L_-_ and R_-_) to the sound responses (Fig. 1H, left), we further characterized the response profiles of those sensorimotor neurons by comparing the proportion of facilitatory vs. suppressive movement responses from matched or mismatched population. An unbiased system, where the tuning properties of each component in the associative ensemble are randomly paired, should contain a similar proportion of facilitation or suppression in both matched and mismatched populations (Fig. 1H, right, bounded by dashed lines). However, suppressive sensorimotor neurons were more prevalent in the matched tuning population, whereas facilitative neurons were more prevalent in the mismatched population (Fig. 1H, right, bounded between two colors).

To quantify this mismatched-matched facilitation bias and investigate if this bias was specific to any subregion or layer, for each session, we first calculated the proportion of facilitatory neurons in both mismatched (F_mismatched_ = (*L*R_+_ + *R*L_+_)/(*L*R_+_ + *R*L_+_ + *L*R_-_ + *R*L_-_)) and matched (F_matched_ = (*L*L_+_ + *R*R_+_)/(*L*L_+_ + *R*R_+_ + *L*L_-_ + *R*R_-_)) populations, and then computed the difference between them as the bias (F_mismatched_ - F_matched_) for that session. A bias value close to 1 indicates dominance of facilitation in the mismatched population and suppression in the matched population; a value close to -1 indicates the opposite bias, and 0 indicates no bias. We found that the same bias existed in almost all sessions, and only in AAF did the degree of bias differ between layers, with L2/3 lower than L4 (Fig. 1I, Table S1E). We observed similar results in the right hemisphere, with minimal subregional and laminar differences, which were evident only in DP, where L5 showed a lower bias than L4 (Fig. S3C, Table S2F). Given that the bias seems to be structured by the learned task rules, we next set out to test whether the degree of bias could reflect behavioral performance. Indeed, we found a strong positive correlation between this sensorimotor bias and the behavioral discriminability, d’, but not with behavioral bias (Fig. S4B).

Altogether, these results suggest that these sensorimotor ensembles are not merely random combinations of different sensory and motor tunings; rather, their composition is widely biased by the contingency of the task the animal learned, and the degree of bias reflects task proficiency. Thus, ACtx is shaped by the learned task.

### The fidelity of sensory or outcome encoding is consistent across most subregions and layers in ACtx

We found a widespread distribution of neurons encoding sensory, motor, outcome, or associating these features. Next, we investigated whether the fidelity of encoding of these behavioral variables was similar across regions, which reflects how ACtx develops robust representations(*54–56*).

We used a linear classifier to decode either different sound frequencies or behavioral outcomes from the population-level neuronal responses in each session (see Methods). We trained the decoder using data from each time point, spanning from 1 second before to 2 seconds after trial onset, and evaluated performance using the area under the receiver operating curve (AUC). Sensory information was reliably represented across subregions and layers and exhibited a fast onset (Fig. 1J, left). On the other hand, the reliability of outcome information consistently increased throughout the trial (Fig. 1J, right).

To compare the encoding of sensory features during sound presentation, we further averaged the AUCs across two different time windows, from 0 to 1 (during the sound), or from 1 to 2 seconds (after the sound) relative to the trial onset. We found that during and after the sound presentation, decoding fidelity was generally high (Fig. S2B). While encoding fidelity was similar across L2/3 and L4, encoding fidelity in L5 varied between areas. During sound presentation, DA L5 encoded sensory features less faithfully than AAF L5. After sound presentation, DA L5 showed less sensory encoding accuracy than A1, DM, and DP L5. Moreover, in A1, we found that L5 encoded sensory features with higher fidelity than L2/3 (Fig. S2B, left, Table S3A-B). Similarly, in the right hemisphere, DA showed less sensory encoding accuracy than A1, DM, and DP in both time windows (Fig. S3D, Table S2G-H), except that such differences existed in L4 instead of L5 as in the left hemisphere. Furthermore, L5 exhibited higher sensory encoding accuracy than L4 in AAF and DA during the sound window, and in DA during the later window (Fig. S3D, Table S2G-H). Surprisingly, behavioral performance seemed to negatively impact the decoder performance on sensory information during the sound presentation window (Fig. S5). This result may reflect our earlier observation that matched tunings are associated with more suppressive responses, suggesting that as the system becomes more proficient, population activity is globally suppressed, thereby reducing the salience of sensory features in the neuronal responses.

The outcome information, on the other hand, was equally reliably represented in all ACtx subregions and layers, except for having a lower accuracy in AAF L5 than L2/3 during the sound presentation window (Fig. S2B, right, Table S3C-D). The fidelity of outcome encoding in the right hemisphere was similar across subregions and layers (Fig. S3D, Table S2I-J), and decoding accuracy was negatively correlated with behavioral performance and positively correlated with behavioral bias (Fig. S5).

These results indicate that sensory encoding exhibits a fast onset, whereas outcome encoding gradually accumulates even after sound offset. Both encodings are largely uniform across most subregions and layers in ACtx.

### Sequential arrival of sensory, motor, and outcome information differs between subregions and layers

So far, we have identified neurons that encode different behavioral features and a distributed representation of sensory and outcome information, with distinct temporal dynamics. During the behavior, the timing of each encoded variable differs: for example, sounds are present before motor actions. Thus, to identify in detail how and when neurons encode different information components and to infer the processing hierarchy, we next investigated the temporal dynamics of behaviorally relevant information across subregions and layers in ACtx.

Here, we interpret information, e.g., sensory information, as the difference in response to two features, i.e., low- and high-frequency tones, that yields discernible activity profiles between them. We quantified sensory, motor, and outcome information by first computing the average response differences for each neuron across trial types and then normalizing by the average response confidence interval across trial types (see Methods). The time point at which the absolute response differences exceeded 3 standard deviations from baseline was considered the responsive phase for each neuron. We then counted the number of neurons that entered the responsive phase at each time point and normalized it to the maximum number of responsive neurons for each information type in the session, yielding the information index. We included only sessions acquired at a 30 Hz sampling rate and with at least 2 incorrect trials in each frequency condition to better capture temporal dynamics and ensure reliable estimation of information (91 sessions). To visualize the spread of information, we plotted heatmaps showing the temporal dynamics of different types of information across subregions and across varying depths (Fig. 2A). We observed a sequential arrival of sensory, motor, and outcome information in most subregions and layers.

**Fig. 2.**
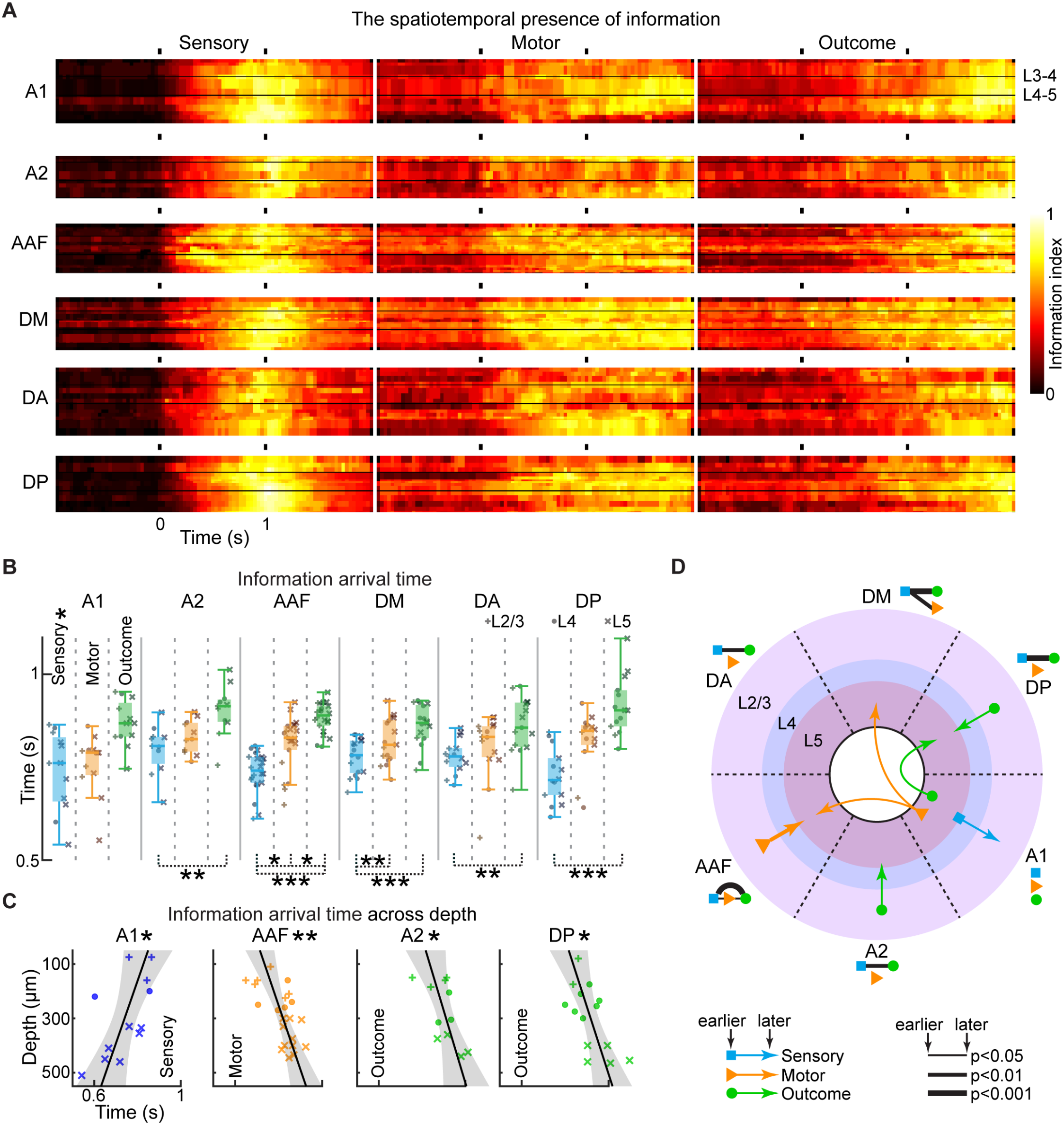
Dynamics of sensory, motor, and outcome information. (**A**) The spatiotemporal presence of different types of information. The information index was computed from the average absolute differences between the response traces (-1 to 2 seconds w.r.t the trial onset) across different corresponding types of trials for each neuron, and binarized with a threshold of three times the baseline (-1 to 0 seconds w.r.t the trial onset) standard deviation into non-responsive and responsive phases, then averaged and normalized for neurons within each session, as shown in each line in a heatmap, ordered by the imaging depth of the session. We applied a 3 × 3 median filter to each heatmap for better visualization purposes. Two black lines are shown at the middle depth between the upper boundary for L4 and the deeper boundary for L2/3 (as L3-4), as well as the upper boundary for L5 and the deeper boundary for L4 (as L4-5). (**B**) Comparison of the arrival time of different types of information across different ACtx subregions. For each type of information, the timepoint at which each neuron first enters the responsive phase during the 0 to 2 seconds window relative to trial onset was considered the arrival time for that information, similar to the time point with the peak positive derivative for each line in (A). Each point corresponds to the average result from an imaging session. In each subplot, we ran the Friedman test on the data in each subregion (significance shown at the bottom) for comparison across different information types, or the Kruskal–Wallis test for each type of information (significance shown at the type labels) for comparison across subregions, and post-hoc multiple comparison results are shown, with ∗p < 0.05, ∗∗p < 0.01, ∗∗∗p < 0.001. If the Kruskal–Wallis test detected significance but not the post-hoc test, we would show the significance as isolated asterisks in the subplot without specifying exact groups (as for the arrival time of sensory information, when compared across different subregions). (**C**) The arrival time of different types of information across depth in selected ACtx subregions. Each point corresponds to the result of an imaging session. The regression line of all the points in each subplot is plotted as a solid line, with the shaded areas representing 95% confidence intervals, and ∗p < 0.05, ∗∗p < 0.01. (**D**) Summary of the information arrival time across layers and subregions.

To quantify these differences, we computed the average information arrival time across neurons within each session, as the time point at which each neuron first enters the responsive phase during the 0-2 second window relative to trial onset, similar to the time point with the peak positive derivative for each line in the above heatmaps. We observed an overall sequential arrival of sensory, motor, and outcome information. Next, we compared arrival times across subregions and found that outcome information arrived later than sensory information in most subregions, except in A1 (Fig. 2B, Table S4A). Moreover, in AAF and DM, motor information arrived later than sensory information, and in AAF, outcome information also arrived later than sensory information (Fig. 2B, Table S4A). When compared across subregions, only sensory information showed slight subregional differences (Fig. 2B). Similarly, in the right hemisphere, outcome signals arrived later than sensory information in most subregions except DM, and motor signals arrived later than sensory information in DM and DA (Fig. S3E, Table S2K). No subregional difference was observed for each type of information (Table S2L). These results suggest that the encoding of behavioral variables in ACtx generally follows sensory to motor, then to outcome direction, which varies modestly across subregions.

To identify lateralized differences between left and right motor signals in the two hemispheres, we compared the information arrival time separately for left or right motor information in each hemisphere and found no differences (Fig. S3F, Table S2M-N). These results suggest that the encoding timing of motor signals in ACtx is not lateralized across hemispheres.

We then examined the information arrival time across depth, and found that in A1, sensory information tended to emerge earlier in deeper layers and later in superficial layers (Fig. 2C, Table S4B). In contrast, in AAF or A2 and DP, motor or outcome information arrived earlier in superficial layers but later in deeper layers, respectively (Fig. 2C, Table S4B). Additionally, when comparing across layers and information types, we found that in L5, motor information in A1 appeared earlier than in AAF and DM, and outcome information also had an earlier onset in A1 L5 than in DP L5 (Fig. 2D, Table S4C-E). These results suggest a possible processing hierarchy among ACtx in which sensory information flows from deeper to superficial layers in A1, but a reversed flow direction for motor or outcome information in AAF or A2 and DP, respectively, that lastly arrives in deeper layers and is preceded by such information from intralaminar A1.

Given that task proficiency could affect differences in the onset of encoded behavioral variables, we also examined whether the arrival times correlated with behavioral performance. Later appearance of sensory and motor information was slightly associated with better performance (Fig. S6). This result, similar to the negative correlation between sensory encoding fidelity during the sound presentation window and task proficiency, might be attributed to the prevalence of suppressive matched-tuning neurons, which likely reduced response saliency. Moreover, task proficiency was strongly related to a faster onset of outcome information (Fig. S6).

Together, these results reveal that rather than following a uniform cortical hierarchy, behavioral encoding in ACtx shows distinct temporal organization across layers and subregions, which is also associated with task proficiency.

### Coupled ensembles in L5 are more spatially distributed than ensembles in superficial layers

So far, our findings suggest both widespread similarities and potential subregional and laminar hierarchies in information processing. Neurons often exhibit correlated trial-to-trial variabilities that are independent of the actual signals they convey, i.e., stronger “noise” correlations(*55, 57, 58*). These correlations reflect functional connections and thus indicate the existence of ensembles. To identify ensembles across subregions and layers, we next computed the noise correlations between neuronal pairs. Averaged across all the neuron pairs, we did not find any subregional differences in any layer, or any laminar differences in any subregion (Fig. 3A, Table S5A). This global noise correlation also did not correlate with behavioral performance or bias (Fig. S7A). To assess whether spatially clustered neurons are more connected, we then calculated the laminar deviation of noise correlation to quantify how noise correlation varied with pairwise distance and across layers (see Methods). A declining laminar deviation over pairwise distance indicates more spatially compact noise-correlated pairs, and an increased deviation corresponds to correlated pairs being more spatially distributed. Plots for L2/3 or L4 mostly showed a flat or declining trend with distance, especially in subregions such as A2, AAF, DM, and DP (Fig. 3B). In contrast, L5 showed the opposite trend. This result is consistent with a more spatially organized input structure in the thalamocortical and superficial layers, preserving tonotopy across a column (*59, 60*). In contrast, L5 neurons are more functionally connected in a less distance-dependent manner, suggesting their potential role in integrating distributed, convergent input.

**Fig. 3.**
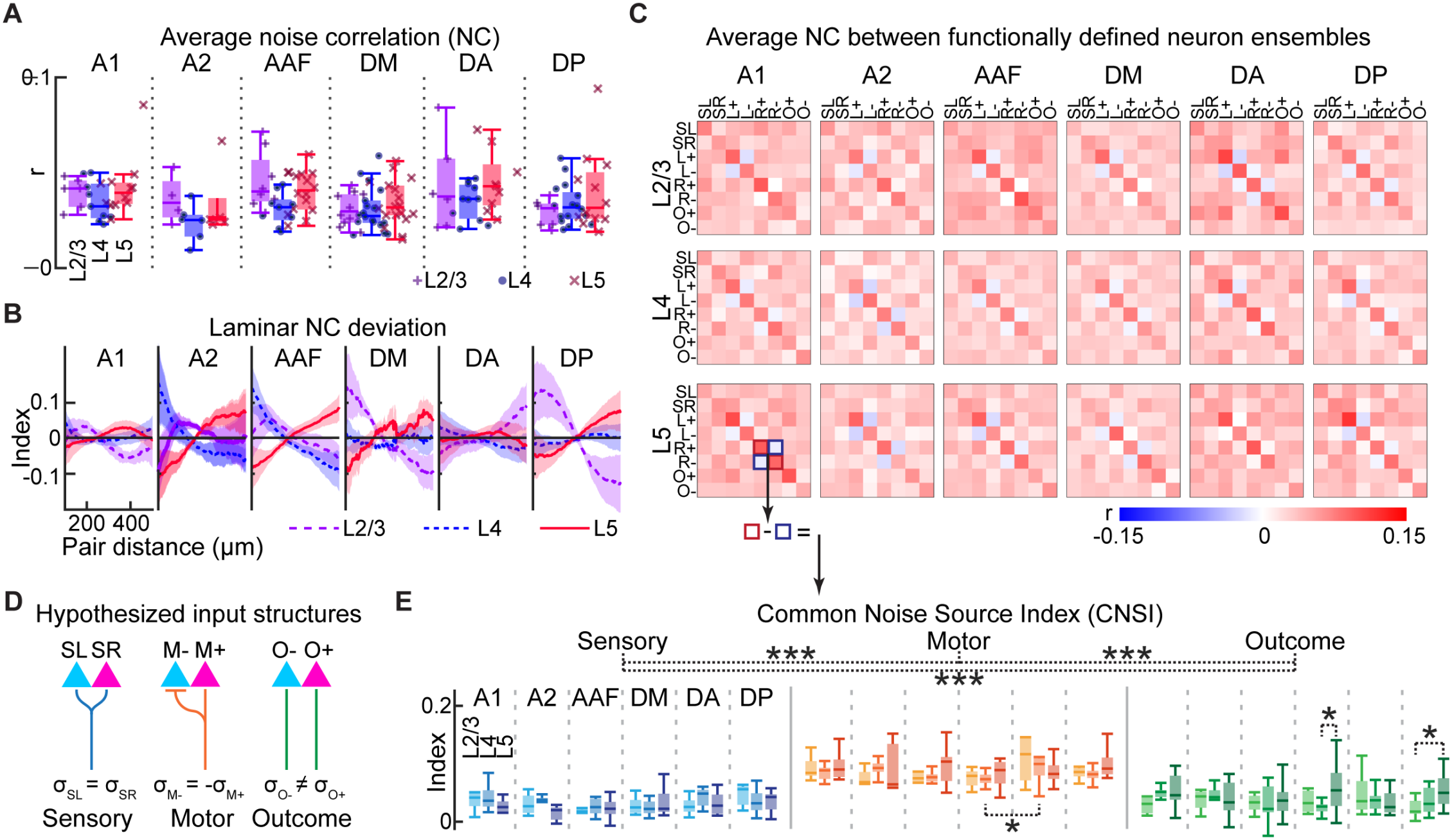
Noise correlation between different neuron populations. (**A**) The average noise correlation of all the neuron pairs in different ACtx subregions and layers. Each point corresponds to the result of an imaging session. In each subplot, we ran the Kruskal–Wallis test separately on the data either in each subregion for laminar comparison, or in each layer for comparison across subregions. (**B**) Deviation of the average noise correlation trace of neuron pairs with various pairwise distances from the mean trace across layers. A 100-μm moving window was first used to compute the average noise correlation of neuron pairs within that distance range, sliding from 1-100 (μm) to 400-500 (μm). Each trace was then subtracted from the mean trace across layers for each subregion as the laminar noise correlation deviation trace. The shaded areas represent the standard error of the mean (SEM). (**C**) The average noise correlation between functionally defined neuron ensembles in different ACtx subregions and layers. SLN, SRN, L_+_N, L_-_N, R_+_N, R_-_N, O_+_N, and O_-_N were treated as different neuron clusters, and the average noise correlation among these ensembles was computed across sessions. (**D**) Diagrams showing the possible input structure to different types of ensembles. (**E**) Comparison of the common noise source index for different functionally defined neuron ensembles across different subregions and layers. For each neuron type, e.g., sensory neurons (SLN and SRN), the common noise source index is the difference between the average within-cluster noise correlation, i.e., (SLN to SLN and SRN to SRN), and the between-cluster noise correlation, i.e., (SLN to SRN). Each point corresponds to the result of an imaging session. We first modeled different ensemble types, subregions, and layers using 3-way ANOVA, and showed post-hoc multiple comparison results across different ensemble types. In each subplot for a different ensemble type, we then ran the Kruskal–Wallis test separately on the data either in each subregion (significance shown at the bottom) for laminar comparison, or in each layer (significance shown at the top) for comparison across subregions, and post-hoc multiple comparison results are shown, with ∗p < 0.05, ∗∗p < 0.01, ∗∗∗p < 0.001.

### Sensory, motor, and outcome ensembles received inputs from more homogeneous, antagonistic, and parallel sources, respectively

We next examined if functionally defined neurons also formed functionally connected clusters. We averaged the noise correlations among pairs that belong to each combination of two same or different functionally defined groups, e.g., within SLN or between SLN and SRN, and grouped the results across different subregions and layers (Fig. 3C). Noise correlations measure how responses of a pair of neurons covary trial by trial, and as such reflect the degree to which inputs to these neurons originate from common or correlated sources. For example, if inputs to two neurons are from two parallel pathways, their response fluctuations would show weaker noise correlations as they arise from independent noise sources (Fig. 3D, right), while if such fluctuations strongly covary, it would suggest that they are likely driven by a similar noise source, i.e., a more homogeneous input (Fig. 3D, left), and conversely, if such noises are negatively correlated, it would mean that they likely come from two noise sources with opposite effects in their reaction to a common input (Fig. 3D, middle), therefore pointing to a more antagonistic input structure(*61*).

We noticed that ensembles of the same type but opposite tunings, e.g., SLN and SRN, often showed a higher average noise correlation within clusters (SLN to SLN and SRN to SRN) than between clusters (SLN to SRN). These differences were even more prominent for the motor ensembles, such that the average noise correlation between clusters with opposite modulatory effects, e.g., L_+_N to L_-_N, was even negative, with the average noise correlation within clusters, i.e., L_+_N to L_+_N and L_-_N to L_-_N, showing high positive values. To quantify how much more shared variability exists within functionally defined ensembles of different tunings, we calculated the common noise source index (CNSI) as the within-cluster and between-cluster difference (*CNSI* = *r*_w*it*ℎ*in*_ − *r_bet_*_w*een*_). For motor encoding neurons, we further averaged between left and right motor encoding directions given their similarities. Given that neurons often show higher noise correlation between those that belong to the same cluster (i.e., *r*_w*it*ℎ*in*_ → 1), a higher CNSI indicates stronger tuning-specific input heterogeneity (*σ_cluster_* _1_ = −*σ_cluster_* _2_, hence *r_bet_*_w*een*_ → −1): neuron pairs with the same tuning tend to covary more than pairs with different tunings, whereas a lower CNSI indicates a more homogeneous input structure (*σ_cluster_* _1_ = *σ_cluster_* _2_, hence *r_bet_*_w*een*_ → 1), and an intermediate value suggests a more parallel structure (*σ_cluster_* _1_ ≠ *σ_cluster_* _2_, hence *r_bet_*_w*een*_ → 0). Motor ensembles showed higher CNSIs than sensory and outcome ensembles (Fig. 3E, Table S5B), while outcome ensembles had higher CNSIs than sensory ensembles (Fig. 3E, Table S5B). Compared across subregions and layers, CNSI values did not vary much, with only CNSIs for L4 motor ensembles in DM lower than those in DA, and those for outcome ensembles in DM L4 lower than those in L5, and in DP L2/3 lower than those in L5 (Fig. 3E, Table S5C-D). These results indicate that the organizational patterns for different functionally defined neuron ensembles were largely preserved across ACtx subregions and layers.

The CNSIs for each motor direction across subregions and layers were largely similar across hemispheres with slight laminar differences (Fig. S3G, Table S2O). These results indicate that ensemble structures are similar across hemispheres. In addition, behavioral performance was positively correlated with CNSI for sensory ensembles (Fig. S7B), indicating that ensemble structure reflects task proficiency.

Altogether, our findings suggest that in contrast to sensory-encoding ensembles with different tuning preferences, facilitatory and suppressive motor-encoding ensembles receive input from sources with higher tuning-specific heterogeneity, which are often antagonistic. In addition, input to outcome-encoding ensembles is more parallel between those that are more responsive to correct and wrong outcomes. Thus, sensory encoding of different features appears to originate from a shared source, e.g., auditory thalamus, whereas motor encoding contains antagonistic circuitry in which input streams for opposing features suppress one another, and lastly, outcome encoding seems to mostly involve parallel input pathways (Fig. 3D).

### Cux2+ neurons shared similar response properties with Thy1+ neurons

So far, we have analyzed the responses of a general genetically defined Thy1+ population of excitatory neurons. However, excitatory neurons form different classes based on their molecular identity and projection patterns. To determine whether the response properties observed in Thy1+ neurons reflect a general cortical principle or are specific to cell types, we next examined Cux2+ neurons(*62*), a group of IT neurons that predominantly exist in the upper cortical layers and extensively form cortico-cortical and callosal projections. We imaged Ai162; Cux2-CreERT2; Cdh23^Ahl+^ mice (78 sessions, 8 mice, 50,935 Cux2+ neurons). We verified that the expression of GCaMP6s was mostly in L2/3 to L4 of the ACtx (Fig. 4A).

**Fig. 4.**
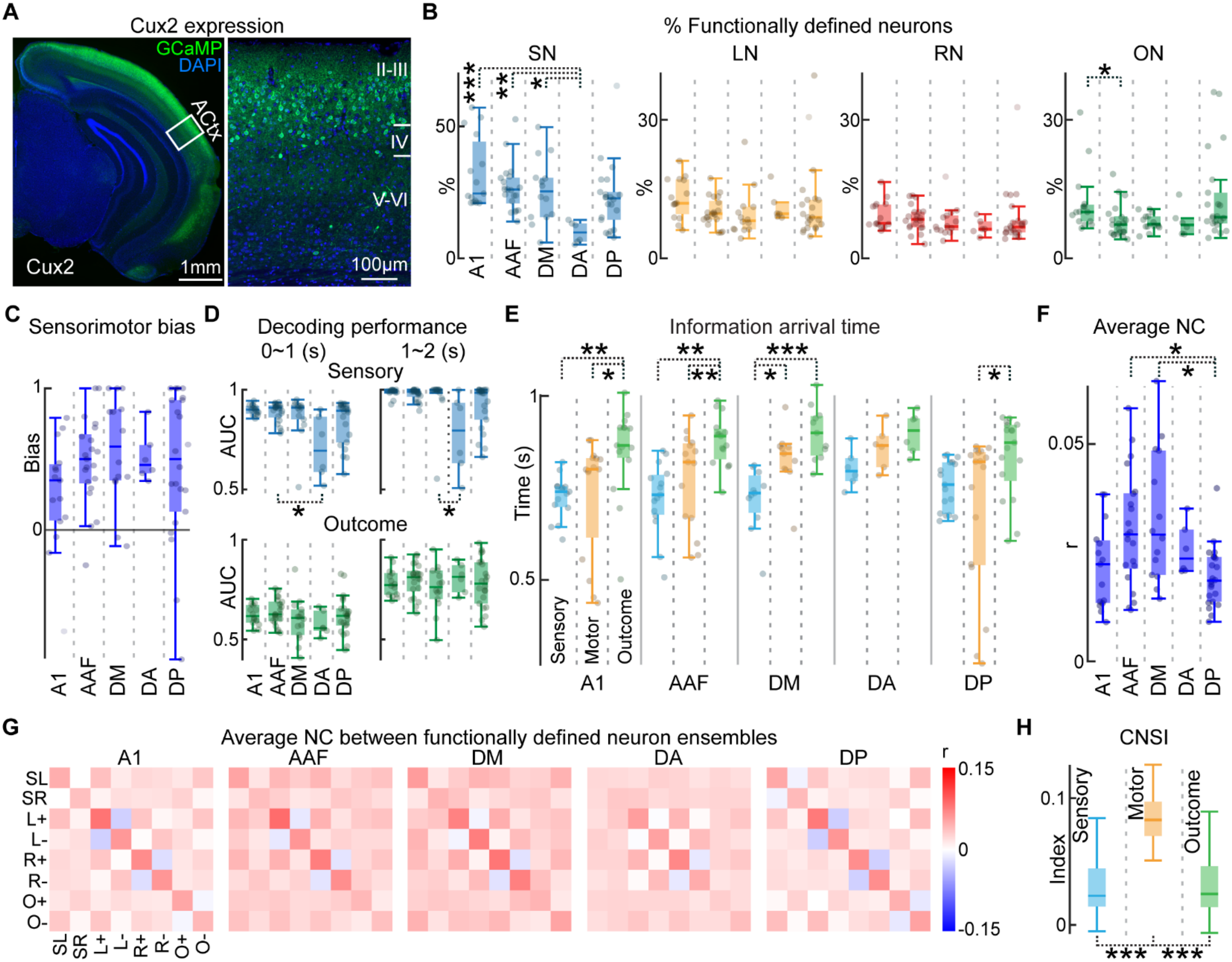
Response properties and correlation of Cux2+ neurons. (**A**) Immunostaining of a coronal slice of an experimental mouse. Green, immunofluorescent staining against GFP; blue, DAPI staining showing the cell nuclei. Right, magnified view of the boxed area (ACtx) on the left under confocal microscopy, showing Cux2+ cell bodies in the cortical column. (**B**) The fraction of different types of functionally defined Cux2+ neurons in different ACtx subregions. Each point corresponds to the result of an imaging session. In each subplot, we used the Kruskal–Wallis test for comparison across subregions, and post-hoc multiple comparison results are shown, with ∗p < 0.05, ∗∗p < 0.01, ∗∗∗p < 0.001. (**C**) The facilitation-suppression bias of movement tuning for Cux2+ sensorimotor neurons with mismatched vs. matched frequency tuning in different ACtx subregions. The mismatched-matched facilitation bias is the difference between the facilitation bias in mismatched sensorimotor neurons ((*L*R_+_ + *R*L_+_)/(*L*R_+_ + *R*L_+_ + *L*R_-_ + *R*L_-_)) and in matched sensorimotor neurons ((*L*L_+_ + *R*R_+_)/(*L*L_+_ + *R*R_+_ + *L*L_-_ + *R*R_-_)). Each point corresponds to the result of an imaging session. We used the Kruskal–Wallis test for comparison across subregions, and post-hoc multiple comparison results are shown if ∗p < 0.05. (**D**) Comparison of the decoding performance of sound frequency or behavioral outcome across different ACtx subregions in Cux2+ population. The average AUC results over the sound presentation window and the 1-second window afterwards were used in the comparison. Each point corresponds to the result of an imaging session. In each subplot, we used the Kruskal–Wallis test for comparison across subregions, and post-hoc multiple comparison results are shown, with ∗p < 0.05. (**E**) Comparison of the arrival time of different types of information across different ACtx subregions in Cux2+ population. Each point corresponds to the result of an imaging session. In each subplot, we ran the Friedman test on the data in each subregion (significance shown at the bottom) for comparison across different signal types, or the Kruskal–Wallis test for each type of information (significance shown at the type labels) for comparison across subregions, and post-hoc multiple comparison results are shown, with ∗p < 0.05, ∗∗p < 0.01, ∗∗∗p < 0.001. (**F**) The average noise correlation of all the neuron pairs in different ACtx subregions in Cux2+ population. Each point corresponds to the result of an imaging session. We used the Kruskal–Wallis test for comparison across subregions, and post-hoc multiple comparison results are shown, with ∗p < 0.05. (**G**) The average noise correlation between functionally defined Cux2+ neuron ensembles in different ACtx subregions. SLN, SRN, L_+_N, L_-_N, R_+_N, R_-_N, O_+_N, and O_-_N were treated as different neuron clusters, and the average noise correlation among these ensembles was computed across sessions. (**H**) Comparison of the common noise source index (CNSI) for different functionally defined Cux2+ neuron ensembles. For each neuron type, e.g., sensory neurons (SLN and SRN), the common noise source index is the difference between the average within-cluster noise correlation, i.e., (SLN to SLN and SRN to SRN), and the between-cluster noise correlation, i.e., (SLN to SRN). Each point corresponds to the result of an imaging session. We modeled different ensemble types and subregions using 2-way ANOVA, and showed post-hoc multiple comparison results across different ensemble types, with ∗p < 0.05, ∗∗p < 0.01, ∗∗∗p < 0.001.

We analyzed the data as for Thy1+ neurons, except without the layer factor as Cux2 is only expressed in the upper layers. DA had fewer sound-responsive Cux2+ neurons than A1, AAF, and DM, but motor- and outcome-encoding Cux2+ neurons were distributed similarly across ACtx subregions, except for AAF having a slightly lower fraction of outcome-encoding Cux2+ neurons than A1 (Fig. 4B, Table S6A). Like Thy1+ neurons, Cux2+ neurons also had the mismatched-matched facilitation bias for sensorimotor neurons, and such bias did not show subregional differences (Fig. 4C, Table S6B). Moreover, like Thy1+ population, DA had a lower fidelity of sensory encoding than AAF during the sound presentation window and DM during the period afterwards, but the fidelity of outcome encoding did not show subregional differences (Fig. 4D, Table S6C).

We next examined the temporal profiles of the encoding of different behavioral variables, and in general, only found that outcome signals appeared later than sensory and motor signals, but did not find sensory and motor encoding to be temporally different, as observed in the Thy1+ population. Given that Cux2+ cells comprise a larger fraction of L2/3 cells than Thy1+, these results suggested that a subgroup of Cux2+ neurons that were not present in Thy1+ population may have concurrent or quicker encoding of motor than sensory signals and thus comprise a functionally distinct population. Compared separately for each subregion, outcome information arrived later than sensory information in A1, AAF, and DM, and motor information was only found to arrive later than sensory information in DM, and earlier than outcome information in A1, AAF, and DP (Fig. 4E, Table S6D). Compared for each type of information, the arrival time showed no subregional differences (Table S6D).

On the population level, Cux2+ neurons in AAF and DM had a higher noise correlation than DP (Fig. 4F, Table S6E). Examined separately for different functionally defined neuron ensembles across ACtx subregions (Fig. 4G), we found similar results to the Thy1+ population, with motor ensembles showing higher CNSI than sensory and outcome ensembles, except that sensory and outcome ensembles had a similar CNSI (Fig. 4H, Table S6F).

Altogether, our results reveal that the response properties of sensorimotor encoding, including distributed representation, bias in associative encoding, temporal dynamics of the various signals, and ensemble-specific variability structure, are mostly conserved between Thy1+ and Cux2+ populations. However, we did uncover slight differences between the Thy1+ and Cux2+ populations in terms of more concurrent arrival of sensory and motor information in Cux2+ population in general, indicating a cell-type-specific difference in the temporal representation of motor signals that might play a potential specialized role in sensorimotor integration.

### Corticostriatal neurons preferentially exhibited associative behavior and rapid sensorimotor encoding

Neurons in ACtx project locally or to both cortical and subcortical targets and the encoding of sensory and behavioral variables might differ between these neuronal populations. The tail of the striatum (TS) receives dense innervation from the sensory cortices(*63*) and is thought to be a key hub in sensorimotor integration(*44, 64*), e.g., auditory-guided choice(*45, 46*). We thus speculated that corticostriatal neurons might form a group of ACtx neurons encoding specific task variables. We investigated this supposition by retrograde labeling of corticostriatal neurons via viral injection into TS (see Methods) in Thy1-GCaMP6s; Cdh23Ahl+ mice (Fig. 5A), which co-labeled a subset of neurons predominantly in L2/3 and L5 of the ipsilateral ACtx with both GCaMP6s and an anatomical marker tdTomato (tdT), indicating the presence of TS projecting neurons in these layers (Fig. 5B) allowing us to examine whether neurons projecting to TS differ from non-TS-projecting neurons in their encoding dynamics in different layers. We collected 60 sessions from 4 mice in the same way as previous datasets except that with two channels (green and red) and those experiments were performed on the right hemisphere as we also tried to address possible lateralized differences compared to datasets we collected earlier on the left side. In addition, we acquired 15 sessions from these animals using an electrically tunable lens (ETL) to simultaneously capture the dynamics of L2/3, L4, and L5 neurons, to explore the intralaminar interaction among them. For the analysis in this section, each ETL session was split into 3 sessions that corresponded to each layer (L2/3, L4, and L5). Together, we collected a total of 34,052 neurons, of which 7,612 were tdT+ (see Methods).

**Fig. 5.**
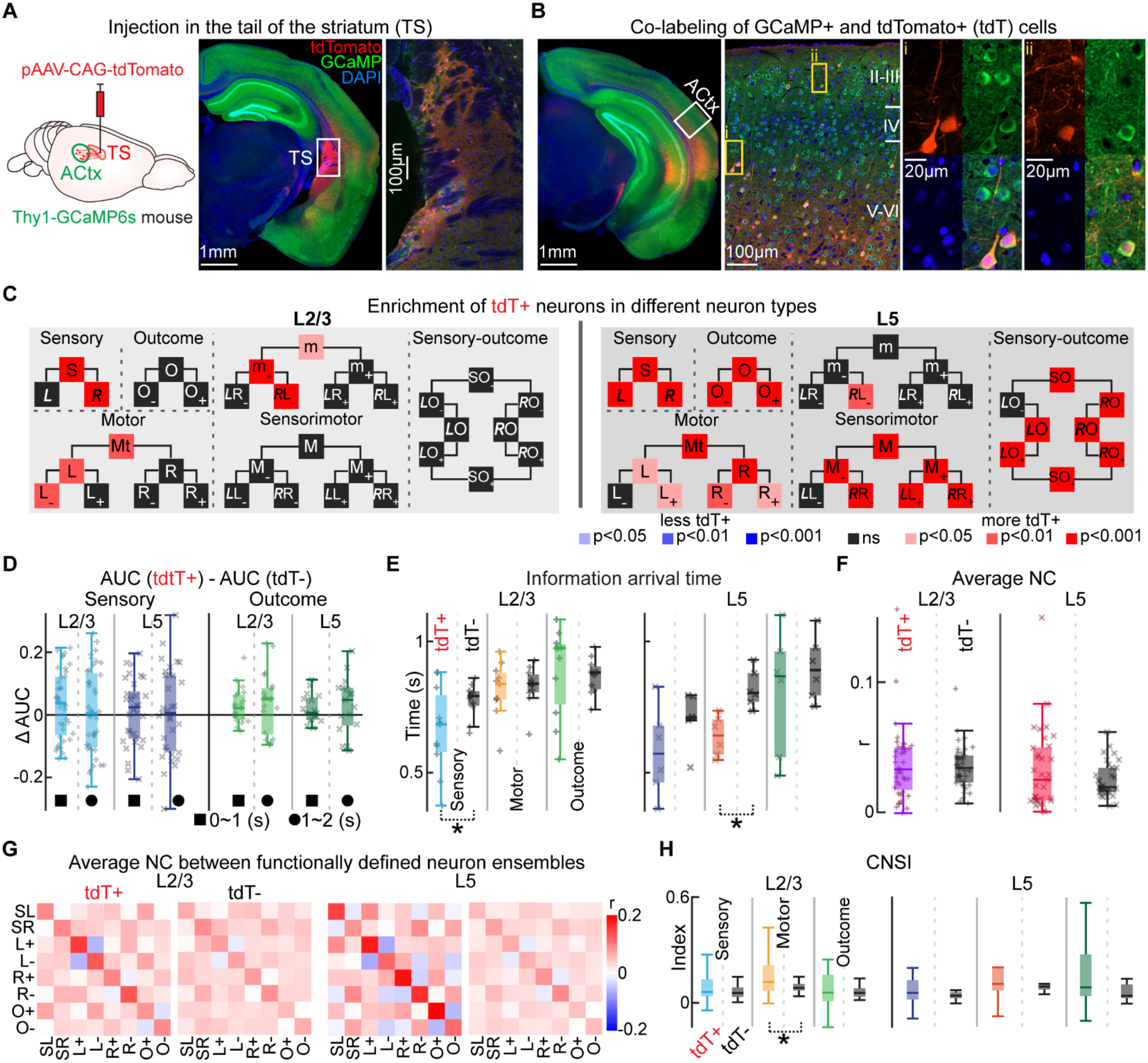
Response properties of corticostriatal neurons. (**A**) The injection and verification of retrograde virus in the tail of the striatum (TS). Left, diagram showing the injection site in the brain atlas. Middle, immunostaining of a coronal slice of an experimental mouse at the injection site. Red, intrinsic signal showing the expression of tdTomato (tdT) from retrograde tracing; green, immunofluorescent staining against GFP; blue, DAPI staining showing the cell nuclei. Right, magnified view of the boxed area (TS) in the middle under confocal microscopy. (**B**) Verification of the co-expression of GCaMP6s and tdT in ACtx L2/3 and L5 cells. Left, immunostaining of a coronal slice of an experimental mouse showing ACtx, with color labels the same as those in (A). Middle, magnified view of the boxed area (ACtx) in the left under confocal microscopy. Right, magnified views of the two boxed areas in the middle, showing the separated (red: upper left, green: upper right, blue: lower left) and merged (lower right) channels for the co-labeled cells. (**C**) Enrichment of tdT+ neurons in different functionally defined neuron types. We compared the proportions of neurons belonging vs not belonging to each functionally defined neuron type between tdT+ and tdT- populations using Fisher’s exact test. Results from L2/3 sessions are shown on the left and L5 sessions on the right. For results from each layer, the left column shows sensory-responsive (S) neurons that include left (*L*) and right (*R*) frequency responsive neurons, outcome-responsive (O) neurons that include correct (O_+_) and wrong (O_-_) outcome responsive neurons, and movement-responsive (Mt) neurons that include both left (L) and right (R) movement responsive neurons which are further divided into facilitatory (L_+_ and R_+_) and suppressive (L_-_ and R_-_) neurons. The middle column shows associative neurons for sound (the first character) and movement (the second character) that are a mixture of matched (M) or mismatched (m) and facilitatory (+) or suppressive (-). The right column shows associative neurons for sound (the first character) and choice outcome (the second character). (**D**) Comparison of the difference of decoding performance of sound frequency or behavioral outcome between tdT+ and tdT- populations in different layers. The average AUC result differences (tdT+ minus tdT-) over the sound presentation window and the 1-second window afterwards are shown. Each point corresponds to the result of an imaging session. For each boxplot, we ran the paired Wilcoxon signed-rank test, and the results are shown if ∗p < 0.05. (**E**) Comparison of the arrival time of different types of information in tdT+ or tdT- population in different layers. Each point corresponds to the result of an imaging session. In each subplot, we ran the paired Wilcoxon signed-rank test, and the results are shown with ∗p < 0.05. (**F**) The average noise correlation of all the tdT+ or tdT- neuron pairs in each session separated for different layers. Each point corresponds to the result of an imaging session. In each subplot, we ran the paired Wilcoxon signed-rank test, and the results are shown if ∗p < 0.05. (**G**) The average noise correlation between functionally defined neuron ensembles in tdT+ or tdT- population in different layers. SLN, SRN, L_+_N, L_-_N, R_+_N, R_-_N, O_+_N, and O_-_N were treated as different neuron clusters, and the average noise correlation among these ensembles was computed across sessions. (**H**) Comparison of the common noise source index (CNSI) for different functionally defined neuron ensembles in tdT+ or tdT- population in different layers. For each neuron type, e.g., sensory neurons (SLN and SRN), the common noise source index is the difference between the average within-cluster noise correlation, i.e., (SLN to SLN and SRN to SRN), and the between-cluster noise correlation, i.e., (SLN to SRN). Each point corresponds to the result of an imaging session. In each subplot, we ran the paired Wilcoxon signed-rank test, and the results are shown with ∗p < 0.05.

We then compared response properties between tdT+ and tdT- neurons from either L2/3 or L5 sessions, as TS-projecting neurons mostly reside in those layers. We combined different subregions as we focused more on projection-based identity here. To test whether any functionally defined cell types are enriched in tdT+ neurons, for each type, we compared the proportions of neurons belonging vs not belonging to that type between tdT+ and tdT- populations using Fisher’s exact test, separately for L2/3 (Fig. 5C, left) and L5 (Fig. 5C, right). We considered both single-feature encoding neuron types, including sensory (S, further includes *L* and *R*), outcome (O, further includes O_+_ and O_-_), and motor (Mt, further includes L and R, which then contain L_-_, L_+_, R_-_, and R_+_), as well as associative neuron types, including sensorimotor (includes mismatched tuning m, and matched tuning M, which further includes suppressive, m_-_ and M_-_, and facilitatory, m_+_ and M_+_, that can be further divided into each sensory, as indicated by the first character, and motor, as indicated by the second character, tuning combination), and sensory-outcome (similarly, the first character stands for sensory and the second for outcome tuning). In general, compared to tdT- neurons, tdT+ neurons in L5 were more likely to encode behavioral variables than L2/3. Specifically, associative types were enriched in tdT+ neurons, especially for matched sensorimotor neurons and outcome-related neurons (Fig. 5C, Table S7A).

We next compared the information encoding fidelity between tdT+ and tdT- populations (Fig. 5D, Table S7B), and found similar representation fidelity for both sensory and outcome signals. These results indicate that although TS-projecting neurons showed a higher likelihood of encoding various behavioral features, the precision of their representation was not higher compared to non-TS-projecting neurons.

We then asked whether the encoding of different behavioral variables shows different temporal dynamics between tdT+ and tdT- neurons. In L2/3, sensory encoding appeared earlier in tdT+ than tdT- neurons, while motor and outcome encoding were similar (Fig. 5E, left, Table S7C). In L5, motor information arrived earlier in the tdT+ than tdT- population (Fig. 5E, right, Table S7C). The above results suggest a layer-dependent specificity of TS-projecting neurons that preferentially contribute to early sensory encoding in L2/3 and motor encoding in L5.

Given their potential differential roles in behavioral encoding, we investigated whether TS-projecting and non-TS-projecting neurons differ in their population structure by noise correlation analysis. While the overall noise correlation was similar between tdT+ and tdT- populations in either layer (Fig. 5F, Table S7D), separating for different functionally defined neuron types, in both layers, revealed a stronger contrast in tdT+ than tdT- population for the average heatmap showing the noise correlation between each pair of neuron types (Fig. 5G). Accordingly, computing the CNSI showed that motor ensembles in L2/3 showed higher input heterogeneity in tdT+ than tdT- population (Fig. 5H, Table S7E), suggesting a strongly antagonistic input structure.

These results suggest that corticostriatal neurons rather represent a subgroup of specialized multi-functioning neurons that encode complex task variables. The rapid encoding of sensory and especially motor signals indicates that corticostriatal neurons might be positioned in an early step in the information processing hierarchy during a sound discrimination task, enabling fast decisions.

### OFC-projecting neurons showed limited functional enrichment but rapid sensory encoding

Having identified the specialized role of TS-projecting neurons, we next asked whether similar specialization was also present in a corticocortical pathway associated with decision making and outcome evaluation(*47, 65*), explicitly involving the lateral (LO) and ventral (VO) OFC. While OFC terminal activity in ACtx conveys behavioral information that modulates auditory encoding(*66, 67*), the feedforward part of this circuit remains poorly understood. We thus injected retrograde virus as above into left LO and VO, and imaged the ipsilateral ACtx (Fig. 6A, left). We imaged 737 co-labeled neurons in superficial L2/3 and lower L5 (Fig. 6A, middle and right) out of 11,425 Thy1+ neurons recorded from 41 sessions (Fig. S1B) from 6 animals.

**Fig. 6.**
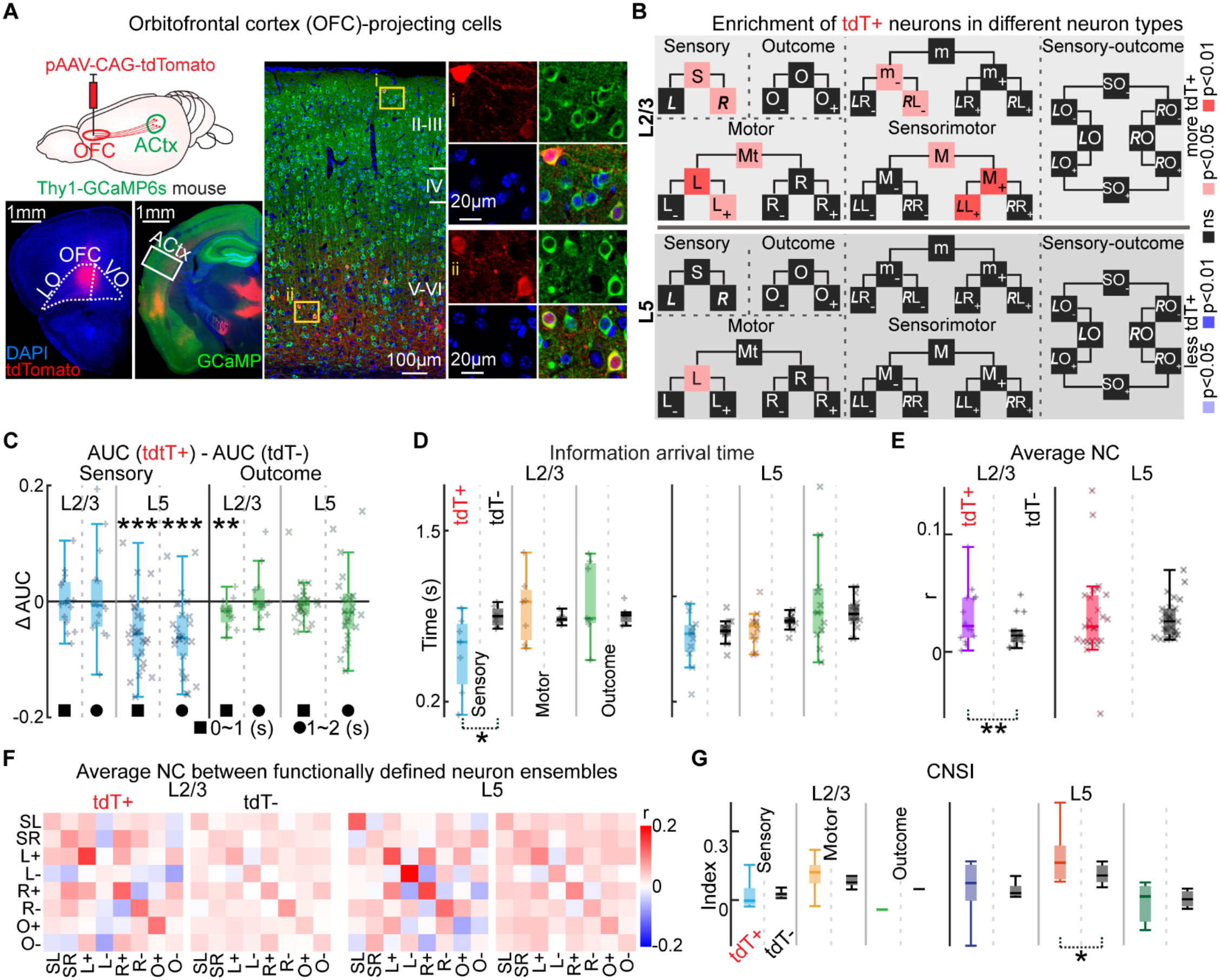
Response properties of OFC-projecting neurons. (**A**) The injection and verification of retrograde virus in the orbitofrontal cortex (OFC), and the verification of the co-expression of GCaMP6s and tdT in ACtx L2/3 and L5 cells. Top left, diagram showing the injection site in the brain atlas. Bottom left, immunostaining of a coronal slice of an experimental mouse at the injection site, with red being intrinsic signal showing the expression of tdTomato (tdT) from retrograde tracing and blue being DAPI staining showing the cell nuclei, and a slice showing ACtx, with color labels the same as above, and green being immunofluorescent staining against GFP. Middle, magnified view of the boxed area (ACtx) in the left under confocal microscopy. Right, magnified views of the two boxed areas in the middle, showing the separated (red: upper left, green: upper right, blue: lower left) and merged (lower right) channels for the co-labeled cells. (**B**) Enrichment of tdT+ neurons in different functionally defined neuron types. We compared the proportions of neurons belonging vs not belonging to each functionally defined neuron type between tdT+ and tdT- populations using Fisher’s exact test. For results from each layer, the left column shows sensory-responsive (S) neurons that include left (*L*) and right (*R*) frequency responsive neurons, outcome-responsive (O) neurons that include correct (O_+_) and wrong (O_-_) outcome responsive neurons, and movement-responsive (Mt) neurons that include both left (L) and right (R) movement responsive neurons which are further divided into facilitatory (L_+_ and R_+_) and suppressive (L_-_ and R_-_) neurons. The middle column shows associative neurons for sound (the first character) and movement (the second character) that are a mixture of matched (M) or mismatched (m) and facilitatory (+) or suppressive (-). The right column shows associative neurons for sound (the first character) and choice outcome (the second character). (**C**) Comparison of the difference of decoding performance of sound frequency or behavioral outcome between tdT+ and tdT- populations in different layers. The average AUC result differences (tdT+ minus tdT-) over the sound presentation window and the 1-second window afterwards are shown. Each point corresponds to the result of an imaging session. For each boxplot, we ran the paired Wilcoxon signed-rank test, and the results are shown if ∗p < 0.05, ∗∗p < 0.01, ∗∗∗p < 0.001. (**D**) Comparison of the arrival time of different types of information in tdT+ or tdT- population in different layers. Each point corresponds to the result of an imaging session. In each subplot, we ran the paired Wilcoxon signed-rank test, and the results are shown with ∗p < 0.05. (**E**) The average noise correlation of all the tdT+ or tdT- neuron pairs in each session separated for different layers. Each point corresponds to the result of an imaging session. In each subplot, we ran the paired Wilcoxon signed-rank test, and the results are shown if ∗p < 0.05, ∗∗p < 0.01. (**F**) The average noise correlation between functionally defined neuron ensembles in tdT+ or tdT- population in different layers. SLN, SRN, L_+_N, L_-_N, R_+_N, R_-_N, O_+_N, and O_-_N were treated as different neuron clusters, and the average noise correlation among these ensembles was computed across sessions. (**G**) Comparison of the common noise source index (CNSI) for different functionally defined neuron ensembles in tdT+ or tdT- population in different layers. For each neuron type, e.g., sensory neurons (SLN and SRN), the common noise source index is the difference between the average within-cluster noise correlation, i.e., (SLN to SLN and SRN to SRN), and the between-cluster noise correlation, i.e., (SLN to SRN). Each point corresponds to the result of an imaging session. In each subplot, we ran the paired Wilcoxon signed-rank test, and the results are shown with ∗p < 0.05.

Unlike TS-projecting neurons, OFC-projecting neurons only showed slightly higher encoding probability of a few sensory, motor, and sensorimotor variables than non-projecting neurons in L2/3, and almost no difference in L5 population (Fig. 6B, Table S8A). Despite their similar functional composition, sensory information was less faithfully represented in L5 OFC-projecting neurons, whereas outcome information was less faithfully represented in L2/3 OFC-projecting neurons (Fig. 6C, Table S8B).

However, sensory encoding appeared earlier in L2/3 OFC-projecting neurons than in non-OFC-projecting neurons (Fig. 6D, Table S8C). To further investigate their input variability, we found the overall noise correlation to be higher between OFC-projecting neurons than non-projecting population in L2/3, but was similar in L5 (Fig. 6E, Table S8D). Among different functionally defined neuron types (Fig. 6F), the CNSI for motor ensembles in L5 showed higher input heterogeneity in OFC-projecting neurons than non-projecting population (Fig. 6G, Table S8E).

Together, these results indicate that OFC-projecting neurons were not strongly enriched for encoding specific task variables. Instead, they differed from non-projecting neurons mainly in earlier sensory encoding and stronger antagonistic input structure for motor encoding. Thus, the ACtx–OFC pathway appears to be specialized primarily through the timing of sensory encoding and network organization of task-related signals, whereas the ACtx–TS pathway additionally shows stronger selection for neurons integrating sensory, motor, and outcome information.

### Interlaminar coupling mostly existed between L2/3-L4 and varied by cell types

Spatially distributed neurons within A1 L2/3 can be functionally connected (*68*). To examine if such distributed ensembles are also present between layers, we next investigated interlaminar correlations between neurons.

We simultaneously imaged L2/3, L4, and L5 using an ETL (Fig. 7A), which enabled us to investigate the laminar composition of noise-correlated ensembles and to identify whether shared variability is confined within each layer or could be distributed laminarly. To identify noise-correlated ensembles, we then performed hierarchical clustering based on the similarity distances indicated by the strength of noise correlation (Fig. 7B, see Methods). We found 49 ± 8 (mean ± standard deviation) valid noise-correlated clusters with an average cluster size of 12 ± 2 (mean ± standard deviation) per session. Next, we represented the result for each valid cluster by 3 layer vectors pointing 120° away from each other. The vector length indicated the normalized number of neurons that belong to each layer (Fig. 7C, top left). We then calculated the point where the sum of the layer vectors for each cluster pointed to and visualized the distribution of points from all sessions using kernel density estimation (Fig. 7C, top right). A more evenly distributed ensemble across layers would have 3 vectors with similar magnitudes close to unit that yield a sum close to zero, while if an ensemble is mostly composed of neurons from a single layer, it would result in a close to unit vector in that layer direction, and the magnitudes for the other 2 vectors would be close to 0, thus resulting in a sum close to the vertex.

**Fig. 7.**
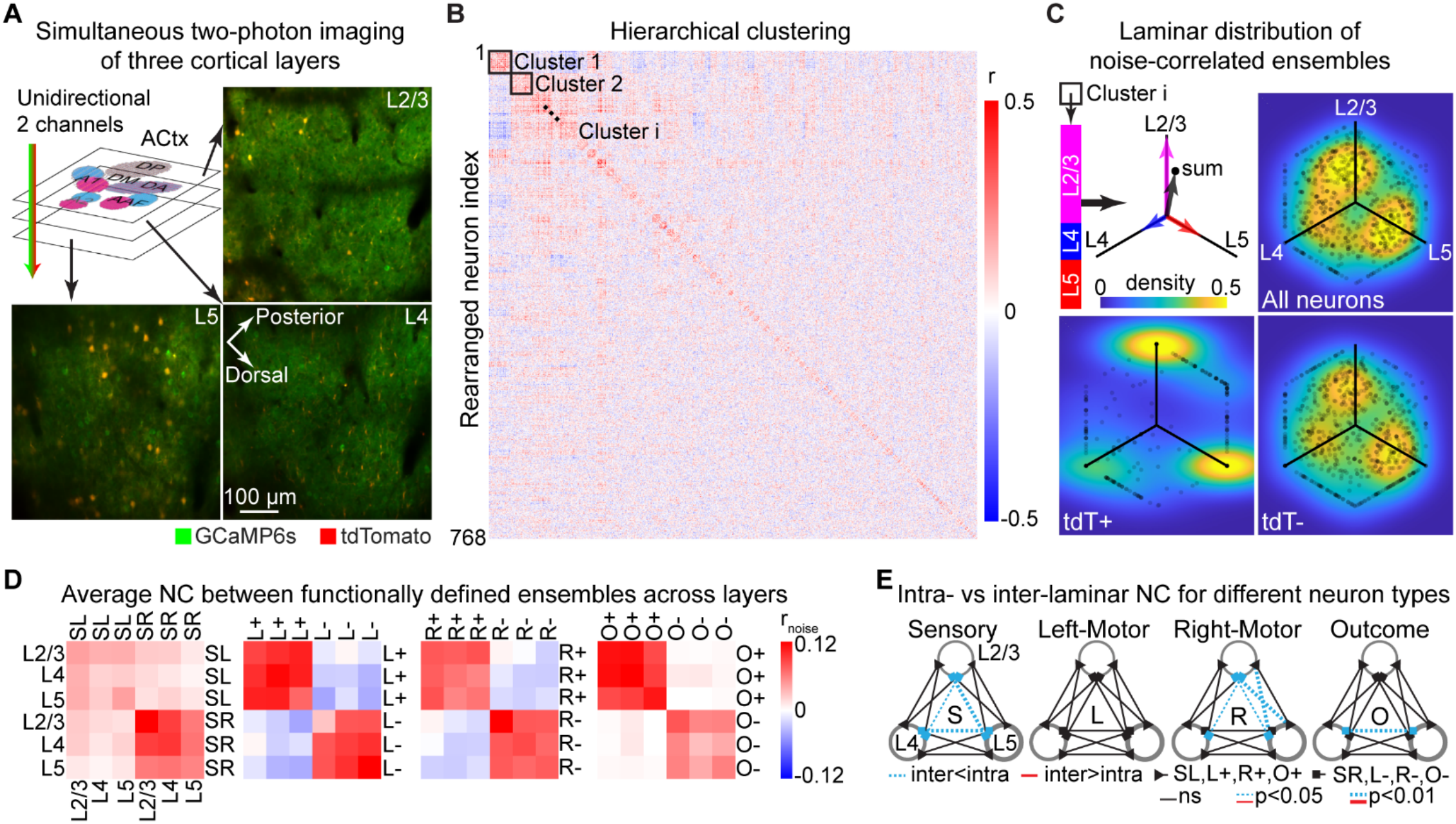
Interlaminar correlation among different neuron ensembles. (**A**) Paradigm showing the simultaneous acquisition of L2/3, L4, and L5 neurons using electrically tunable lenses (ETL). Green and red channels were scanned simultaneously with unidirectional layer scanning. Example fields of view of three layers of a session are shown. The images were obtained by averaging the whole registered imaging data. (**B**) Detection of noise-correlated ensembles using hierarchical clustering from an example session. Neurons were rearranged by their clustering index from the smallest to the largest ensemble size, along with their noise correlation results. (**C**) The laminar distribution of noise-correlated ensembles. Upper left, for each valid group of neurons after hierarchical clustering, the number of neurons that belong to each layer is counted as the magnitude of the vector for that layer and is normalized to compensate for the differences in the total number of neurons detected in each layer and to make the magnitude for the layer with the largest neuron count one. The vectors for the three layers are oriented 120° apart, and the sum of the three vectors for each cluster is shown as a dot in the plot. The estimated density of all points from valid clusters (upper right), calculated from tdT+ (TS-projecting) neurons (lower left), or from tdT- (non-projecting) neurons (lower right), is shown to represent interlaminar correlation among these neuron types. (**D**) The intra- and inter-laminar noise correlation between functionally defined neuron ensembles in different ACtx subregions. SLN, SRN, L+N, L-N, R+N, R-N, O+N, and O-N were treated as different neuron clusters, and the average noise correlation among these ensembles within or across L2/3, L4, and L5 was computed across sessions. (**E**) Comparison of the intra- and inter-laminar noise correlation. The average intralaminar correlation of each two layers is compared to the interlaminar correlation between these two layers separately for each neuron type with the same or opposite tunings using the paired Wilcoxon signed-rank test, and a higher interlaminar correlation is shown in red, and blue for lower.

We observed a high-density band connecting L4 and L2/3, and a high-density cloud near the L2/3 vertex that was shifted towards the L4 direction (Fig. 7C, top right). This indicated the existence of noise-correlated interlaminar ensembles composed of neurons from L2/3 and L4, consistent with ascending connections from L4 to L2/3(*69*). On the contrary, L4 and L5, as well as L2/3 and L5, were connected through a weaker band, and points formed a high-density cloud around the L5 vertex (Fig. 7C, top right). Such results indicated L5 contained ensembles that were mostly restricted within the layer. Moreover, we did not find a high-density cloud around the L4 vertex, suggesting a weaker tendency for ensembles to be confined within L4.

Separating the tdT+ and tdT- populations showed that in tdT+ population, points were largely confined within L2/3 and L5 vertices that formed two high-density clouds around them (Fig. 7C, lower left), reflecting a structural organization where TS-projecting neurons in L2/3 and L5 largely form segregated ensembles with limited interlaminar shared input. On the other hand, we observed a similar pattern in tdT- population as in the whole population (Fig. 7C, lower right), with slightly lower band strength between L2/3 and L4, and L2/3 and L5. Thus, in contrast to other cortical neurons, TS-projecting neurons have little interlaminar interconnectivity.

Given the laminar connection differences in TS neurons, we next asked whether the interlaminar functional connectivity is similar between different functionally defined neuron types. We computed the noise correlation between pairs that belong to different combinations of subtypes (e.g., for sensory neurons, LF and RF, motor) and layers (Each combination of two layers out of L2/3, L4, and L5). The correlation patterns mirrored those in Fig. 3C, regardless of the layer factor, suggesting that functionally defined groups interact across layers (Fig. 7D). To compare the strength of interlaminar interactions, for each interlaminar combination, e.g., between LF L2/3 and LF L4, we compared the values with the average of two intralaminar noise correlation combinations, i.e., between LF L2/3 and LF L2/3, and between LF L4 and LF L4 (Fig. 7E, Table S9). A similar or higher inter- than intra-laminar noise correlation indicates a strong cross-layer coupling, while a lower result suggests a more localized interlaminar ensemble. We found that sensory neurons mostly exhibited lower shared input variability between layers involving right-frequency responsive neurons (Table S9A). Both left motor (Table S9B) and outcome (Table S9D) neurons mostly showed equal correlation across all layers, but right motor neurons showed less correlated noise for L4-L2/3 and L2/3-L5, other than L4-L5 (Table S9C). These results indicate that the encoding of different behavioral variables engages distinct interlaminar circuits, exhibiting subtype-specific laminar coordination.

Altogether, these results suggest a layer- and cell type-specific organization of shared input variability in ACtx. Composition of interlaminar noise-correlated ensembles supports a laminar organization of shared input structure that is consistent with the classical cortical hierarchy, with strong coupling between L4 and L2/3 and more limited interactions involving L5, while projection-defined corticostriatal neurons exhibit more segregated organization confined within each layer. Moreover, functionally defined neuron types show different cross-layer coupling patterns, indicating that sensory, motor, and outcome information are shared and possibly integrated through distinct laminar circuit motifs.

## Discussion

Here, we used two-photon imaging to record the activity of a comprehensive set of neurons across ACtx layers and subregions in mice performing a 2AFC task. We found that while the encoding of behavioral variables was broadly distributed in ACtx, associative information tended to be preferentially encoded by corticostriatal neurons, especially those in L5. The temporal dynamics of behavioral encoding further revealed laminar differences for sensory encoding in the primary and motor or outcome encoding in higher-order subfields, and Cux2+ neurons also showed slightly more concurrent sensory and motor encoding than Thy1+ neurons. Together with a faster sensory or motor encoding in L2/3 or L5 corticostriatal neurons, respectively, and specialized fast sensory encoding in L2/3 OFC-projecting neurons, our results suggest distinct subregional, laminar, and cell-type-specific cortical organization for sensorimotor integration.

Neurons encoding sensory, motor, or outcome existed in all layers and subregions of ACtx, and differed only modestly in their distribution, indicating that the encoding of behaviorally relevant information is not confined to specific cortical compartments, but rather broadly distributed across ACtx. Such results likely reflect dense recurrent connections in cortical circuits(*70, 71*). In addition, we observed a bias in the modulatory responses, i.e., facilitatory vs suppressive, of the number of motor-encoding neurons that shifted towards more facilitation only for leftward but not rightward movement in the left but not the right hemisphere. As we have counterbalanced task contingencies and did not observe directional preference among animals, such asymmetrical facilitation towards ipsilateral wheel-turning movement might reflect handedness(*72*), or more importantly, circuit-level asymmetries(*73–75*). Alternatively, motor planning or motor copy signals(*73*) could show some degree of lateralization.

Previous study has shown that A1 L2/3 contains neurons linking sensory stimuli to behavioral choices(*18*). We extend this work by systematically examining sensorimotor interactions in a 2AFC task, which enabled the comparison between different stimulus–choice combinations. Most prior studies were restricted to a single layer or cortical area or used go/no-go tasks to probe sensorimotor integration. While go/no-go paradigms are sufficient for addressing many questions related to sensory processing, the sensorimotor mappings are asymmetric in that only one sensory input is associated with a motor response. This asymmetric mapping limits analysis of how sensory, motor, and outcome information is jointly represented and processed across ACtx subregions and layers. We found that task-defined rewarded associations, i.e., sensorimotor mapping rules, were embedded in the composition profile of the associative ensemble, which could reflect learned knowledge, i.e., task memory. This biased composition favored suppression for matched tunings (relative to the sensorimotor mapping that corresponds to the correct choice) and facilitation for mismatched tunings, and such bias increased with task proficiency, suggesting a predictive coding framework in which minimal prediction error would impose a suppressive effect on the network to reduce redundancy, whereas unexpected errors might enhance network responsiveness to trigger plasticity and update the learning model(*76–80*). We further determined how these associations are organized across ACtx subregions, layers, and projection-defined neuron populations, and found a broad distribution of these associative neurons, which were also enriched in TS-projecting population.

Our brain utilizes a mix of hierarchical and parallel(*81–83*) processing strategies to extract, integrate, and act upon sensory inputs(*84, 85*). On a temporal basis, we here found a functional stratification of sensory information flow from deeper to superficial layers in A1 but a reversed flow direction for motor or outcome information in AAF or A2 and DP, respectively, indicating possible corticocortical or top-down pathways that relay behavioral signals to specialized higher-order subregions for further processing and integration. Therefore, it is possible that AAF is a key locus in the recurrent sensorimotor processing loop by integrating sensory and motor information that drives decision(*86, 87*), while A2 and especially DP preferentially contribute to the process of outcome-related feedback signals that might guide behavioral adjustment to refine task performance. Moreover, such an earlier onset of sensory and a later appearance of motor or outcome information is in accordance with previous studies(*88–91*), except that we also observed choice-related information in superficial layers. Additionally, we found that outcome encoding was enhanced by post-sensory processing, e.g., the reliability of outcome information kept increasing even after sound offset, likely reflecting a cumulative integration of expectations or prediction errors(*90, 91*). Such prolonged outcome encoding could contribute to updating internal estimates of action value, hence influencing decision-making and behavioral performance on subsequent trials. Due to the kinetics of GCaMP6s, which have a delayed onset and prolonged decay on a hundreds-of-milliseconds scale, we were unable to capture the exact timing of each action potential, but could only indirectly infer neuronal responses from delayed calcium signals. More subtle differences in timing between the different neuronal populations might exist.

On a population level, our results suggest that inputs to L5 terminate at more spatially distributed targets compared to superficial layers, which implies a weakening of columnar structure, likely reflecting the integration of long-range corticocortical and subcortical inputs(*46, 92, 93*). In addition, we found antagonistic input sources related to motor ensembles with facilitatory or suppressive modulations (Fig. 3D). Those circuits are likely wired to integrate opposing motor signals and route distinct outputs to downstream targets such as the striatum or superior colliculus(*94, 95*). On the other hand, the outcome ensemble showed a more parallel input structure between correct and wrong encoding (Fig. 3D), indicating that they are conveyed through separate channels. Combined with the delayed emergence of outcome information across cortical layers and subregions, outcome encoding is likely shaped by diffuse modulatory inputs, potentially originating from top-down feedback from the frontal areas(*66, 96*), or dopaminergic systems such as the ventral tegmental area(*97, 98*). Moreover, noise-correlated ensembles spanned layers and showed a graded coupling pattern with the strongest connection between L4 and L2/3, weaker between L2/3 and L5, as well as between L4 and L5. This functional organization during active behavior is consistent with the canonical cortical connection hierarchy, and further shows distinct interlaminar coupling patterns for different functionally defined neuron ensembles in vivo.

We used genetic and projection-based labeling to dissect out key neuronal populations. We found that most of the response properties of the Cux2+ IT neurons were relatively similar to those of the Thy1+ population, suggesting a relatively conserved circuitry across these excitatory neuron populations. However, Cux2+ neurons did in general show a slightly more concurrent sensory and motor encoding than Thy1+ population. Given that in upper layers, they both represent a great proportion of excitatory neurons, it is possible that either a subgroup of Cux2+ neurons that are not present in Thy1+ population shows fast sensory and motor encoding, or alternatively, a subgroup in Thy1+ population that is not labeled by Cux2+ shows delayed motor encoding. In either case, our results suggest the presence of a functionally segregated neuron population that can also be distinguished from its genetic profiles, which might play a potential specialized role in sensorimotor integration.

Moreover, we observed a faster encoding of sensory and motor information in corticostriatal neurons. Given that corticostriatal neurons were also enriched in the associative encoding of sensorimotor and sensory-outcome signals, it is likely that they convey integrated sensorimotor information to the striatum during task performance. Corticostriatal neurons also showed minimal interlaminar interactions, thus form distinct populations in L2/3 and L5. Corticostriatal neurons might thus directly drive decisions and serve as an interface between cortical sensorimotor processing and subcortical decision circuits, as the striatum is thought to play a key role in reinforcement learning and action selection. Given the non-connected groups of corticostriatal neurons in L2/3 and L5 we speculate that these cells project to different target neurons in the striatum.

On the other hand, OFC-projecting neurons also form two spatially separated populations which fall further apart than corticostriatal neurons, with one in very superficial L2/3, and the other in lower L5 to upper L6. L2/3 OFC-projecting neurons were enriched in behavioral encoding, but not as strong as corticostriatal neurons, which also showed a faster sensory encoding. However, L5 population was not substantially different from its non-projecting counterpart, indicating a more selective functional specialization of the superficial OFC-projecting population for fast sensory processing. Given that OFC is involved in decision making and outcome evaluation, fast sensory input to OFC might shape these computations.

Overall, our results reveal a distributed yet structured auditory cortical architecture tuned to learned behavioral demands.

## Methods

### Animals

In this study, for the Thy1+ dataset, we used 5 male and 7 female adult mice that were the F1 generation of C57BL/6J-Tg(Thy1-GCaMP6s)GP4.3Dkim/J (JAX# 024275) crossed with B6.CAST-Cdh23Ahl+/Kjn mice (JAX# 002756), which have minimal hearing loss throughout their lifespan(*53*). Additionally, for the corticostriatal dataset, we used 2 male and 2 female mice, and for the OFC dataset, we used 3 male and 3 female mice, from the above breeding. For the Cux2+ dataset, we used 3 male and 5 female adult mice. We first obtained the offspring from the breeding between Cux2tm3.1(cre/ERT2)Mull (MMRRC# 32779) and B6.CAST-Cdh23Ahl+/Kjn (JAX# 002756) mice that carried both Cux2-CreERT2 and the Cdh23Ahl alleles, and crossed them with Ai162(TIT2L-GC6s-ICL-tTA2)-D mice (JAX# 031562) to obtain their F1 generation as experimental mice, which also have minimal hearing loss throughout their lifespan. We induced the recombination in the Cux2 experimental mice by intraperitoneal injection of 75 mg/kg body weight tamoxifen (catalog #T5648-5G, Sigma-Aldrich) dissolved in sunflower oil (catalog #S5007-1L, Sigma-Aldrich) at P30 for 5 consecutive days. These 30 mice came from 10 litters, aged between 2 and 4 months when training started, and were less than 6 months old when the imaging data were collected. Littermates of the same sex were randomly assigned to experimental groups, and we balanced the number of male and female mice in each group to avoid any potential influence of sex. All mice were housed in a 12-h reverse light/dark cycle room in the institutional animal colony before and after the experiments, and all experiments were conducted during their dark cycle. All protocols and procedures were approved by the Johns Hopkins Institutional Care and Use Committee.

### Surgery

All surgeries were performed as previously described(*99*). We subcutaneously injected 0.1 ml of dexamethasone (2 mg/ml, VetOne) 0.5 to 1 hour before surgery to prevent brain swelling during cranial window implant. We also subcutaneously administered 0.1 ml of dexamethasone (2 mg/ml) right before each surgery. Anesthesia was induced using isoflurane (4% induction, 1.5% maintenance, VetOne). We first removed hair on the top of the head and then removed the skin and soft tissues underneath using disinfected scissors and scalpel blades. Cranial window surgery was then performed on the left (for Thy1+, Cux2+, and OFC datasets) or right (for the corticostriatal dataset) side of the skull by first removing muscles on the dorsal and caudal sides to expose the skull. The center of the window location was determined by landmarks on the skull. We then removed a circular area of the skull with a diameter approximately equaling 3.5 mm with a dental drill. For the corticostriatal dataset, we would then perform a stereotaxic injection of 150 nL full-titer (≥ 7 × 10^12^ vg/ml) retrograde virus pAAV-CAG-tdTomato (codon diversified) (addgene #59462) into TS (-1.82 mm A/P, 3.40 mm M/L, 2.65 mm D/V) using Nanoject III (Drummond Scientific Company) at a rate of 180 nL/min, and similarly for the OFC dataset, we would inject 80 nL into OFC (2.50 mm A/P, 1.10 mm M/L, 1.60 mm D/V)). We next placed a custom-made cranial window on top after cleaning the exposed brain surface using sterile saline. The window was made with a layer of 3 mm round coverslips (catalog #64–0720-CS-3R, Warner Instruments) stacked at the center of a 4 mm round coverslip (catalog #64–0724-CS4R, Warner Instruments) and secured with optic glue (catalog #NOA71, Norland Products). We then sealed the edge of the window with Kwik-sil (World Precision Instruments) and applied dental cement (C&B Metabond) to secure the window to the skull. A custom-designed headplate was mounted to the skull and dental cement was used to cover the rest of the exposed area of the skull (C&B Metabond). After the surgery, we subcutaneously injected cefazolin (300 mg/kg, West Ward Pharmaceuticals) and meloxicam (5 mg/kg, VetOne), and we placed the mouse under a heat lamp for recovery of 30 min before putting them back in the home-cage. We also subcutaneously administered the same amounts of dexamethasone, cefazolin, and meloxicam on days 1, 2, and 3 post-surgery. We began training 14 days after the surgery.

### Immunohistochemistry and imaging

Mice were transcardially perfused with cold phosphate buffered saline (PBS) and 4% paraformaldehyde (Electron Microscopy Sciences) under deep anesthesia (Fluriso, VetOne). The perfused brain was fixed in 4% paraformaldehyde for 24 h before being transferred to a PBS solution. The brain was sectioned with a vibrating microtome in the coronal plane at a thickness of 50 μm and stored in PBS until use. To identify GFP-immunopositive cells, we performed immunohistochemistry using standard protocols. A blocking solution was prepared with 5% normal goat serum (catalog #5560-0007, SeraCare) and 0.3% Triton X-100 (Sigma). We incubated selected brain slices in the blocking solution at room temperature for 90 min before incubating overnight in chicken-anti-GFP (1:500, ab13970, Abcam) at 4°C. We washed the slices three times before incubating them in secondary antibodies (goat anti-chicken, labeled with Alexa Fluor 488, 1:500, A11039, Invitrogen). We eventually mounted slices with an antifade mounting medium containing DAPI (H-1200, Vectashield). The slices were imaged with a fluorescence microscope (BZ-X710, Keyence; 4 × Plan APO lens) and a confocal microscope (LSM 800, Carl Zeiss; 20 × Plan APO lens). Images were then processed with Fiji software. Fluorescence intensities were modified for visualization purposes.

### Behavioral paradigm and training

Mice were water-restricted throughout the training. We would, however, deliver them free water if the body weights were less than 80% of their initial weights at the end of each training day to ensure the survival and normality of the mice. We first put mice into the training chamber for 1 to 3 days for acclimation and would constantly provide water from the spout. The mice were placed inside a plastic tube and were mounted by a custom-designed headplate holder. During acclimation, each mouse would stay in the chamber until it consumed 1 mL of water, which was determined by the change in body weight. The auditory discrimination training would begin after acclimation.

The behavioral paradigm is similar to what was previously described(*20*). In the two-alternative forced choice tone discrimination task, we trained the mice to turn the wheel to one (e.g. left) direction when hearing a 70 dB sound pressure level (SPL) 1 second 10 Hz fully amplitude-modulated low-frequency (10 kHz) tone and to the opposite direction (e.g., right) for 70 dB SPL 1 second 10 Hz fully amplitude-modulated high-frequency (40 kHz) tone. All sound waveforms were generated by UR12 USB Audio Interface (Steinberg) and routed to an ED1 speaker driver (Tucker-Davis Technologies) for presentation using an ES1 speaker (Tucker-Davis Technologies). The speaker was located 10 centimeters away from the animal’s contralateral ear with respect to the imaging side. We calibrated tones of different frequencies in situ with a B&K microphone (Bruel & Kjaer 4944-A). Choices were considered made once the wheel was turned to pass a threshold of 15° in either direction, which would result in a correct or wrong outcome. Trials with no decision made during the choice period (4 seconds after the tone onset) were considered miss trials. Correct trials were rewarded with a drop of water (opening the pump for 200 ms, approximately 20 μL). To prevent bias in the wheel-turning direction of mice, we implemented debiasing methods during training once the animals reached about 50% hit rates. We would repeat the trial with the wrong outcome until the animal corrected its behavior. On each training day, the animals must either make 100 correct choices or get trained for one hour, whichever is achieved earlier.

We started to perform two-photon imaging on the behaving animal once the hit rate reached 80% for three consecutive days. During each behavior session, low-frequency trials and high-frequency trials were presented randomly with a randomized minimum base inter-trial interval (ITI) of 4 to 6 seconds plus time for reward consumption (2 seconds). A new trial would only be delivered when it passed ITI from the end of its previous trial, and the animal held still for at least 1 second (changes in rotary readouts not passing a threshold of 9° in either direction within 1 second). Each behavior session lasted for 33 to 40 minutes, during which, behavioral results, including rotary readout, licking activity, timestamp for each trial onset, trial type, and trial outcome, were continuously recorded.

### Identification of subregions in ACtx

We identified different ACtx subregions by the axis of the tonotopy gradient based on previously described methods using widefield imaging(*19*). The subregions were identified approximately two weeks after surgeries and before the start of behavioral training. A set of tones with frequencies ranging from 4 to 64 kHz with half-octave gaps was played at 3 attenuation levels (0, 20, and 40 dB) to capture the tonotopy axis. Subregions of the ACtx were then manually determined based on the frequency response areas map and anatomical positions (Fig. S1A), including the primary auditory cortex (A1), the secondary auditory cortex (A2), the anterior auditory field (AAF), the dorsal medial auditory field (DM), the dorsal anterior auditory field (DA), and the dorsal posterior auditory field (DP).

### Identification of layers in ACtx

Besides using the Cux2+ transgenic mouse line as a genetic upper-layer marker(*62*), we used a Gaussian process regression model to identify layers in the Thy1+ dataset. To do so, we first identified layers in the corticostriatal dataset as true labels. Given that the distribution of corticostriatal neurons is localized in L2/3 and L5, and is sparse in L4(*100–102*), we could easily distinguish L4 from L2/3 and L5 during imaging, where only apical dendrite originated from deeper layers can be seen (Fig. S1C, Fig. 7A). With the help of those true layer labels, we found that the median soma size, along with the image depth, can be indicative of the layer identity (Fig. S1D, left). We found a slight decrease in the normalized median soma size from L2/3 to L4 as we imaged deeper, followed by a sudden increase as we went deeper into L5, which also makes sense biologically(*103*). We normalized the soma size across different datasets to compensate for the systematic shift of patterns we observed across different spatial resolutions, likely due to differences in segmentation precision. Using those data, we fit a Gaussian process regression model using MATLAB fitrgp function and a squared exponential kernel with a separate length scale per predictor. We validated the results using 5-fold cross-validation and repeated it 10,000 times, and yielded 97.04% ± 0.98% accuracy. Using the fitted model, we only mislabeled 1 session out of 105 sessions in the corticostriatal dataset (Fig. S1D, left). We eventually used this model to infer the layer identities in the Thy1+ and Cux2+ datasets (Fig. S1D, right), and although trained on Thy1+ population, the model seems to also generalize well for a different genetic neuron marker, Cux2.

### Two-photon imaging during behavior

Two-photon imaging was performed using a Bruker Ultima 2Pplus microscope with a 16× objective (Nikon, 0.80 NA, 3.0 mm WD). The laser (Coherent Discovery) was tuned at 920nm to excite the green fluorescence of the calcium (Ca2+) indicators(*52*), as well as the red anatomical marker (tdTomato) in the corticostriatal and orbitofrontal dataset. In each imaging session, we recorded the Ca2+ activity from one of the ACtx subregions at a random depth shallower than 600 (μm) below the brain surface. Each imaging field of view was captured by resonant galvo scanning of either a 512×512 pixel-sized area at 30 Hz with a pixel size of 1.084 (μm) to better capture response dynamics or a 1024×1024 pixel-sized area at 15 Hz with a pixel size of 0.542 (μm) to better capture spatial resolution. For the corticostriatal dataset, we acquired both green and red channels simultaneously with the same temporal resolution as in the single-channel case. For the ETL sessions where we simultaneously scanned three layers, we further downsampled the spatial resolution to have a 256×256 pixel-sized area at 10 Hz with a pixel size of 2.168 (μm) to compensate for the slower ETL scanning speed. We adopted unidirectional scanning, i.e., the scanning is repeatedly performed on the upper, middle, and lower layer (U-M-L-U-M-L), instead of bidirectional scanning (U-M-L-L-M-U) to maintain consistent temporal spacing between layers. The onset of each trial was signaled by a trial trigger sent through the GPIO extension board of the Raspberry Pi computer that functioned as the delivery of behavioral trials. The trial triggers were recorded through the PrairieView software (version 5.8) together with the imaging frame triggers as voltage recording signals and were used to synchronize the imaging data and behavioral data.

### Pre-processing of two-photon imaging data

We used Suite2p to perform motion correction, region of interest (ROI, i.e., cell) detection, and fluorescence trace (*F_ra_*_w_) extraction from raw recording data on all sessions. To correct for neuropil responses (*F_neuropil_*), we computed: *F* = *F_ra_*_w_ − 0.7 × *F_neuropil_*, as commonly adopted by other studies. For each trial, we further corrected for baseline fluorescence fluctuations by computing: Δ*F*/*F* = (*F_trial_* − *F̄_baseline_*)/*F̄_baseline_* for each detected ROI, where *F_trial_* is the *F* trace during the selected time window for each trial, i.e., -1 to 2 seconds related to the trial onset, and *F̄_baseline_* is the average *F* trace during the baseline window, i.e., -1 to 0 second related to the trial onset.

### Behavioral analysis

There are in total 6 different trial outcomes, including left correct (LC), left wrong (LW), left miss (LM), right correct (RC), right wrong (RW), and right miss trials (RM). We calculated the choice rate by: *CR* = (*LC* + *LW* + *RC* + *RW*)/(*LC* + *LW* + *LM* + *RC* + *RW* + *RM*) to measure how well the animal was engaging in the task. To evaluate the degree of choice bias in each turning direction, we then computed the left hit rate by: *HR_left_* = (*LC*)/(*LC* + *LW*), and similarly, the right hit rate by: *HR_ri_*_gℎ*t*_ = (*RC*)/(*RC* + *RW*). Choice bias was hence determined by: *Bias* = |*HR_left_* − *HR_ri_*_gℎ*t*_|. To determine the discriminability, we used the sensitivity index, d’, as a measurement, by: *d*′ = *z*(*HR_left_*) − *z*(1 − *HR_right_*) = *z*(*HR_right_*) − *z*(1 − *HR_left_*), where *z* refers to the normal inverse cumulative distribution function. We computed all the above metrics for each session.

### Data inclusion criteria

We successfully trained around 80% of the animals for the task, as indicated by being available to be imaged within around a month of training. An additional small proportion of them either could not perform as well during imaging, or the window went bad by the time of imaging, resulting in around 75% of all the animals remaining before training. We included sessions that behaviorally show discriminability between two sound frequencies by setting *d*′ > 1, resulting in a total of 376 (Thy1+: 182, Cux2+: 78, corticostriatal: 60 + ETL: 15 (treated as 45 when analyzed separately for different layers), OFC: 41) sessions from 30 animals being included in the analysis. In each session, we included ROIs that were labeled as cells by suite2p, and also excluded those that seemed to have strong neuropil activity, as determined by at any time point, having a ΔF/F higher than 2000%. We considered the remaining ROIs as neurons. Out of 406,731 ROIs detected, 204,959 of them are considered neurons.

### Identification of tdT+ ROIs

We determined whether or not a given ROI is labeled as tdT+ or tdT- by the redcell parameter given by the Suite2p processing. We chose the threshold to be 0.57, where the difference between the average rate for discovering more tdT+ ROIs in L2/3/5 and in L4 peaks in the corticostriatal datasets.

### Classification of neuron types

We used a generalized mixed-effects model to test for the significance of each behavioral variable in explaining the response variances of each neuron. In each model, the response variable is the average ΔF/F of one neuron over the 1-second window during the sound presentation of each trial. The fixed effects include the categorical sound stimulus identity, numerical averaged wheel turning degrees during the same 1-second window threshold for non-positive values (left turning encoding), and for non-negative values (right turning encoding), numerical choice outcomes (-1 for wrong, 0 for miss, and 1 for correct), and a random effects variable of trial order to account for systematic response fluctuations or drift during the recording:

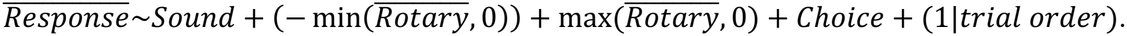

Variables that showed significant effects were indicative of neuronal responsiveness to those features for each neuron. We implemented the model using MATLAB fitglme with normal distribution and identity link function.

### Quantification of sensory, motor, and outcome information

We measured the information by first computing the average response differences for each neuron across different trial types and normalizing by the average response confidence interval (CI) of different trial types. Specifically, for each neuron, we averaged its ΔF/F traces across 6 different trial outcomes, i.e., ΔF/F|_LC_, ΔF/F|_LM_, ΔF/F|_LW_, ΔF/F|_RC_, ΔF/F|_RM_, ΔF/F|_RW_, and obtained their corresponding 95% CI half width, i.e., CIW|_LC_, CIW|_LM_, CIW|_LW_, CIW|_RC_, CIW|_RM_, CIW|_RW_. For the sensory, movement, and choice information of each neuron, the average response differences were computed as:

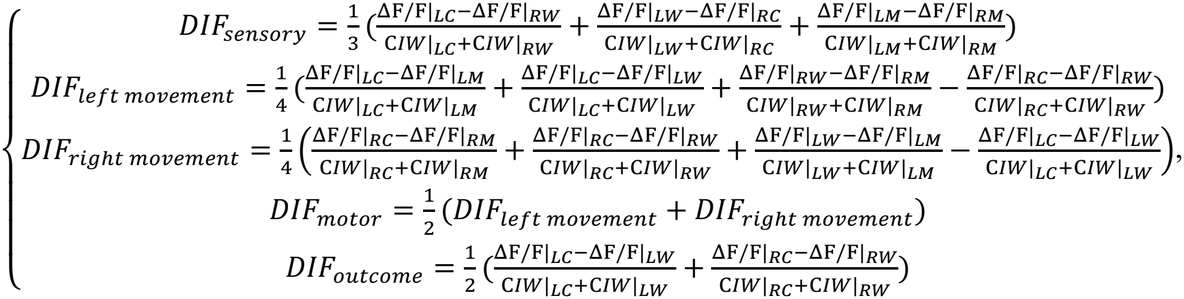

whereas given that we did not restrict on the presence of miss trials, if any session lacks miss trials, any term in the equation that requires miss trials is removed from the equation, and we would calculate the average without considering those additional terms. We then smoothed each response difference trace by a median filter of size 3 to reduce the false positive rate for later analysis. For any response difference trace of each neuron i, we next binarized the trace by determining if at any time point the absolute value is higher than 3 standard deviations of the baseline:

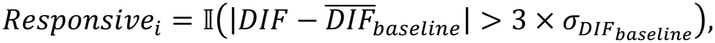

where I is the indicator function, *D̅I̅F̅_baseline_* is the average over baseline, *σ_DIFbaseline_* is the standard deviation of the baseline, and the baseline is the time window from -1 to 0 seconds related to the trial onset. We finally counted the number of neurons that entered the responsive phase at each timepoint, t, and normalized by the maximum number of responsive neurons of each information type (sensory, movement, or choice) in the session as the information index:

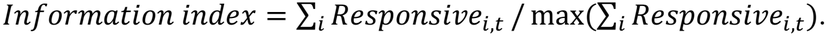

### Linear classifier for decoding neuronal responses

We used a linear support vector machine (SVM) as the classifier for neuronal responses, implemented by MATLAB fitclinear function. We adopted ridge regularization to prevent overfitting, and the stochastic gradient descent solver to optimize the objective function. For the training of each model, we used the ΔF/F of all the neurons of each session and at each specific timepoint spanning from -1 to 2 seconds relative to the trial onset. To classify sound frequency, we used LC and RC trials as two classes, and to classify behavioral outcome, we used correct (LC and RC) and wrong trials (LW and RW) as two classes. We split the training and testing dataset by 80% and 20% ratio. Leave-one-out cross-validation was performed during the training of each model to evaluate its performance, such that all data would have been used as a testing dataset after 5-fold cross-validation. Given that wrong trials are much fewer than correct trials in learned animals, to ensure samples from the two classes were both presented in the testing dataset, we here only included sessions that have at least 5 samples for each class. The area under the receiver operating characteristic (ROC) curve (AUC) was calculated as an evaluation metric for the model performance. During model training, we matched the sample sizes between the two classes by randomly up-sampling the class with fewer samples to ensure equal representation of data from the two classes and avoid class imbalance biases. For the corticostriatal dataset, to ensure a fair comparison between tdT+ and tdT- populations, given their differences in the total number of neurons, we downsampled the tdT- population to match the number of neurons in the tdT+ population during each model training, and repeated the training 50 times to minimize the effect of random sampling, and for the OFC dataset, we repeated the training 200 times given the lower tdT+ ratio compared to the corticostriatal dataset.

### Noise correlation

We used noise correlation to measure shared trial-to-trial variations between neuron pairs that are independent of the actual signals they convey. For each trial, we averaged the ΔF/F of each neuron across the 0 to 1 second window relative to the trial onset. We then computed the average responses across all low- or high-frequency correct, miss, or wrong trials (6 different trial types) for each neuron, and subtracted this averaged signal response from the response of each trial of the corresponding type to obtain the noise response. We then computed the noise correlation between each pair of neurons using noise responses from all trials, and we implemented the calculation using MATLAB corr function. To calculate the normalized noise correlation over pair distances, we averaged the noise correlation between pairs within 100 μm distance bins and normalized the values by the average noise correlation of all pairs for each session. To emphasize the differences between layers, we then calculated the difference between the normalized noise correlation over pair distances in each layer and the mean values across all layers for each subregion, as the laminar noise correlation deviation.

### Hierarchical clustering

From the noise correlation matrix, we then performed hierarchical clustering that separates neurons based on their correlation distances, which captured the neuron ensembles with high within-cluster noise correlation. We implemented the clustering using MATLAB clusterdata function with the farthest distance as the linkage function to ensure compactness among clusters. We set a cutoff value of c = 1.03 as a criterion to separate different clusters, given that this threshold maximized the clustering performance: argmax_*c*_ *P*(*c*). To compute the clustering performance, we first evaluated each cluster by comparing the average noise correlation between pairs that belong to the same cluster or belong to different clusters, using the paired Wilcoxon signed-rank test. Clusters that showed significantly (p < 0.05) higher within-cluster than between-cluster correlation were considered valid clusters, and we computed the fraction of neurons that belong to valid clusters for each session i at threshold c: *N_c_*_,*i*_. We then calculated the average difference between within-cluster and between-cluster correlation across included neurons for each session i at threshold c: *D_c_*_,*i*_. We then defined the performance as *P*(*c*) = ∑*_i_ N_c_*_,*i*_ · ∑*_i_ D_c_*_,*i*_. For the analysis of the laminar distribution of interlaminar noise-correlated ensembles from ETL sessions, we visualized the distribution using the ksdensity function in MATLAB.

### Statistics

Data are presented as mean ± 95% confidence intervals for calcium traces, and mean ± SEM for all other data, if applicable. All statistical tests were performed in MATLAB R2021b. The Kolmogorov-Smirnov test was first used on each data group to see if the data followed a normal distribution. For groups of data that all followed a normal distribution, a two-tailed Student’s t-test was used to test whether the means of the two groups were equal. Should data from any group fail to follow a normal distribution, a two-sided Wilcoxon rank-sum test was performed, and for paired groups, we used Wilcoxon signed-rank test. For comparisons involving multiple independent groups, we used the Kruskal–Wallis test, and if different groups were from repeated measurements, we used the Friedman test. For comparisons involving two or more categorical variables, we used n-way ANOVA with a linear model. For all comparisons that involved multiple groups, we used Tukey’s test as a post hoc test for multiple comparisons. For comparisons involving continuous variables, e.g., depth, we used linear regression to test the significance. All statistical data can be found in the main text, figures, and supplementary tables. Annotations of p-values were made by: ∗∗∗p < 0.001, ∗∗0.001 ≤ p < 0.01, and ∗0.01 ≤ p < 0.05.

## DATA AVAILABILITY

Two-photon and widefield calcium imaging ROI traces and other data generated in this study will be deposited in the Johns Hopkins Research Data Repository.

## CODE AVAILABILITY

All custom code used for data analysis will be deposited at the Johns Hopkins Research Data Repository.

## Acknowledgment

M.W. and P.O.K. conceived the study. M.W. performed experiments and analyzed data. M.W. and P.O.K. wrote the paper. We thank Dr. Nicholas J. Michelson, Yunru Chen, Jade Daher, Chih-ting Chen, Marina Cardoso de Oliveira, and Kaiwen Shi for their comments on the paper, and the support from all lab members. Supported by NIH R01DC017785 (POK).

