## Supplementary Figures and Tables for "Distributed encoding of behavioral variables in auditory cortex shows structured laminar and subregional organization"


### Supplementary Material

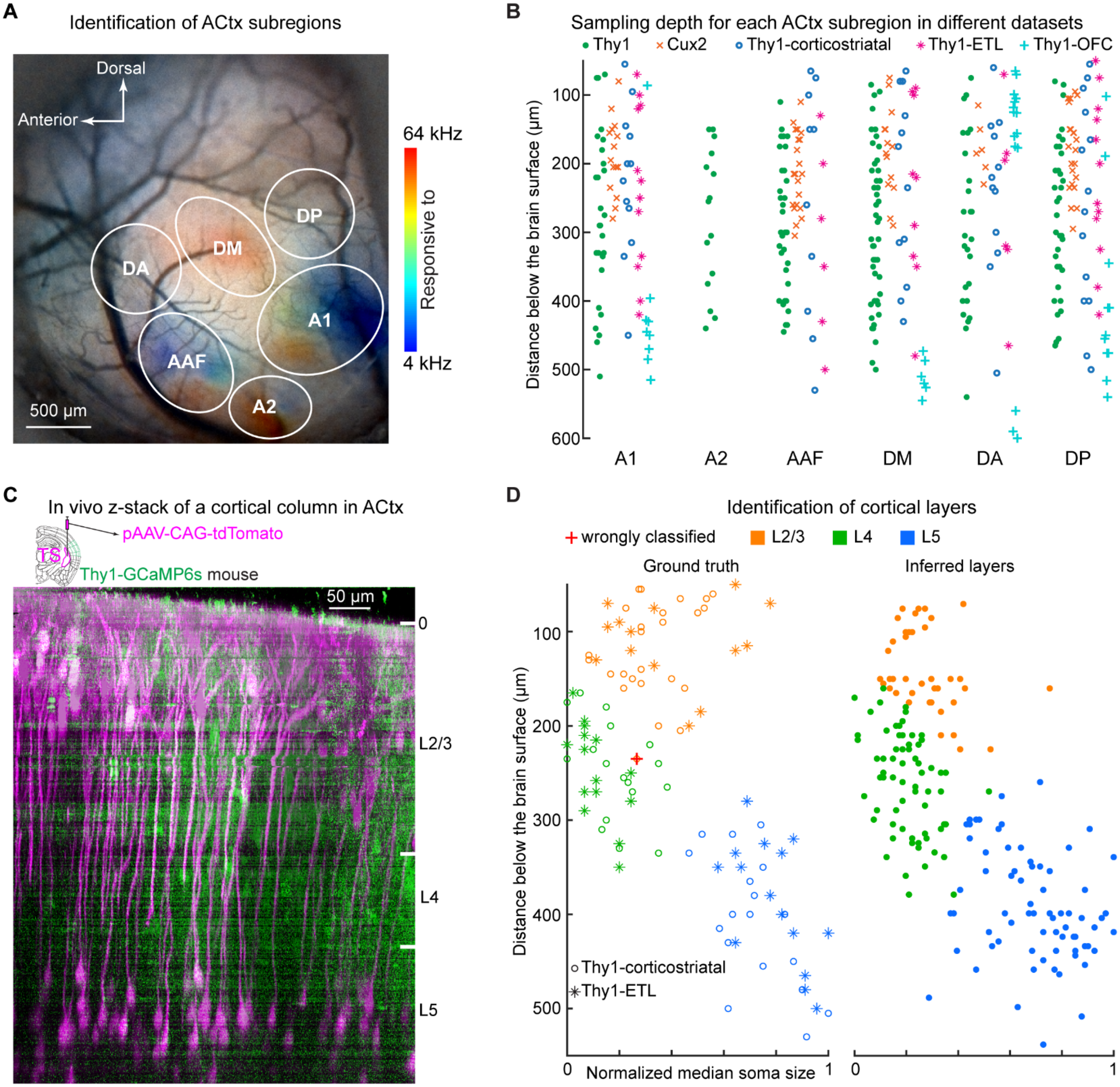


**Fig. S1. The sampling of different subregions and layers of the auditory cortex (ACtx).**

(**A**) The identification of ACtx subregions by widefield imaging. The average fluorescence responses ($\Delta F/F$) to a set of tones with frequencies ranging from 4 to 64 kHz with half-octave gaps at 30 dB are shown in different colors and are superimposed on the raw widefield image. A1, primary ACtx; A2, secondary ACtx; AAF, anterior auditory field; DM, dorsal medial auditory field; DA, dorsal anterior auditory field; DP, dorsal posterior auditory field. (**B**) The sampling depth range for each ACtx subregion and dataset. Each dot represents the imaging depth for a session, zeroed at the brain surface. (**C**) In vivo z-stack of a cortical column in ACtx. Corticostriatal neurons are labeled and shown in magenta. (**D**) The identification of layers in different datasets. Results for both ground truth (left) and inferred layers (right) are shown.

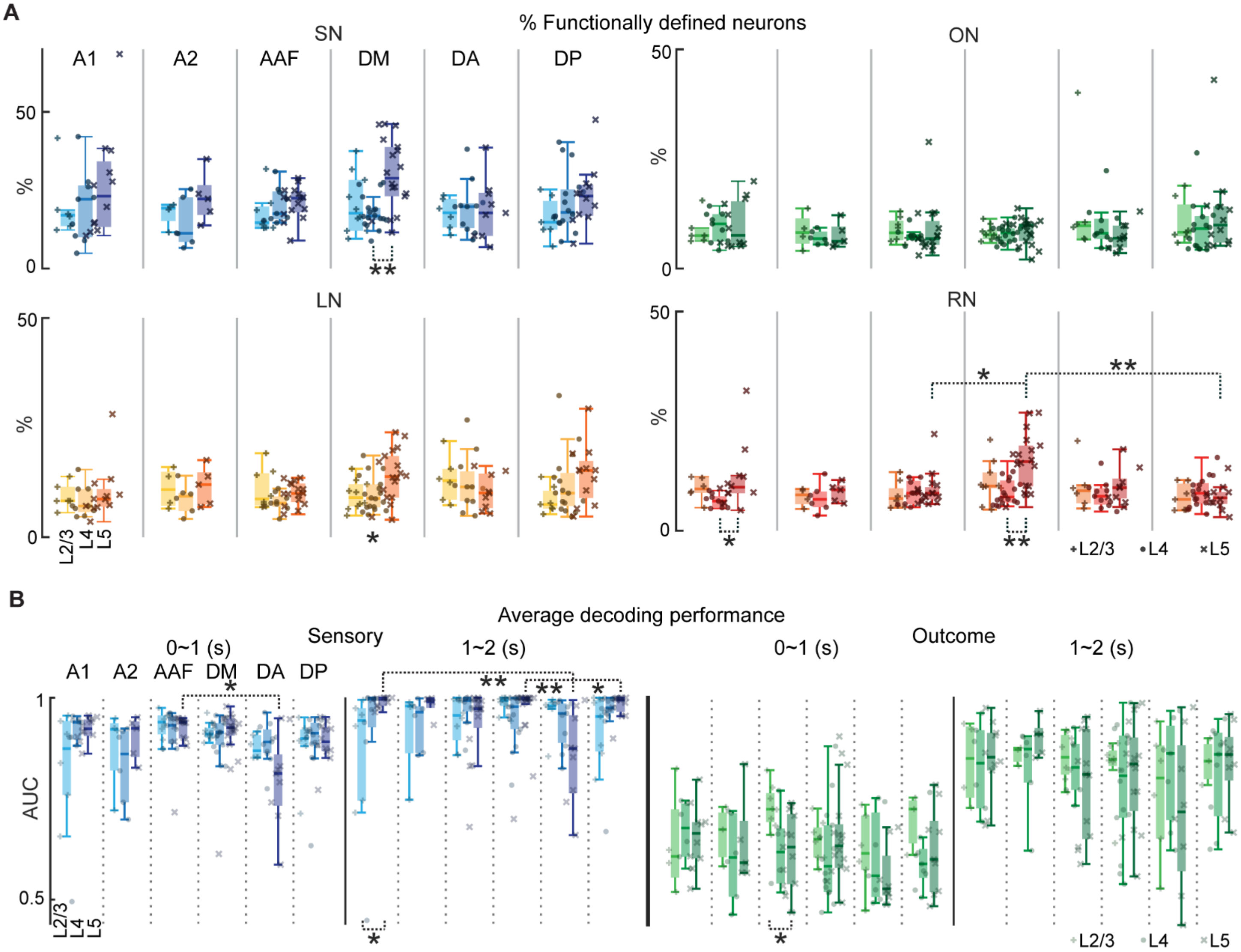


**Fig. S2. Abundance of different functionally defined neurons and the encoding fidelity in ACtx.**

(**A**) The fraction of different types of neurons in different ACtx subregions and layers. Each point corresponds to the result of an imaging session. In each subplot, we ran the Kruskal–Wallis test separately on the data either in each subregion (significance shown at the bottom) for laminar comparison, or in each layer (significance shown at the top) for comparison across subregions, and post-hoc multiple comparison results are shown, with $*p < 0.05$, $**p < 0.01$. If the Kruskal–Wallis test detected significance but not the post-hoc test, we would show the significance as isolated asterisks in the subplot without specifying exact groups (as in the upper right panel, the fourth subplot). (**B**) Comparison of the decoding performance of sensory or outcome information across different ACtx subregions and layers. The average AUC results over the sound presentation window and the 1-second window afterwards were used in the comparison. Each point corresponds to the result of an imaging session. In each subplot, we ran the Kruskal–Wallis test separately on the data either in each subregion (significance shown at the bottom) for laminar comparison, or in each layer (significance shown at the top) for comparison across subregions, and post-hoc multiple comparison results are shown, with $*p < 0.05$, $**p < 0.01$.

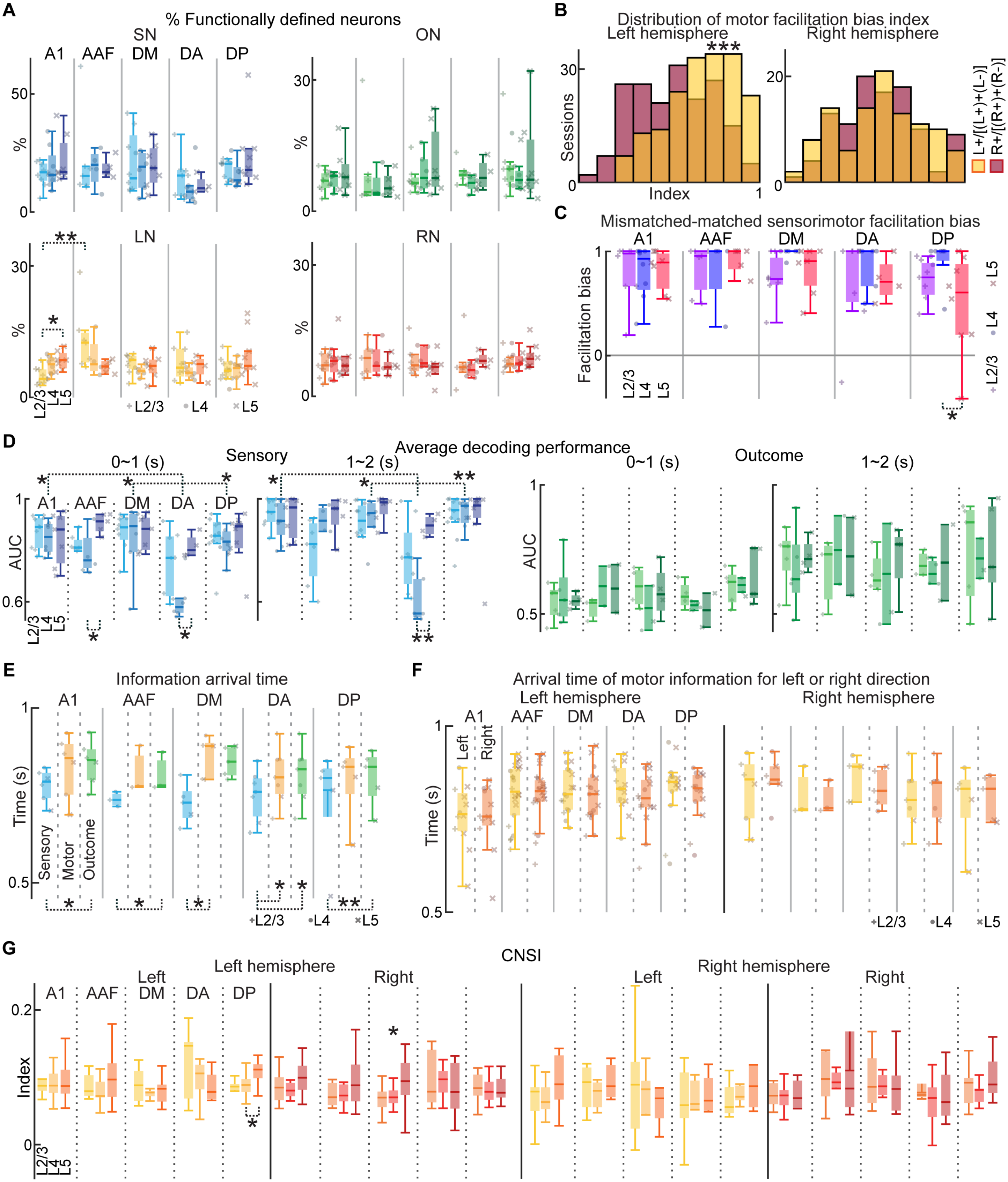



**Fig. S3. Comparisons of the data from the right hemisphere.**

(**A**) The fraction of different types of neurons in different subregions and layers in the right hemisphere. Each point corresponds to the result of an imaging session. In each subplot, we ran the Kruskal–Wallis test separately on the data either in each subregion (significance shown at the bottom) for laminar comparison, or in each layer (significance shown at the top) for comparison across subregions, and post-hoc multiple comparison results are shown, with $*p < 0.05$, $**p < 0.01$. (**B**)

The distributions of the motor facilitatory-suppressive index for the left and right movement in both hemispheres. For each movement direction in each session, the index was calculated by dividing the number of neurons that show facilitatory responses by the total number of neurons that show either facilitatory or suppressive responses (i.e., all motor encoding neurons in that direction). We ran the paired Wilcoxon signed-rank test, and the results are shown with $*p < 0.05$, $**p < 0.01$, $***p < 0.001$. (**C**) The mismatched-matched sensorimotor facilitation bias in different subregions and layers in the right hemisphere. Each point corresponds to the result of an imaging session. We ran the Kruskal–Wallis test separately on the data either in each subregion (significance shown at the bottom) for laminar comparison, or in each layer (significance shown at the top) for comparison across subregions, and post-hoc multiple comparison results are shown, with $*p < 0.05$. (**D**) Comparison of the decoding performance of sensory or outcome information across different subregions and layers in the right hemisphere. The average AUC results over the sound presentation window and the 1-second window afterwards were used in the comparison. Each point corresponds to the result of an imaging session. In each subplot, we ran the Kruskal–Wallis test separately on the data either in each subregion (significance shown at the bottom) for laminar comparison, or in each layer (significance shown at the top) for comparison across subregions, and post-hoc multiple comparison results are shown, with $*p < 0.05$, $**p < 0.01$. (**E**) Comparison of the arrival time of different types of information across different subregions in the right hemisphere. Each point corresponds to the result of an imaging session. In each subplot, we ran the Friedman test on the data in each subregion (significance shown at the bottom) for comparison across different information types, or the Kruskal–Wallis test for each type of information (significance shown at the type labels) for comparison across subregions, and post-hoc multiple comparison results are shown, with $*p < 0.05$, $**p < 0.01$. (**F**) Comparison of the arrival time of left and right motor information across different subregions in both hemispheres. Each point corresponds to the result of an imaging session. In each subplot for each hemisphere, we ran the Friedman test on the data in each subregion (significance shown at the bottom) for comparison between left versus right motor information, or the Kruskal–Wallis test for each motor direction (significance shown at the type labels) for comparison across subregions, and post-hoc multiple comparison results are shown if $*p < 0.05$. (**G**) Comparison of the common noise source index for left and right motor encoding neuron ensembles across different subregions and layers in both hemispheres. Each point corresponds to the result of an imaging session. In each subplot for either left or right motor encoding ensemble in either hemisphere, we ran the Kruskal–Wallis test separately on the data either in each subregion (significance shown at the bottom) for laminar comparison, or in each layer (significance shown at the top) for comparison across subregions, and post-hoc multiple comparison results are shown, with $*p < 0.05$.

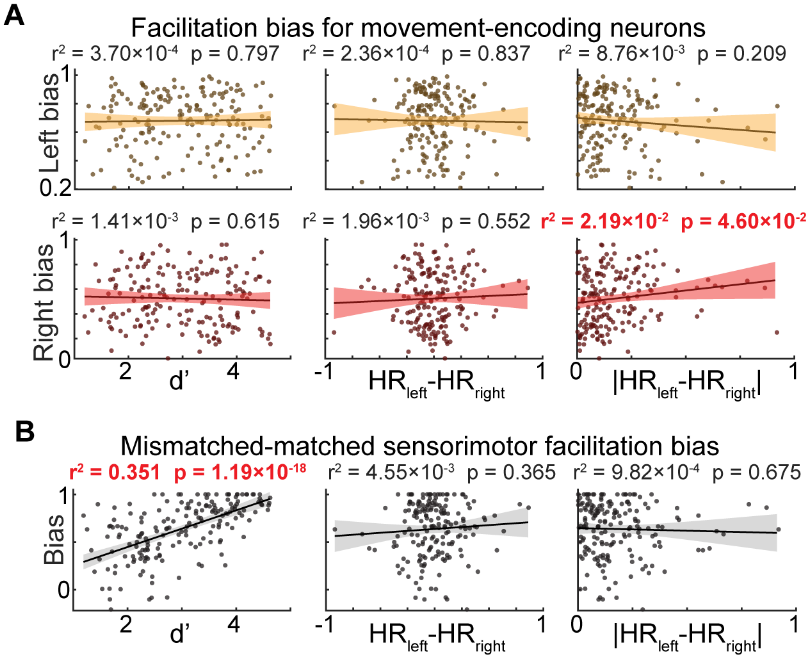


**Fig. S4. Correlations of the facilitation bias with behavioral performance.**

(**A**) Correlations between the facilitation bias for left (the first row) or right (the second row) motor encoding neurons and the behavioral performance. Different columns represent various performance evaluation metrics, including the d’ (the first column), the wheel-turning bias as indicated by the hit rate (HR) differences between left- and right-frequency trials (the second column), and the absolute value of this bias (the third column). Each point corresponds to the result of an imaging session. The regression line of all the points in each subplot is plotted in a solid line, with the shaded areas representing 95% confidence intervals. (**B**) Correlations between the mismatched-matched facilitation bias and the behavioral performance. Results are presented in the same way as described above.

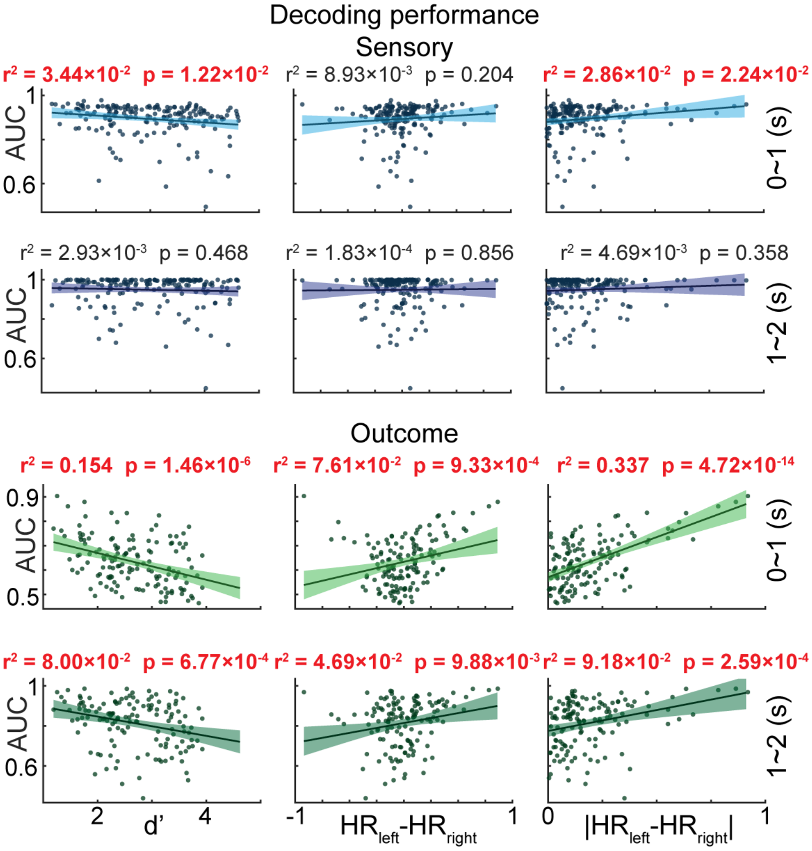


**Fig. S5. Correlations of the decoding performance with behavioral performance.**

Correlations between the decoding performance of sensory (the first two rows) or outcome (the last two rows) information and the behavioral performance over the sound presentation window (the first row of each information type) or the 1-second window afterwards (the second row of each information type). Different columns represent various performance evaluation metrics, including the d’ (the first column), the wheel-turning bias as indicated by the hit rate (HR) differences between left- and right-frequency trials (the second column), and the absolute value of this bias (the third column). Each point corresponds to the result of an imaging session. The regression line of all the points in each subplot is plotted in a solid line, with the shaded areas representing 95% confidence intervals.

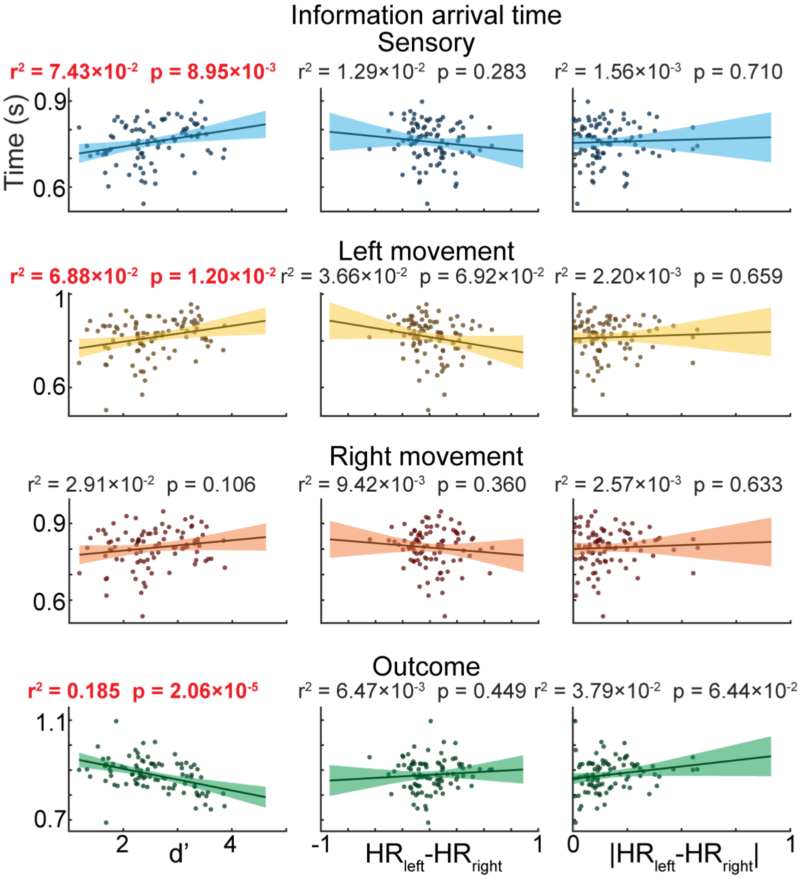


**Fig. S6. Correlations of the information arrival time with behavioral performance.**

Correlations between the arrival time of different types of information, including sensory (the first row), left motor (the second row), right motor (the third row), or outcome (the last row), and the behavioral performance. Different columns represent various performance evaluation metrics, including the d’ (the first column), the wheel-turning bias as indicated by the hit rate (HR) differences between left- and right-frequency trials (the second column), and the absolute value of this bias (the third column). Each point corresponds to the result of an imaging session. The regression line of all the points in each subplot is plotted in a solid line, with the shaded areas representing 95% confidence intervals.

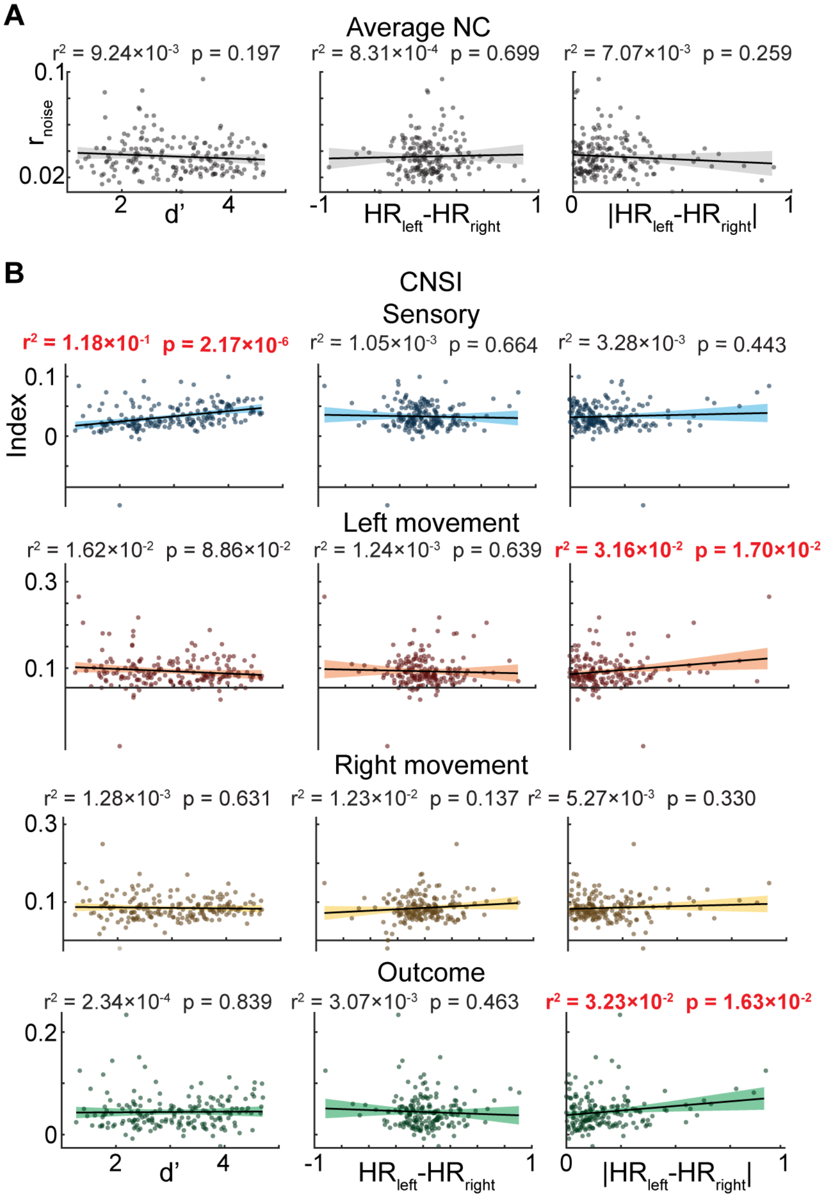


**Fig. S7. Correlations of the noise correlation analysis results with behavioral performance.**

(**A**) Correlations between the average noise correlation of all the neuron pairs and the behavioral performance. Different columns represent various performance evaluation metrics, including the d’ (the first column), the wheel-turning bias as indicated by the hit rate (HR) differences between left- and right-frequency trials (the second column), and the absolute value of this bias (the third column). Each point corresponds to the result of an imaging session. The regression line of all the points in each subplot is plotted in a solid line, with the shaded areas representing 95% confidence intervals. (**B**) Correlations between the common noise source index for different functionally defined neuron ensembles, including sensory (the upper left row), left motor (the upper right row), right motor (the lower left row), or outcome (the lower right row), and the behavioral performance. Results are presented in the same way as described above.

| **A. The fraction of sensory neurons (SN)** | | | | | |
|---|---|---|---|---|---|
| A1 | A2 | AAF | DM | DA | DP |
| $2,0.89,6.41×10^{-1}$ | $2,2.64,2.67×10^{-1}$ | $2,3.98,1.37×10^{-1}$ | $2,9.49,8.70×10^{-3}$ | $2,0.10,9.53×10^{-1}$ | $2,3.91,1.41×10^{-1}$ |
| Multiple comparison | | | | | |
| Subregion | Group 1 | Group 2 | Comparison interval | | p-value |
| DM | L2/3 | L4 | [-9.7297,15.0852] | | $8.69×10^{-1}$ |
| | L2/3 | L5 | [-23.0074,1.8074] | | $1.12×10^{-1}$ |
| | L4 | L5 | [-23.7640,-2.7916] | | $8.44×10^{-3}$ |
| L2/3 | | L4 | | L5 | |
| $5,0.89,9.71×10^{-1}$ | | $5,3.61,6.07×10^{-1}$ | | $5,8.30,1.40×10^{-1}$ | |
| **B. The fraction of left-motor neurons (LN)** | | | | | |
| A1 | A2 | AAF | DM | DA | DP |
| $2,1.41,4.95×10^{-1}$ | $2,0.94,6.24×10^{-1}$ | $2,2.63,2.69×10^{-1}$ | $2,6.70,3.51×10^{-2}$ | $2,1.10,5.78×10^{-1}$ | $2,4.04,1.32×10^{-1}$ |
| Multiple comparison | | | | | |
| Subregion | Group 1 | Group 2 | Comparison interval | | p-value |
| DM | L2/3 | L4 | [-12.5519,12.2630] | | $1.00×10^{0}$ |
| | L2/3 | L5 | [-22.9963,1.8185] | | $1.12×10^{-1}$ |
| | L4 | L5 | [-20.9306,0.0418] | | $5.12×10^{-2}$ |
| L2/3 | | L4 | | L5 | |
| $5,5.36,3.74×10^{-1}$ | | $5,5.78,3.29×10^{-1}$ | | $5,10.17,7.05×10^{-2}$ | |
| **C. The fraction of right-motor neurons (RN)** | | | | | |
| A1 | A2 | AAF | DM | DA | DP |
| $2,8.05,1.79×10^{-2}$ | $2,1.21,5.47×10^{-1}$ | $2,1.43,4.89×10^{-1}$ | $2,11.15,3.79×10^{-3}$ | $2,1.06,5.89×10^{-1}$ | $2,1.31,5.20×10^{-1}$ |
| Multiple comparison | | | | | |
| Subregion | Group 1 | Group 2 | Comparison interval | | p-value |
| A1 | L2/3 | L4 | [-1.1918,18.4140] | | $9.86×10^{-2}$ |
| | L2/3 | L5 | [-10.1332,8.4665] | | $9.76×10^{-1}$ |
| | L4 | L5 | [-17.6461,-1.2427] | | $1.91×10^{-2}$ |
| DM | L2/3 | L4 | [-6.9074,17.9074] | | $5.52×10^{-1}$ |
| | L2/3 | L5 | [-21.7408,3.0741] | | $1.82×10^{-1}$ |
| | L4 | L5 | [-25.3195,-4.3471] | | $2.63×10^{-3}$ |
| L2/3 | | L4 | | L5 | |
| $5,5.75,3.31×10^{-1}$ | | $5,4.14,5.29×10^{-1}$ | | $5,17.56,3.56×10^{-3}$ | |
| Multiple comparison | | | | | |
| Layer | Group 1 | Group 2 | Comparison interval | | p-value |
| L5 | A1 | A2 | [-22.6291,40.8624] | | $9.64×10^{-1}$ |
| | A1 | AAF | [-13.2962,32.2545] | | $8.44×10^{-1}$ |
| | A1 | DM | [-34.1987,10.2543] | | $6.42×10^{-1}$ |
| | A1 | DA | [-20.7154,31.8821] | | $9.91×10^{-1}$ |
| | A1 | DP | [-6.5146,42.1812] | | $2.94×10^{-1}$ |
| | A2 | AAF | [-30.1939,30.9189] | | $1.00×10^{0}$ |
| | A2 | DM | [-51.2384,9.0606] | | $3.46×10^{-1}$ |
| | A2 | DA | [-36.7989,29.7322] | | $1.00×10^{0}$ |
| | A2 | DP | [-23.0291,40.4624] | | $9.71×10^{-1}$ |
| | AAF | DM | [-41.9432,-0.9596] | | $3.39×10^{-2}$ |
| | AAF | DA | [-28.7458,20.9541] | | $9.98×10^{-1}$ |
| | AAF | DP | [-14.4212,31.1295] | | $9.03×10^{-1}$ |
| | DM | DA | [-6.7923,41.9034] | | $3.11×10^{-1}$ |
| | DM | DP | [7.5791,52.0320] | | $1.84×10^{-3}$ |

| | | | | | |
|---|---|---|---|---|---|
| | DA | DP | [-14.0487,38.5487] | | $7.70×10^{-1}$ |
| **D. The fraction of outcome neurons (ON)** | | | | | |
| A1 | A2 | AAF | DM | DA | DP |
| $2,0.04,9.80×10^{-1}$ | $2,0.44,8.04×10^{-1}$ | $2,0.91,6.35×10^{-1}$ | $2,1.80,4.08×10^{-1}$ | $2,1.98,3.71×10^{-1}$ | $2,1.15,5.62×10^{-1}$ |
| L2/3 | | L4 | | L5 | |
| $5,1.86,8.69×10^{-1}$ | | $5,2.97,7.04×10^{-1}$ | | $5,4.54,4.75×10^{-1}$ | |
| **E. The mismatched-matched facilitation bias** | | | | | |
| A1 | A2 | AAF | DM | DA | DP |
| $2,2.47,2.91×10^{-1}$ | $2,1.97,3.73×10^{-1}$ | $2,6.71,3.49×10^{-2}$ | $2,3.35,1.87×10^{-1}$ | $2,3.34,1.89×10^{-1}$ | $2,1.21,5.47×10^{-1}$ |
| Multiple comparison | | | | | |
| Subregion | Group 1 | Group 2 | Comparison interval | | p-value |
| AAF | L2/3 | L4 | [-22.5379,-0.5176] | | $3.76×10^{-2}$ |
| | L2/3 | L5 | [-13.1240,6.4990] | | $7.08×10^{-1}$ |
| | L4 | L5 | [-1.2259,17.6564] | | $1.03×10^{-1}$ |
| L2/3 | | L4 | | L5 | |
| $5,5.38,3.72×10^{-1}$ | | $5,8.55,1.29×10^{-1}$ | | $5,0.25,9.99×10^{-1}$ | |

**Table S1. The comparisons of the fraction of SN (A), LN (B), RN (C), ON (D), and the mismatched-matched facilitation bias (E) in different ACtx subregions and layers, related to Fig. 1 and Fig. S2.** We used the Kruskal-Wallis to test the significance of the layer factor in each subregion, and the significance of the subregion factor in each layer, and present as: (df, $χ^2$, p). For the factor that showed significance ($p < 0.05$, marked in red), we further present the multiple comparison results for each pair of groups within that factor and show the comparison interval ([lower, upper]) and p-value in separate columns. A1, primary ACtx; A2, secondary ACtx; AAF, anterior auditory field; DM, dorsal medial auditory field; DA, dorsal anterior auditory field; DP, dorsal posterior auditory field.

**A. The fraction of sensory neurons (SN)**

| A1 | AAF | DM | DA | DP |
|---|---|---|---|---|
| $2,1.10,5.77×10^{-1}$ | $2,0.50,7.80×10^{-1}$ | $2,0.13,9.38×10^{-1}$ | $2,1.15,5.61×10^{-1}$ | $2,1.83,4.00×10^{-1}$ |

| L2/3 | L4 | L5 |
|---|---|---|
| $4,2.27,6.87×10^{-1}$ | $4,4.90,2.98×10^{-1}$ | $4,5.53,2.37×10^{-1}$ |

**B. The fraction of left-motor neurons (LN)**

| A1 | AAF | DM | DA | DP |
|---|---|---|---|---|
| $2,8.20,1.66×10^{-2}$ | $2,4.04,1.33×10^{-1}$ | $2,3.34,1.88×10^{-1}$ | $2,1.07,5.86×10^{-1}$ | $2,1.76,4.14×10^{-1}$ |

Multiple comparison

| Subregion | Group 1 | Group 2 | Comparison interval | p-value |
|---|---|---|---|---|
| A1 | L2/3 | L4 | [-15.0944,1.0111] | $1.01×10^{-1}$ |
| | L2/3 | L5 | [-18.0184,-1.3149] | $1.83×10^{-2}$ |
| | L4 | L5 | [-11.2021,5.9521] | $7.53×10^{-1}$ |

| L2/3 | L4 | L5 |
|---|---|---|
| $4,13.81,7.93×10^{-3}$ | $4,3.59,4.64×10^{-1}$ | $4,1.46,8.33×10^{-1}$ |

Multiple comparison

| Layer | Group 1 | Group 2 | Comparison interval | p-value |
|---|---|---|---|---|
| L2/3 | A1 | AAF | [-37.3721,-5.2311] | $2.77×10^{-3}$ |
| | A1 | DM | [-28.1897,2.8008] | $1.67×10^{-1}$ |
| | A1 | DA | [-25.9397,5.0508] | $3.51×10^{-1}$ |
| | A1 | DP | [-23.4397,7.5508] | $6.29×10^{-1}$ |
| | AAF | DM | [-7.8969,25.1112] | $6.13×10^{-1}$ |
| | AAF | DA | [-5.6469,27.3612] | $3.77×10^{-1}$ |
| | AAF | DP | [-3.1469,29.8612] | $1.77×10^{-1}$ |
| | DM | DA | [-13.6945,18.1945] | $9.95×10^{-1}$ |
| | DM | DP | [-11.1945,20.6945] | $9.27×10^{-1}$ |
| | DA | DP | [-13.4445,18.4445] | $9.93×10^{-1}$ |

**C. The fraction of right-motor neurons (RN)**

| A1 | AAF | DM | DA | DP |
|---|---|---|---|---|
| $2,0.03,9.83×10^{-1}$ | $2,0.31,8.58×10^{-1}$ | $2,2.01,3.66×10^{-1}$ | $2,3.94,1.39×10^{-1}$ | $2,1.50,4.73×10^{-1}$ |

| L2/3 | L4 | L5 |
|---|---|---|
| $4,1.14,8.88×10^{-1}$ | $4,3.98,4.08×10^{-1}$ | $4,5.55,2.35×10^{-1}$ |

**D. The fraction of outcome neurons (ON)**

| A1 | AAF | DM | DA | DP |
|---|---|---|---|---|
| $2,0.18,9.13×10^{-1}$ | $2,0.07,9.65×10^{-1}$ | $2,0.48,7.88×10^{-1}$ | $2,4.62,9.93×10^{-2}$ | $2,0.62,7.35×10^{-1}$ |

| L2/3 | L4 | L5 |
|---|---|---|
| $4,5.70,2.23×10^{-1}$ | $4,3.84,4.28×10^{-1}$ | $4,2.07,7.24×10^{-1}$ |

**E. The motor facilitation bias index**

| | | | |
|---|---|---|---|
| Left hemisphere: | $182,13039,1.01×10^{-11}$ | Right hemisphere: | $105,2834,4.90×10^{-1}$ |

**F. The mismatched-matched facilitation bias**

| A1 | AAF | DM | DA | DP |
|---|---|---|---|---|
| $2,0.28,8.68×10^{-1}$ | $2,0.42,8.11×10^{-1}$ | $2,4.71,9.50×10^{-2}$ | $2,0.68,7.12×10^{-1}$ | $2,7.20,2.73×10^{-2}$ |

Multiple comparison

| Subregion | Group 1 | Group 2 | Comparison interval | p-value |
|---|---|---|---|---|
| DP | L2/3 | L4 | [-15.0016,1.3051] | $1.20×10^{-1}$ |
| | L2/3 | L5 | [-6.4391,9.8676] | $8.75×10^{-1}$ |
| | L4 | L5 | [0.6856,16.4394] | $2.92×10^{-2}$ |

| L2/3 | L4 | L5 |
|---|---|---|

| | | |
|---|---|---|
| $4,2.60,6.27×10^{-1}$ | $4,3.06,5.49×10^{-1}$ | $4,5.81,2.14×10^{-1}$ |

**G. The average sensory decoding performance during sound presentation (0~1 (s))**

| A1 | AAF | DM | DA | DP |
|---|---|---|---|---|
| $2,0.58,7.49×10^{-1}$ | $2,6.75,3.42×10^{-2}$ | $2,0.06,9.72×10^{-1}$ | $2,8.74,1.27×10^{-2}$ | $2,1.65,4.38×10^{-1}$ |

Multiple comparison

| Subregion | Group 1 | Group 2 | Comparison interval | p-value |
|---|---|---|---|---|
| AAF | L2/3 | L4 | [-5.4938,8.4938] | $8.70×10^{-1}$ |
| | L2/3 | L5 | [-12.5336,0.5336] | $7.96×10^{-2}$ |
| | L4 | L5 | [-14.9852,-0.0148] | $4.94×10^{-2}$ |
| DA | L2/3 | L4 | [-0.2572,13.2572] | $6.24×10^{-2}$ |
| | L2/3 | L5 | [-10.6620,4.6620] | $6.29×10^{-1}$ |
| | L4 | L5 | [-17.5764,-1.4236] | $1.61×10^{-2}$ |

| L2/3 | L4 | L5 |
|---|---|---|
| $4,9.53,4.92×10^{-2}$ | $4,14.08,7.06×10^{-3}$ | $4,4.76,3.13×10^{-1}$ |

Multiple comparison

| Layer | Group 1 | Group 2 | Comparison interval | p-value |
|---|---|---|---|---|
| L2/3 | A1 | AAF | [-6.1499,25.9911] | $4.44×10^{-1}$ |
| | A1 | DM | [-17.0924,13.8980] | $9.99×10^{-1}$ |
| | A1 | DA | [-2.7174,28.2730] | $1.62×10^{-1}$ |
| | A1 | DP | [-13.9674,17.0230] | $9.99×10^{-1}$ |
| | AAF | DM | [-28.0219,4.9862] | $3.15×10^{-1}$ |
| | AAF | DA | [-13.6469,19.3612] | $9.90×10^{-1}$ |
| | AAF | DP | [-24.8969,8.1112] | $6.36×10^{-1}$ |
| | DM | DA | [-1.5695,30.3195] | $1.00×10^{-1}$ |
| | DM | DP | [-12.8195,19.0695] | $9.84×10^{-1}$ |
| | DA | DP | [-27.1945,4.6945] | $3.04×10^{-1}$ |
| L4 | A1 | AAF | [-9.0449,22.2949] | $7.78×10^{-1}$ |
| | A1 | DM | [-15.1945,12.4445] | $9.99×10^{-1}$ |
| | A1 | DA | [2.3055,29.9445] | $1.27×10^{-2}$ |
| | A1 | DP | [-10.6694,14.9194] | $9.91×10^{-1}$ |
| | AAF | DM | [-24.5175,8.5175] | $6.78×10^{-1}$ |
| | AAF | DA | [-7.0175,26.0175] | $5.17×10^{-1}$ |
| | AAF | DP | [-20.1699,11.1699] | $9.36×10^{-1}$ |
| | DM | DA | [2.7263,32.2737] | $1.08×10^{-2}$ |
| | DM | DP | [-10.3195,17.3195] | $9.59×10^{-1}$ |
| | DA | DP | [-27.8195,-0.1805] | $4.53×10^{-2}$ |

**H. The average sensory decoding performance after sound presentation (1~2 (s))**

| A1 | AAF | DM | DA | DP |
|---|---|---|---|---|
| $2,0.83,6.61×10^{-1}$ | $2,5.85,5.36×10^{-2}$ | $2,2.01,3.66×10^{-1}$ | $2,9.66,7.99×10^{-3}$ | $2,0.25,8.82×10^{-1}$ |

Multiple comparison

| Subregion | Group 1 | Group 2 | Comparison interval | p-value |
|---|---|---|---|---|
| DA | L2/3 | L4 | [-0.2156,13.2989] | $6.02×10^{-2}$ |
| | L2/3 | L5 | [-11.2870,4.0370] | $5.09×10^{-1}$ |
| | L4 | L5 | [-18.2431,-2.0902] | $8.91×10^{-3}$ |

| L2/3 | L4 | L5 |
|---|---|---|
| $4,13.49,9.10×10^{-3}$ | $4,14.66,5.46×10^{-3}$ | $4,3.58,4.67×10^{-1}$ |

Multiple comparison

| Layer | Group 1 | Group 2 | Comparison interval | p-value |
|---|---|---|---|---|

| | | | | |
|---|---|---|---|---|
| L2/3 | A1 | AAF | [-1.4356,30.7054] | $9.42×10^{-2}$ |
| | A1 | DM | [-11.7174,19.2730] | $9.64×10^{-1}$ |
| | A1 | DA | [-0.4674,30.5230] | $6.24×10^{-2}$ |
| | A1 | DP | [-15.7174,15.2730] | $1.00×10^{0}$ |
| | AAF | DM | [-27.3612,5.6469] | $3.77×10^{-1}$ |
| | AAF | DA | [-16.1112,16.8969] | $1.00×10^{0}$ |
| | AAF | DP | [-31.3612,1.6469] | $1.01×10^{-1}$ |
| | DM | DA | [-4.6945,27.1945] | $3.04×10^{-1}$ |
| | DM | DP | [-19.9445,11.9445] | $9.60×10^{-1}$ |
| | DA | DP | [-31.1945,0.6945] | $6.87×10^{-2}$ |
| L4 | A1 | AAF | [-14.1699,17.1699] | $9.99×10^{-1}$ |
| | A1 | DM | [-13.7362,13.9029] | $1.00×10^{0}$ |
| | A1 | DA | [1.2638,28.9029] | $2.43×10^{-2}$ |
| | A1 | DP | [-15.9194,9.6694] | $9.64×10^{-1}$ |
| | AAF | DM | [-17.9342,15.1008] | $9.99×10^{-1}$ |
| | AAF | DA | [-2.9342,30.1008] | $1.64×10^{-1}$ |
| | AAF | DP | [-20.2949,11.0449] | $9.29×10^{-1}$ |
| | DM | DA | [0.2263,29.7737] | $4.45×10^{-2}$ |
| | DM | DP | [-17.0279,10.6112] | $9.70×10^{-1}$ |
| | DA | DP | [-32.0279,-4.3888] | $3.00×10^{-3}$ |

**I. The average outcome decoding performance during sound presentation (0~1 (s))**

| A1 | AAF | DM | DA | DP |
|---|---|---|---|---|
| $2,0.01,9.97×10^{-1}$ | $2,0.50,7.79×10^{-1}$ | $2,0.74,6.92×10^{-1}$ | $2,2.24,3.27×10^{-1}$ | $2,0.17,9.19×10^{-1}$ |

| L2/3 | L4 | L5 |
|---|---|---|
| $4,4.28,3.69×10^{-1}$ | $4,2.65,6.18×10^{-1}$ | $4,2.22,6.96×10^{-1}$ |

**J. The average outcome decoding performance after sound presentation (1~2 (s))**

| A1 | AAF | DM | DA | DP |
|---|---|---|---|---|
| $2,1.05,5.93×10^{-1}$ | $2,0.71,7.00×10^{-1}$ | $2,0.22,8.97×10^{-1}$ | $2,0.49,7.82×10^{-1}$ | $2,0.25,8.81×10^{-1}$ |

| L2/3 | L4 | L5 |
|---|---|---|
| $4,1.54,8.19×10^{-1}$ | $4,0.64,9.59×10^{-1}$ | $4,0.11,9.99×10^{-1}$ |

**K. The arrival time of different types of information compared in different ACtx subregions**

| A1 | AAF | DM | DA | DP |
|---|---|---|---|---|
| $2,7.00,3.02×10^{-2}$ | $2,6.00,4.98×10^{-2}$ | $2,7.60,2.24×10^{-2}$ | $2,7.71,2.11×10^{-2}$ | $2,10.00,6.74×10^{-3}$ |

Multiple comparison

| Subregion | Group 1 | Group 2 | Comparison interval | p-value |
|---|---|---|---|---|
| A1 | Sensory | Motor | [-2.3531,0.3531] | $1.93×10^{-1}$ |
| | Sensory | Outcome | [-2.8531,-0.1469] | $2.54×10^{-2}$ |
| | Motor | Outcome | [-1.8531,0.8531] | $6.62×10^{-1}$ |
| AAF | Sensory | Motor | [-2.9136,0.9136] | $4.38×10^{-1}$ |
| | Sensory | Outcome | [-3.9136,-0.0864] | $3.80×10^{-2}$ |
| | Motor | Outcome | [-2.9136,0.9136] | $4.38×10^{-1}$ |
| DM | Sensory | Motor | [-3.0823,-0.1177] | $3.07×10^{-2}$ |
| | Sensory | Outcome | [-2.8823,0.0823] | $6.89×10^{-2}$ |
| | Motor | Outcome | [-1.2823,1.6823] | $9.46×10^{-1}$ |
| DA | Sensory | Motor | [-2.5385,-0.0330] | $4.27×10^{-2}$ |
| | Sensory | Outcome | [-2.5385,-0.0330] | $4.27×10^{-2}$ |
| | Motor | Outcome | [-1.2528,1.2528] | $1.00×10^{0}$ |
| DP | Sensory | Motor | [-2.4823,0.4823] | $2.54×10^{-1}$ |

| | | | | |
|---|---|---|---|---|
| | Sensory | Outcome | [-3.4823,-0.5177] | $4.46×10^{-3}$ |
| | Motor | Outcome | [-2.4823,0.4823] | $2.54×10^{-1}$ |

**L. Comparison of the arrival time in different ACtx subregions for each type of information**

| Sensory | Motor | Outcome |
|---|---|---|
| 4,3.27,$5.14×10^{-1}$ | 4,2.25,$6.89×10^{-1}$ | 4,1.67,$7.96×10^{-1}$ |

**M. Comparison of the arrival time between left- and right-motor information in each hemisphere and subregion**

| | | | | | |
|---|---|---|---|---|---|
| Left hemisphere | A1 | AAF | DM | DA | DP |
| | 1,0.00,$1.00×10^{0}$ | 1,0.20,$6.55×10^{-1}$ | 1,2.25,$1.34×10^{-1}$ | 1,1.67,$1.97×10^{-1}$ | 1,0.08,$7.82×10^{-1}$ |
| Right hemisphere | A1 | AAF | DM | DA | DP |
| | 1,0.00,$1.00×10^{0}$ | 1,0.00,$1.00×10^{0}$ | 1,0.33,$5.64×10^{-1}$ | 1,1.00,$3.17×10^{-1}$ | 1,0.00,$1.00×10^{0}$ |

**N. The arrival time of left- or right-motor information compared across subregions in different hemispheres**

| Left hemisphere | | Right hemisphere | |
|---|---|---|---|
| Left-motor | Right-motor | Left-motor | Right-motor |
| 5,7.81,$1.67×10^{-1}$ | 5,6.23,$2.85×10^{-1}$ | 4,1.99,$7.38×10^{-1}$ | 4,2.10,$7.18×10^{-1}$ |

**O. The common noise source index for left-motor (LN) or right-motor (RN) neurons in different hemispheres**

| | | | | | | |
|---|---|---|---|---|---|---|
| Left hemisphere | LN | A1 | AAF | DM | DA | DP |
| | | 2,0.02,$9.89×10^{-1}$ | 2,2.15,$3.41×10^{-1}$ | 2,2.11,$3.49×10^{-1}$ | 2,3.25,$1.97×10^{-1}$ | 2,7.27,$2.64×10^{-2}$ |
| | | Multiple comparison | | | | |
| | | Subregion | Group 1 | Group 2 | Comparison interval | p-value |
| | | DP | L2/3 | L4 | [-12.3086,8.8443] | $9.22×10^{-1}$ |
| | | | L2/3 | L5 | [-22.2324,0.3363] | $5.95×10^{-2}$ |
| | | | L4 | L5 | [-18.3573,-0.0746] | $4.76×10^{-2}$ |
| | | L2/3 | | L4 | | L5 |
| | | 5,2.06,$8.40×10^{-1}$ | | 5,8.76,$1.19×10^{-1}$ | | 5,7.77,$1.70×10^{-1}$ |
| | RN | A1 | AAF | DM | DA | DP |
| | | 2,4.03,$1.34×10^{-1}$ | 2,1.26,$5.32×10^{-1}$ | 2,6.38,$4.11×10^{-2}$ | 2,0.56,$7.55×10^{-1}$ | 2,0.26,$8.78×10^{-1}$ |
| | | Multiple comparison | | | | |
| | | Subregion | Group 1 | Group 2 | Comparison interval | p-value |
| | | DM | L2/3 | L4 | [-16.0519,8.7630] | $7.70×10^{-1}$ |
| | | | L2/3 | L5 | [-24.6074,0.2074] | $5.52×10^{-2}$ |
| | | | L4 | L5 | [-19.0418,1.9306] | $1.35×10^{-1}$ |
| | | L2/3 | | L4 | | L5 |
| | | 5,3.40,$6.38×10^{-1}$ | | 5,9.26,$9.93×10^{-2}$ | | 5,2.91,$7.14×10^{-1}$ |
| Right hemisphere | LN | A1 | AAF | DM | DA | DP |
| | | 2,1.81,$4.05×10^{-1}$ | 2,0.54,$7.65×10^{-1}$ | 2,0.67,$7.16×10^{-1}$ | 2,0.39,$8.24×10^{-1}$ | 2,2.34,$3.11×10^{-1}$ |
| | | L2/3 | | L4 | | L5 |
| | | 4,1.78,$7.75×10^{-1}$ | | 4,0.84,$9.33×10^{-1}$ | | 4,1.96,$7.44×10^{-1}$ |
| | RN | A1 | AAF | DM | DA | DP |
| | | 2,0.20,$9.05×10^{-1}$ | 2,0.15,$9.29×10^{-1}$ | 2,0.11,$9.48×10^{-1}$ | 2,1.30,$5.22×10^{-1}$ | 2,2.13,$3.45×10^{-1}$ |
| | | L2/3 | | L4 | | L5 |
| | | 4,1.63,$8.03×10^{-1}$ | | 4,6.61,$1.58×10^{-1}$ | | 4,2.94,$5.68×10^{-1}$ |

**Table S2. The comparisons of different response properties and correlation involving the right hemisphere and hemispheric differences, related to Fig. S3.** We used the Kruskal-Wallis to test the significance of the layer factor in each subregion, and the significance of the subregion factor in each layer, for the fraction of each type of neurons (**A-D**), the mismatched-matched facilitation bias (**F**), the decoding performance (model’s AUC) for sensory (**G-H**) or outcome (**I-J**) information during each trial stage, and the common noise source index in the left or right hemisphere for left- or right-motor neurons (**O**), and to test the significance of the signal type factor in each subregion (**L, N**), and used the Friedman to test the significance of the signal type factor in each subregion and hemisphere (**K, M**), and present as: (df, $\chi^2$, p). For the factor that showed significance ($p < 0.05$, marked in red), we further present the multiple comparison results for each pair of groups within that factor and show the comparison interval ([lower, upper]) and p-value in separate columns. We used the Wilcoxon signed-rank to test the facilitation bias between left- and right-motor neurons in each hemisphere (**E**), and present as: (N, $W_s$, p). A1, primary ACtx; AAF, anterior auditory field; DM, dorsal medial auditory field; DA, dorsal anterior auditory field; DP, dorsal posterior auditory field.

**A. The average sensory decoding performance during sound presentation (0~1 (s))**

| A1 | A2 | AAF | DM | DA | DP |
| --- | --- | --- | --- | --- | --- |
| $2,1.19,5.50×10^{-1}$ | $2,3.19,2.03×10^{-1}$ | $2,0.43,8.05×10^{-1}$ | $2,1.14,5.65×10^{-1}$ | $2,4.89,8.68×10^{-2}$ | $2,0.46,7.93×10^{-1}$ |

| L2/3 | L4 | L5 |
| --- | --- | --- |
| $5,8.14,1.49×10^{-1}$ | $5,7.37,1.95×10^{-1}$ | $5,11.26,4.65×10^{-2}$ |

Multiple comparison

| Layer | Group 1 | Group 2 | Comparison interval | p-value |
| --- | --- | --- | --- | --- |
| L5 | A1 | A2 | [-24.8958,38.5958] | $9.90×10^{-1}$ |
| | A1 | AAF | [-24.0879,21.4629] | $1.00×10^{0}$ |
| | A1 | DM | [-20.1987,24.2543] | $1.00×10^{0}$ |
| | A1 | DA | [-2.4932,50.1043] | $1.02×10^{-1}$ |
| | A1 | DP | [-11.8479,36.8479] | $6.88×10^{-1}$ |
| | A2 | AAF | [-38.7189,22.3939] | $9.74×10^{-1}$ |
| | A2 | DM | [-34.9717,25.3272] | $9.98×10^{-1}$ |
| | A2 | DA | [-16.3100,50.2211] | $6.95×10^{-1}$ |
| | A2 | DP | [-26.0958,37.3958] | $9.96×10^{-1}$ |
| | AAF | DM | [-17.1515,23.8321] | $9.97×10^{-1}$ |
| | AAF | DA | [0.2681,49.9680] | $4.58×10^{-2}$ |
| | AAF | DP | [-8.9629,36.5879] | $5.13×10^{-1}$ |
| | DM | DA | [-2.5701,46.1257] | $1.10×10^{-1}$ |
| | DM | DP | [-11.7543,32.6987] | $7.61×10^{-1}$ |
| | DA | DP | [-37.6043,14.9932] | $8.25×10^{-1}$ |

**B. The average sensory decoding performance after sound presentation (1~2 (s))**

| A1 | A2 | AAF | DM | DA | DP |
| --- | --- | --- | --- | --- | --- |
| $2,6.79,3.35×10^{-2}$ | $2,3.40,1.83×10^{-1}$ | $2,1.00,6.05×10^{-1}$ | $2,3.66,1.60×10^{-1}$ | $2,4.70,9.56×10^{-2}$ | $2,2.88,2.37×10^{-1}$ |

Multiple comparison

| Subregion | Group 1 | Group 2 | Comparison interval | p-value |
| --- | --- | --- | --- | --- |
| A1 | L2/3 | L4 | [-16.5206,3.0762] | $2.42×10^{-1}$ |
| | L2/3 | L5 | [-19.6289,-1.0377] | $2.49×10^{-2}$ |
| | L4 | L5 | [-11.8091,4.5868] | $5.56×10^{-1}$ |

| L2/3 | L4 | L5 |
| --- | --- | --- |
| $5,7.40,1.92×10^{-1}$ | $5,4.53,4.77×10^{-1}$ | $5,16.77,4.95×10^{-3}$ |

Multiple comparison

| Layer | Group 1 | Group 2 | Comparison interval | p-value |
| --- | --- | --- | --- | --- |
| L5 | A1 | A2 | [-25.4315,38.0315] | $9.93×10^{-1}$ |
| | A1 | AAF | [-7.5151,38.0151] | $3.96×10^{-1}$ |
| | A1 | DM | [-20.3831,24.0498] | $1.00×10^{0}$ |
| | A1 | DA | [5.2131,57.7869] | $8.38×10^{-3}$ |
| | A1 | DP | [-19.6703,29.0036] | $9.94×10^{-1}$ |
| | A2 | AAF | [-21.5926,39.4926] | $9.61×10^{-1}$ |
| | A2 | DM | [-34.6026,25.6692] | $9.98×10^{-1}$ |
| | A2 | DA | [-8.0506,58.4506] | $2.57×10^{-1}$ |
| | A2 | DP | [-33.3648,30.0981] | $1.00×10^{0}$ |
| | AAF | DM | [-33.8992,7.0659] | $4.23×10^{-1}$ |
| | AAF | DA | [-8.5888,41.0888] | $4.24×10^{-1}$ |
| | AAF | DP | [-33.3484,12.1818] | $7.71×10^{-1}$ |
| | DM | DA | [5.3297,54.0036] | $6.81×10^{-3}$ |
| | DM | DP | [-19.3831,25.0498] | $9.99×10^{-1}$ |
| | DA | DP | [-53.1202,-0.5464] | $4.22×10^{-2}$ |

| **C. The average outcome decoding performance during sound presentation (0~1 (s))** | | | | | |
|---|---|---|---|---|---|
| A1 | A2 | AAF | DM | DA | DP |
| $2,0.58,7.47×10^{-1}$ | $2,0.75,6.86×10^{-1}$ | $2,7.05,2.94×10^{-2}$ | $2,2.29,3.19×10^{-1}$ | $2,1.45,4.85×10^{-1}$ | $2,2.19,3.35×10^{-1}$ |
| Multiple comparison | | | | | |
| Subregion | Group 1 | Group 2 | Comparison interval | | p-value |
| AAF | L2/3 | L4 | [-1.2965,18.7965] | | $1.02×10^{-1}$ |
| | L2/3 | L5 | [0.5831,17.3015] | | $3.26×10^{-2}$ |
| | L4 | L5 | [-8.9889,9.3736] | | $9.99×10^{-1}$ |
| L2/3 | | L4 | | L5 | |
| $5,8.00,1.56×10^{-1}$ | | $5,3.00,7.00×10^{-1}$ | | $5,6.65,2.48×10^{-1}$ | |
| **D. The average outcome decoding performance after sound presentation (1~2 (s))** | | | | | |
| A1 | A2 | AAF | DM | DA | DP |
| $2,0.12,9.44×10^{-1}$ | $2,2.36,3.07×10^{-1}$ | $2,0.49,7.81×10^{-1}$ | $2,0.18,9.16×10^{-1}$ | $2,1.18,5.55×10^{-1}$ | $2,0.05,9.77×10^{-1}$ |
| L2/3 | | L4 | | L5 | |
| $5,0.99,9.64×10^{-1}$ | | $5,0.44,9.94×10^{-1}$ | | $5,6.17,2.90×10^{-1}$ | |

**Table S3. The comparisons of the decoding performance (model’s AUC) for sensory (A, B) or outcome (C, D) information during different trial stages in different ACtx subregions and layers, related to Fig. 1 and Fig. S2.** We used the Kruskal-Wallis to test the significance of the layer factor in each subregion, and the significance of the subregion factor in each layer, and present as: (df, $\chi^2$, p). For the factor that showed significance ($p < 0.05$, marked in red), we further present the multiple comparison results for each pair of groups within that factor and show the comparison interval ([lower, upper]) and p-value in separate columns. A1, primary ACtx; A2, secondary ACtx; AAF, anterior auditory field; DM, dorsal medial auditory field; DA, dorsal anterior auditory field; DP, dorsal posterior auditory field.

**A. The arrival time of different types of information compared in different ACtx subregions**

| A1 | A2 | AAF | DM | DA | DP |
|---|---|---|---|---|---|
| $2,4.50,1.05×10^{-1}$ | $2,10.36,5.62×10^{-3}$ | $2,27.91,8.70×10^{-7}$ | $2,15.65,4.00×10^{-4}$ | $2,12.13,2.32×10^{-3}$ | $2,13.00,1.50×10^{-3}$ |

Multiple comparison

| Subregion | Group 1 | Group 2 | Comparison interval | p-value |
|---|---|---|---|---|
| A2 | Sensory | Motor | [-1.5448,0.4539] | $4.07×10^{-1}$ |
| | Sensory | Outcome | [-2.3630,-0.3643] | $3.95×10^{-3}$ |
| | Motor | Outcome | [-1.8175,0.1812] | $1.33×10^{-1}$ |
| AAF | Sensory | Motor | [-1.4339,-0.0206] | $4.20×10^{-2}$ |
| | Sensory | Outcome | [-2.2976,-0.8843] | $3.94×10^{-7}$ |
| | Motor | Outcome | [-1.5703,-0.1570] | $1.16×10^{-2}$ |
| DM | Sensory | Motor | [-1.8039,-0.1961] | $9.94×10^{-3}$ |
| | Sensory | Outcome | [-2.0980,-0.4902] | $4.74×10^{-4}$ |
| | Motor | Outcome | [-1.0980,0.5098] | $6.67×10^{-1}$ |
| DA | Sensory | Motor | [-1.5891,0.1225] | $1.10×10^{-1}$ |
| | Sensory | Outcome | [-2.1225,-0.4109] | $1.52×10^{-3}$ |
| | Motor | Outcome | [-1.3891,0.3225] | $3.10×10^{-1}$ |
| DP | Sensory | Motor | [-1.6715,0.1001] | $9.42×10^{-2}$ |
| | Sensory | Outcome | [-2.2430,-0.4713] | $9.62×10^{-4}$ |
| | Motor | Outcome | [-1.4573,0.3144] | $2.85×10^{-1}$ |

**B. The regression across depth for different types of information in different ACtx subregions**

| Subregion\Type | Sensory | Motor | Outcome |
|---|---|---|---|
| A1 | $0.379,1,10,6.11,3.30×10^{-2}$ | $0.150,1,10,1.76,2.14×10^{-1}$ | $0.035,1,10,0.36,5.60×10^{-1}$ |
| A2 | $0.033,1,9,0.30,5.95×10^{-1}$ | $0.046,1,9,0.44,5.25×10^{-1}$ | $0.380,1,9,5.51,4.34×10^{-2}$ |
| AAF | $0.002,1,20,0.03,8.54×10^{-1}$ | $0.375,1,20,12.03,2.43×10^{-3}$ | $0.008,1,20,0.15,7.00×10^{-1}$ |
| DM | $0.130,1,15,2.25,1.55×10^{-1}$ | $0.121,1,15,2.06,1.72×10^{-1}$ | $0.017,1,15,0.27,6.13×10^{-1}$ |
| DA | $0.090,1,13,1.28,2.78×10^{-1}$ | $0.047,1,13,0.63,4.40×10^{-1}$ | $0.111,1,13,1.63,2.25×10^{-1}$ |
| DP | $0.031,1,12,0.39,5.45×10^{-1}$ | $0.140,1,12,1.95,1.88×10^{-1}$ | $0.386,1,12,7.55,1.77×10^{-2}$ |

**C. The arrival time of sensory information in different ACtx subregions compared in different layers**

| Sensory: L2/3 | Sensory: L4 | Sensory: L5 |
|---|---|---|
| $5,8.76,1.19×10^{-1}$ | $5,4.86,4.34×10^{-1}$ | $5,12.51,2.85×10^{-2}$ |

Multiple comparison

| Layer | Group 1 | Group 2 | Comparison interval | p-value |
|---|---|---|---|---|
| Sensory: L5 | A1 | A2 | [-29.4366,11.2938] | $8.02×10^{-1}$ |
| | A1 | AAF | [-17.7355,13.6835] | $9.99×10^{-1}$ |
| | A1 | DM | [-33.3966,4.6537] | $2.60×10^{-1}$ |
| | A1 | DA | [-31.5104,3.2247] | $1.86×10^{-1}$ |
| | A1 | DP | [-16.5966,21.4537] | $9.99×10^{-1}$ |
| | A2 | AAF | [-11.9256,26.0165] | $8.98×10^{-1}$ |
| | A2 | DM | [-27.0961,16.4961] | $9.83×10^{-1}$ |
| | A2 | DA | [-25.4366,15.2938] | $9.81×10^{-1}$ |
| | A2 | DP | [-10.2961,33.2961] | $6.62×10^{-1}$ |
| | AAF | DM | [-29.8701,5.1792] | $3.38×10^{-1}$ |
| | AAF | DA | [-27.8264,3.5926] | $2.39×10^{-1}$ |
| | AAF | DP | [-13.0701,21.9792] | $9.79×10^{-1}$ |
| | DM | DA | [-18.7966,19.2537] | $1.00×10^{0}$ |
| | DM | DP | [-3.7495,37.3495] | $1.82×10^{-1}$ |
| | DA | DP | [-2.4537,35.5966] | $1.29×10^{-1}$ |

**D. The arrival time of motor information in different ACtx subregions compared in different layers**

| Motor: L2/3 | Motor: L4 | Motor: L5 |
|---|---|---|
| $5,4.33,5.03×10^{-1}$ | $5,1.09,9.55×10^{-1}$ | $5,12.71,2.62×10^{-2}$ |

Multiple comparison

| Layer | Group 1 | Group 2 | Comparison interval | p-value |
|---|---|---|---|---|
| Motor: L5 | A1 | A2 | [-37.1152,3.6152] | $1.77×10^{-1}$ |
| | A1 | AAF | [-32.3459,-0.9269] | $3.06×10^{-2}$ |
| | A1 | DM | [-39.2252,-1.1748] | $2.99×10^{-2}$ |
| | A1 | DA | [-29.6532,5.0818] | $3.33×10^{-1}$ |
| | A1 | DP | [-33.0252,5.0252] | $2.89×10^{-1}$ |
| | A2 | AAF | [-18.8574,19.0847] | $1.00×10^{0}$ |
| | A2 | DM | [-25.2461,18.3461] | $9.98×10^{-1}$ |
| | A2 | DA | [-15.9009,24.8295] | $9.89×10^{-1}$ |
| | A2 | DP | [-19.0461,24.5461] | $9.99×10^{-1}$ |
| | AAF | DM | [-21.0883,13.9611] | $9.92×10^{-1}$ |
| | AAF | DA | [-11.3589,20.0602] | $9.69×10^{-1}$ |
| | AAF | DP | [-14.8883,20.1611] | $9.98×10^{-1}$ |
| | DM | DA | [-11.1109,26.9394] | $8.44×10^{-1}$ |
| | DM | DP | [-14.3495,26.7495] | $9.56×10^{-1}$ |
| | DA | DP | [-20.7394,17.3109] | $1.00×10^{0}$ |

**E. The arrival time of outcome information in different ACtx subregions compared in different layers**

| Outcome: L2/3 | Outcome: L4 | Outcome: L5 |
|---|---|---|
| $5,3.93,5.59×10^{-1}$ | $5,2.10,8.36×10^{-1}$ | $5,11.94,3.56×10^{-2}$ |

Multiple comparison

| Layer | Group 1 | Group 2 | Comparison interval | p-value |
|---|---|---|---|---|
| Outcome: L5 | A1 | A2 | [-36.6152,4.1152] | $2.05×10^{-1}$ |
| | A1 | AAF | [-22.7095,8.7095] | $8.02×10^{-1}$ |
| | A1 | DM | [-22.0252,16.0252] | $9.98×10^{-1}$ |
| | A1 | DA | [-25.3675,9.3675] | $7.78×10^{-1}$ |
| | A1 | DP | [-38.8252,-0.7748] | $3.57×10^{-2}$ |
| | A2 | AAF | [-9.7210,28.2210] | $7.33×10^{-1}$ |
| | A2 | DM | [-8.5461,35.0461] | $5.10×10^{-1}$ |
| | A2 | DA | [-12.1152,28.6152] | $8.58×10^{-1}$ |
| | A2 | DP | [-25.3461,18.2461] | $9.97×10^{-1}$ |
| | AAF | DM | [-13.5247,21.5247] | $9.87×10^{-1}$ |
| | AAF | DA | [-16.7095,14.7095] | $1.00×10^{0}$ |
| | AAF | DP | [-30.3247,4.7247] | $2.97×10^{-1}$ |
| | DM | DA | [-24.0252,14.0252] | $9.76×10^{-1}$ |
| | DM | DP | [-37.3495,3.7495] | $1.82×10^{-1}$ |
| | DA | DP | [-30.8252,7.2252] | $4.87×10^{-1}$ |

**Table S4. The comparisons of the arrival time of different types of information in different ACtx subregions and layers, related to Fig. 2.** We used the Friedman to test the significance of the information type factor in each subregion (**A**), and the Kruskal-Wallis to test the significance of the subregion factor for each type of information (**C-E**), and present as: (df, $\chi^2$, p). For the factor that showed significance ($p < 0.05$, marked in red), we further present the multiple comparison results for each pair of groups within that factor and show the comparison interval ([lower, upper]) and p-value in separate columns. We used linear regression to test the effect of depth on arrival time for each type of information and in each subregion (**B**), and present as: ($R^2$, df1, df2, F, p). A1, primary ACtx; A2, secondary ACtx; AAF, anterior auditory field; DM, dorsal medial auditory field; DA, dorsal anterior auditory field; DP, dorsal posterior auditory field.

| **A. The average noise correlation** | | | | | |
|---|---|---|---|---|---|
| A1 | A2 | AAF | DM | DA | DP |
| $2,1.30,5.22×10^{-1}$ | $2,2.08,3.53×10^{-1}$ | $2,5.65,5.94×10^{-2}$ | $2,1.20,5.48×10^{-1}$ | $2,1.63,4.44×10^{-1}$ | $2,1.27,5.29×10^{-1}$ |
| L2/3 | | L4 | | L5 | |
| $5,8.86,1.15×10^{-1}$ | | $5,5.42,3.66×10^{-1}$ | | $5,6.89,2.29×10^{-1}$ | |
| **B. The common noise source index compared across different ACtx subregions, layers and neuron types** | | | | | |
| D1 = subregion | | D2 = layer | | D3 = neuron type | |
| $5,3.16,8.00×10^{-3}$ | | $2,2.18,1.14×10^{-1}$ | | $2,219.21,4.24×10^{-70}$ | |
| Multiple comparison | | | | | |
| Dimension | Group 1 | Group 2 | Comparison interval | | p-value |
| D3 | Sensory | Motor | [-0.0631,-0.0497] | | $p < 10^{-10}$ |
| | Sensory | Outcome | [-0.0173,-0.0039] | | $6.43×10^{-4}$ |
| | Motor | Outcome | [0.0391,0.0526] | | $p < 10^{-10}$ |
| **C. The common noise source index for sensory neurons** | | | | | |
| A1 | A2 | AAF | DM | DA | DP |
| $2,3.83,1.48×10^{-1}$ | $2,4.69,9.57×10^{-2}$ | $2,0.91,6.34×10^{-1}$ | $2,0.27,8.72×10^{-1}$ | $2,3.39,1.84×10^{-1}$ | $2,2.84,2.42×10^{-1}$ |
| L2/3 | | L4 | | L5 | |
| $5,10.38,6.51×10^{-2}$ | | $5,9.87,7.91×10^{-2}$ | | $5,4.99,4.17×10^{-1}$ | |
| **D. The common noise source index for motor neurons** | | | | | |
| A1 | A2 | AAF | DM | DA | DP |
| $2,0.95,6.21×10^{-1}$ | $2,1.13,5.70×10^{-1}$ | $2,3.03,2.20×10^{-1}$ | $2,3.12,2.10×10^{-1}$ | $2,2.09,3.52×10^{-1}$ | $2,4.75,9.31×10^{-2}$ |
| L2/3 | | L4 | | L5 | |
| $5,5.63,3.44×10^{-1}$ | | $5,14.11,1.49×10^{-2}$ | | $5,2.58,7.65×10^{-1}$ | |
| Multiple comparison | | | | | |
| Layer | Group 1 | Group 2 | Comparison interval | | p-value |
| L4 | A1 | A2 | [-39.3545,20.9100] | | $9.53×10^{-1}$ |
| | A1 | AAF | [-14.8400,39.0622] | | $7.96×10^{-1}$ |
| | A1 | DM | [-9.1181,37.5626] | | $5.07×10^{-1}$ |
| | A1 | DA | [-35.0706,16.3231] | | $9.05×10^{-1}$ |
| | A1 | DP | [-21.8772,25.7661] | | $1.00×10^{0}$ |
| | A2 | AAF | [-8.7989,51.4656] | | $3.32×10^{-1}$ |
| | A2 | DM | [-3.5067,50.3956] | | $1.30×10^{-1}$ |
| | A2 | DA | [-29.1674,28.8643] | | $1.00×10^{0}$ |
| | A2 | DP | [-16.2023,38.5356] | | $8.55×10^{-1}$ |
| | AAF | DM | [-21.2292,25.4515] | | $1.00×10^{0}$ |
| | AAF | DA | [-47.1817,4.2120] | | $1.62×10^{-1}$ |
| | AAF | DP | [-33.9883,13.6550] | | $8.29×10^{-1}$ |
| | DM | DA | [-45.4761,-1.7159] | | $2.58×10^{-2}$ |
| | DM | DP | [-31.9216,7.3661] | | $4.78×10^{-1}$ |
| | DA | DP | [-11.0746,33.7110] | | $7.02×10^{-1}$ |
| **E. The common noise source index for outcome neurons** | | | | | |
| A1 | A2 | AAF | DM | DA | DP |
| $2,2.18,3.36×10^{-1}$ | $2,0.06,9.70×10^{-1}$ | $2,0.24,8.87×10^{-1}$ | $2,6.70,3.51×10^{-2}$ | $2,0.48,7.85×10^{-1}$ | $2,6.08,4.79×10^{-2}$ |
| Multiple comparison | | | | | |
| Subregion | Group 1 | Group 2 | Comparison interval | | p-value |
| DM | L2/3 | L4 | [-6.9047,16.5714] | | $5.99×10^{-1}$ |
| | L2/3 | L5 | [-18.3896,5.8563] | | $4.46×10^{-1}$ |
| | L4 | L5 | [-21.1518,-1.0482] | | $2.61×10^{-2}$ |

| | | | | | |
|---|---|---|---|---|---|
| DP | L2/3 | L4 | [-16.9902,4.7759] | | $3.87\times10^{-1}$ |
| | L2/3 | L5 | [-23.2789,-0.4354] | | $3.97\times10^{-2}$ |
| | L4 | L5 | [-14.9212,3.4212] | | $3.06\times10^{-1}$ |
| L2/3 | | L4 | | L5 | |
| $5,2.76,7.37\times10^{-1}$ | | $5,9.80,8.10\times10^{-2}$ | | $5,5.50,3.58\times10^{-1}$ | |

**Table S5. The comparisons of the average noise correlation (A) and the common noise source index (B-E) in different ACtx subregions and layers, related to Fig. 3.** We used the Kruskal-Wallis to test the significance of the layer factor in each subregion, and the significance of the subregion factor in each layer (**A, C-E**), and present as: (df, $\chi^2$, p). For the factor that showed significance ($p < 0.05$, marked in red), we further present the multiple comparison results for each pair of groups within that factor and show the comparison interval ([lower, upper]) and p-value in separate columns. We also modeled different subregions (D1), layers (D2), and neuron types (D3) using 3-way ANOVA to test the significance of the neuron type factor in the common noise source index (**B**), and showed the post-hoc multiple comparison results for D3. A1, primary ACtx; A2, secondary ACtx; AAF, anterior auditory field; DM, dorsal medial auditory field; DA, dorsal anterior auditory field; DP, dorsal posterior auditory field.

| **A. The fraction of different types of neurons** | | | |
|---|---|---|---|
| SN | LN | RN | ON |
| $4,18.41,1.03×10^{-3}$ | $4,7.33,1.19×10^{-1}$ | $4,6.70,1.53×10^{-1}$ | $4,12.18,1.61×10^{-2}$ |

| Multiple comparison | | | | |
|---|---|---|---|---|
| Neuron Type | Group 1 | Group 2 | Comparison interval | p-value |
| SN | A1 | AAF | [-16.3156,25.4775] | $9.75×10^{-1}$ |
| | A1 | DM | [-14.1989,31.7418] | $8.36×10^{-1}$ |
| | A1 | DA | [13.0082,72.7251] | $8.55×10^{-4}$ |
| | A1 | DP | [-4.4068,36.9886] | $2.00×10^{-1}$ |
| | AAF | DM | [-17.1370,25.5179] | $9.84×10^{-1}$ |
| | AAF | DA | [9.6719,66.8995] | $2.44×10^{-3}$ |
| | AAF | DP | [-7.1479,30.5678] | $4.38×10^{-1}$ |
| | DM | DA | [3.9337,64.2568] | $1.75×10^{-2}$ |
| | DM | DP | [-13.6132,28.6522] | $8.68×10^{-1}$ |
| | DA | DP | [-55.0447,1.8931] | $8.07×10^{-2}$ |
| ON | A1 | AAF | [0.3034,42.0966] | $4.48×10^{-2}$ |
| | A1 | DM | [-5.1275,40.8132] | $2.12×10^{-1}$ |
| | A1 | DA | [-8.8251,50.8918] | $3.06×10^{-1}$ |
| | A1 | DP | [-16.5432,24.8523] | $9.82×10^{-1}$ |
| | AAF | DM | [-24.6846,17.9703] | $9.93×10^{-1}$ |
| | AAF | DA | [-28.7804,28.4471] | $1.00×10^{0}$ |
| | AAF | DP | [-35.9033,1.8124] | $9.85×10^{-2}$ |
| | DM | DA | [-26.9711,33.3521] | $9.98×10^{-1}$ |
| | DM | DP | [-34.8210,7.4444] | $3.93×10^{-1}$ |
| | DA | DP | [-45.3477,11.5901] | $4.86×10^{-1}$ |
| **B. The mismatched-matched facilitation bias** | | | | $4,5.17,2.70×10^{-1}$ |

| **C. The average decoding performance** | | | |
|---|---|---|---|
| Sensory: 0~1 (s) | Sensory: 1~2 (s) | Outcome: 0~1 (s) | Outcome: 1~2 (s) |
| $4,9.57,4.84×10^{-2}$ | $4,12.24,1.57×10^{-2}$ | $4,4.16,3.85×10^{-1}$ | $4,1.35,8.52×10^{-1}$ |

| Multiple comparison | | | | |
|---|---|---|---|---|
| Type: Window | Group 1 | Group 2 | Comparison interval | p-value |
| Sensory: 0~1 (s) | A1 | AAF | [-20.8966,20.8966] | $1.00×10^{0}$ |
| | A1 | DM | [-22.6847,23.2561] | $1.00×10^{0}$ |
| | A1 | DA | [-0.5251,59.1918] | $5.70×10^{-2}$ |
| | A1 | DP | [-12.9250,28.4704] | $8.44×10^{-1}$ |
| | AAF | DM | [-21.0417,21.6132] | $1.00×10^{0}$ |
| | AAF | DA | [0.7196,57.9471] | $4.13×10^{-2}$ |
| | AAF | DP | [-11.0851,26.6306] | $7.94×10^{-1}$ |
| | DM | DA | [-1.1140,59.2092] | $6.55×10^{-2}$ |
| | DM | DP | [-13.6457,28.6197] | $8.70×10^{-1}$ |
| | DA | DP | [-50.0295,6.9083] | $2.35×10^{-1}$ |
| Sensory: 1~2 (s) | A1 | AAF | [-14.5729,27.2110] | $9.23×10^{-1}$ |
| | A1 | DM | [-28.8962,17.0343] | $9.56×10^{-1}$ |
| | A1 | DA | [-0.9852,58.7185] | $6.37×10^{-2}$ |
| | A1 | DP | [-9.4325,31.9537] | $5.73×10^{-1}$ |
| | AAF | DM | [-33.5727,9.0727] | $5.19×10^{-1}$ |
| | AAF | DA | [-6.0598,51.1551] | $1.99×10^{-1}$ |
| | AAF | DP | [-13.9121,23.7952] | $9.53×10^{-1}$ |

| | | | | |
|---|---|---|---|---|
| | DM | DA | [4.6427,64.9525] | $1.42×10^{-2}$ |
| | DM | DP | [-3.9364,38.3196] | $1.72×10^{-1}$ |
| | DA | DP | [-46.0687,10.8565] | $4.42×10^{-1}$ |

**D. The arrival time of different types of information compared in different ACtx subregions**

| A1 | AAF | DM | DA | DP |
|---|---|---|---|---|
| $2,12.93,1.55×10^{-3}$ | $2,14.53,6.98×10^{-4}$ | $2,18.73,8.58×10^{-5}$ | $2,4.33,1.15×10^{-1}$ | $2,7.18,2.76×10^{-2}$ |

Multiple comparison

| Subregion | Group 1 | Group 2 | Comparison interval | p-value |
|---|---|---|---|---|
| A1 | Sensory | Motor | [-1.1891,0.5225] | $6.32×10^{-1}$ |
| | Sensory | Outcome | [-2.1225,-0.4109] | $1.52×10^{-3}$ |
| | Motor | Outcome | [-1.7891,-0.0775] | $2.85×10^{-2}$ |
| AAF | Sensory | Motor | [-0.9891,0.7225] | $9.29×10^{-1}$ |
| | Sensory | Outcome | [-2.1225,-0.4109] | $1.52×10^{-3}$ |
| | Motor | Outcome | [-1.9891,-0.2775] | $5.43×10^{-3}$ |
| DM | Sensory | Motor | [-2.1812,-0.1825] | $1.54×10^{-2}$ |
| | Sensory | Outcome | [-2.8175,-0.8188] | $5.96×10^{-5}$ |
| | Motor | Outcome | [-1.6357,0.3630] | $2.95×10^{-1}$ |
| DP | Sensory | Motor | [-0.7451,0.8627] | $9.84×10^{-1}$ |
| | Sensory | Outcome | [-1.5686,0.0392] | $6.63×10^{-2}$ |
| | Motor | Outcome | [-1.6274,-0.0196] | $4.32×10^{-2}$ |

| Sensory | Motor | Outcome |
|---|---|---|
| $4,6.38,1.99×10^{-1}$ | $4,7.20,2.02×10^{-1}$ | $4,2.44,1.88×10^{-1}$ |

| **E. The average noise correlation** | $4,14.59,5.63×10^{-3}$ |
|---|---|

Multiple comparison

| Group 1 | Group 2 | Comparison interval | p-value | Group 1 | Group 2 | Comparison interval | p-value |
|---|---|---|---|---|---|---|---|
| A1 | AAF | [-36.1537,5.6394] | $2.70×10^{-1}$ | AAF | DA | [-24.4233,32.8043] | $9.95×10^{-1}$ |
| A1 | DM | [-41.8704,4.0704] | $1.63×10^{-1}$ | AAF | DP | [1.5448,39.2604] | $2.63×10^{-2}$ |
| A1 | DA | [-40.9251,18.7918] | $8.50×10^{-1}$ | DM | DA | [-22.3282,37.9949] | $9.55×10^{-1}$ |
| A1 | DP | [-15.5523,25.8432] | $9.61×10^{-1}$ | DM | DP | [2.9128,45.1781] | $1.64×10^{-2}$ |
| AAF | DM | [-24.9703,17.6846] | $9.90×10^{-1}$ | DA | DP | [-12.2568,44.6810] | $5.28×10^{-1}$ |

**F. The common noise source index compared across different ACtx subregions and neuron types**

| D1 = subregion | D2 = neuron type |
|---|---|
| $4,5.20,4.99×10^{-4}$ | $2,36.06,2.52×10^{-14}$ |

Multiple comparison

| Dimension | Group 1 | Group 2 | Comparison interval | p-value |
|---|---|---|---|---|
| D2 | Sensory | Motor | [-0.0660,-0.0351] | $3.80×10^{-14}$ |
| | Sensory | Outcome | [-0.0201,0.0108] | $7.58×10^{-1}$ |
| | Motor | Outcome | [0.0305,0.0613] | $8.69×10^{-12}$ |

**Table S6. The comparisons of different response properties and correlation of Cux2+ neurons, related to Fig. 4.** We used the Kruskal-Wallis to test the significance of the subregion factor in the fraction of each type of neurons (**A**), the mismatched-matched facilitation bias (**B**), the decoding performance (model’s AUC) for sensory or outcome information during each trial stage (**C**), the arrival time of each type of information (**D**), and the average noise correlation (**E**), and used the Friedman to test the significance of the information type factor in each subregion (**D**), and present as: (df, $\chi^2$, p). For the factor that showed significance ($p < 0.05$, marked in red), we further present the multiple comparison results for each pair of groups within that factor and show the comparison interval ([lower, upper]) and p-value in separate columns. We also modeled different subregions (D1), and neuron types (D2) using 2-way ANOVA to test the significance of the neuron type factor in the common noise source index (**F**), and showed the post-hoc multiple comparison results for D2. A1, primary

ACtx; AAF, anterior auditory field; DM, dorsal medial auditory field; DA, dorsal anterior auditory field; DP, dorsal posterior auditory field.

**A. The difference between the enrichment of tdT+ and tdT- neurons for different types of neurons**

| L2/3 | | | | | | | | | |
|---|---|---|---|---|---|---|---|---|---|
| *L* | $3.62×10^{-1}$ | *R* | $2.56×10^{-4}$ | S | $1.86×10^{-4}$ | L+ | $1.52×10^{-1}$ | L- | $2.67×10^{-3}$ |
| R+ | $6.57×10^{-1}$ | R- | $6.39×10^{-1}$ | L | $1.52×10^{-3}$ | R | $5.10×10^{-1}$ | Mt | $4.47×10^{-3}$ |
| O+ | $1.17×10^{-1}$ | O- | $7.75×10^{-1}$ | O | $2.39×10^{-1}$ | *L*L- | $4.51×10^{-1}$ | *L*L+ | $5.11×10^{-1}$ |
| *L*R- | $1.00×10^{0}$ | *L*R+ | $8.80×10^{-1}$ | *R*L- | $7.24×10^{-6}$ | *R*L+ | $2.93×10^{-1}$ | *R*R- | $1.77×10^{-1}$ |
| *R*R+ | $5.27×10^{-1}$ | M+ | $3.62×10^{-1}$ | M- | $1.39×10^{-1}$ | M | $9.05×10^{-2}$ | m+ | $4.88×10^{-1}$ |
| m- | $1.82×10^{-5}$ | m | $1.55×10^{-2}$ | *L*O- | $2.58×10^{-1}$ | *L*O+ | $5.89×10^{-2}$ | *R*O- | $1.23×10^{-1}$ |
| *R*O+ | $3.84×10^{-1}$ | *L*O | $4.45×10^{-1}$ | *R*O | $4.54×10^{-1}$ | SO- | $3.71×10^{-1}$ | SO+ | $5.92×10^{-1}$ |
| L5 | | | | | | | | | |
| *L* | $7.44×10^{-4}$ | *R* | $8.92×10^{-13}$ | S | $1.97×10^{-16}$ | L+ | $3.36×10^{-2}$ | L- | $5.21×10^{-1}$ |
| R+ | $3.32×10^{-2}$ | R- | $3.87×10^{-3}$ | L | $4.07×10^{-2}$ | R | $3.19×10^{-4}$ | Mt | $2.83×10^{-5}$ |
| O+ | $4.37×10^{-9}$ | O- | $3.38×10^{-7}$ | O | $4.06×10^{-15}$ | *L*L- | $5.32×10^{-1}$ | *L*L+ | $6.02×10^{-6}$ |
| *L*R- | $6.07×10^{-1}$ | *L*R+ | $8.70×10^{-1}$ | *R*L- | $9.50×10^{-3}$ | *R*L+ | $1.15×10^{-1}$ | *R*R- | $5.79×10^{-5}$ |
| *R*R+ | $7.30×10^{-6}$ | M+ | $2.22×10^{-10}$ | M- | $4.35×10^{-4}$ | M | $3.77×10^{-10}$ | m+ | $3.03×10^{-1}$ |
| m- | $6.74×10^{-2}$ | m | $1.02×10^{-1}$ | *L*O- | $2.23×10^{-1}$ | *L*O+ | $8.95×10^{-7}$ | *R*O- | $2.23×10^{-13}$ |
| *R*O+ | $1.20×10^{-4}$ | *L*O | $2.52×10^{-6}$ | *R*O | $9.45×10^{-17}$ | SO- | $1.28×10^{-12}$ | SO+ | $3.76×10^{-10}$ |

**B. The average decoding performance between tdT+ and tdT- neurons**

| Sensory | | | |
|---|---|---|---|
| L2/3 | | L5 | |
| 0~1 (s) | 1~2 (s) | 0~1 (s) | 1~2 (s) |
| 40,539,$8.29×10^{-2}$ | 40,448,$6.10×10^{-1}$ | 33,314,$5.49×10^{-1}$ | 33,304,$6.75×10^{-1}$ |
| Outcome | | | |
| L2/3 | | L5 | |
| 0~1 (s) | 1~2 (s) | 0~1 (s) | 1~2 (s) |
| 14,79,$1.04×10^{-1}$ | 14,51,$9.52×10^{-1}$ | 12,38,$9.70×10^{-1}$ | 12,55,$2.33×10^{-1}$ |

**C. The information arrival time between tdT+ and tdT- neurons**

| L2/3 | | | L5 | | |
|---|---|---|---|---|---|
| Sensory | Motor | Outcome | Sensory | Motor | Outcome |
| 11,10,$4.20×10^{-2}$ | 11,31,$8.98×10^{-1}$ | 11,41,$5.20×10^{-1}$ | 6,1,$6.25×10^{-2}$ | 6,0,$3.13×10^{-2}$ | 6,7,$5.63×10^{-1}$ |

**D. The average noise correlation between tdT+ and tdT- neurons**

| L2/3 | L5 |
|---|---|
| 40,452,$5.72×10^{-1}$ | 33,351,$2.08×10^{-1}$ |

**E. The common noise source index between tdT+ and tdT- neurons**

| L2/3 | | | L5 | | |
|---|---|---|---|---|---|
| Sensory | Motor | Outcome | Sensory | Motor | Outcome |
| 23,182,$1.81×10^{-1}$ | 26,269,$1.76×10^{-2}$ | 17,77,$9.81×10^{-1}$ | 21,164,$9.18×10^{-2}$ | 19,128,$1.84×10^{-1}$ | 14,81,$7.85×10^{-2}$ |

**Table S7. The comparisons of different response properties and correlation between tdT+ and tdT- neurons in the corticostriatal dataset, related to Fig. 5.** We used Fisher’s exact test to compare the proportions of tdT+ and tdT− neurons in different types of functionally defined neuron populations (**A**) and report the corresponding p values. We used Wilcoxon signed rank test to compare the paired differences between tdT+ and tdT- neurons in the decoding performance (model’s AUC) for sensory or outcome information during each trial stage (**B**), the arrival time of each type of information (**C**), the average noise correlation (**D**), and the common noise source index (**E**), and present as: (N, $W_s$, p).

**A. The difference between the enrichment of tdT+ and tdT- neurons for different types of neurons**

L2/3

| | | | | | | | | | |
|---|---|---|---|---|---|---|---|---|---|
| *L* | $3.05×10^{-1}$ | *R* | $1.28×10^{-2}$ | S | $1.11×10^{-2}$ | L+ | $1.25×10^{-2}$ | L- | $2.25×10^{-1}$ |
| R+ | $6.35×10^{-1}$ | R- | $1.01×10^{-1}$ | L | $4.96×10^{-3}$ | R | $6.77×10^{-1}$ | Mt | $1.74×10^{-2}$ |
| O+ | $1.00×10^{0}$ | O- | $1.00×10^{0}$ | O | $1.00×10^{0}$ | *L*L- | $6.88×10^{-1}$ | *L*L+ | $1.09×10^{-3}$ |
| *L*R- | $1.00×10^{0}$ | *L*R+ | $8.12×10^{-1}$ | *R*L- | $1.34×10^{-2}$ | *R*L+ | $3.18×10^{-1}$ | *R*R- | $6.98×10^{-1}$ |
| *R*R+ | $4.80×10^{-1}$ | M+ | $4.74×10^{-3}$ | M- | $7.77×10^{-1}$ | M | $1.86×10^{-2}$ | m+ | $5.58×10^{-1}$ |
| m- | $2.56×10^{-2}$ | m | $1.84×10^{-1}$ | *L*O- | $1.00×10^{0}$ | *L*O+ | $1.00×10^{0}$ | *R*O- | $1.00×10^{0}$ |
| *R*O+ | $2.06×10^{-1}$ | *L*O | $5.80×10^{-1}$ | *R*O | $5.04×10^{-1}$ | SO- | $5.79×10^{-1}$ | SO+ | $7.35×10^{-1}$ |

L5

| | | | | | | | | | |
|---|---|---|---|---|---|---|---|---|---|
| *L* | $3.58×10^{-1}$ | *R* | $3.13×10^{-1}$ | S | $1.00×10^{0}$ | L+ | $5.29×10^{-2}$ | L- | $5.80×10^{-1}$ |
| R+ | $4.39×10^{-1}$ | R- | $2.66×10^{-1}$ | L | $4.99×10^{-2}$ | R | $8.66×10^{-1}$ | Mt | $1.13×10^{-1}$ |
| O+ | $3.25×10^{-1}$ | O- | $8.99×10^{-1}$ | O | $3.87×10^{-1}$ | *L*L- | $3.50×10^{-1}$ | *L*L+ | $6.09×10^{-1}$ |
| *L*R- | $1.00×10^{0}$ | *L*R+ | $5.85×10^{-1}$ | *R*L- | $8.49×10^{-2}$ | *R*L+ | $8.21×10^{-1}$ | *R*R- | $5.28×10^{-1}$ |
| *R*R+ | $7.70×10^{-1}$ | M+ | $1.00×10^{0}$ | M- | $1.00×10^{0}$ | M | $1.00×10^{0}$ | m+ | $8.63×10^{-1}$ |
| m- | $3.12×10^{-1}$ | m | $8.77×10^{-1}$ | *L*O- | $7.40×10^{-1}$ | *L*O+ | $3.66×10^{-1}$ | *R*O- | $1.00×10^{0}$ |
| *R*O+ | $1.00×10^{0}$ | *L*O | $6.59×10^{-1}$ | *R*O | $1.00×10^{0}$ | SO- | $8.31×10^{-1}$ | SO+ | $4.13×10^{-1}$ |

**B. The average decoding performance between tdT+ and tdT- neurons**

Sensory

| L2/3 | | L5 | |
|---|---|---|---|
| 0~1 (s) | 1~2 (s) | 0~1 (s) | 1~2 (s) |
| $15,55,8.04×10^{-1}$ | $15,54,7.62×10^{-1}$ | $26,40,5.79×10^{-4}$ | $26,41,6.35×10^{-4}$ |

Outcome

| L2/3 | | L5 | |
|---|---|---|---|
| 0~1 (s) | 1~2 (s) | 0~1 (s) | 1~2 (s) |
| $10,3,9.77×10^{-3}$ | $10,16,2.75×10^{-1}$ | $18,55,1.84×10^{-1}$ | $18,50,1.22×10^{-1}$ |

**C. The information arrival time between tdT+ and tdT- neurons**

| L2/3 | | | L5 | | |
|---|---|---|---|---|---|
| Sensory | Motor | Outcome | Sensory | Motor | Outcome |
| $7,2,4.69×10^{-2}$ | $7,18,5.78×10^{-1}$ | $7,19,4.69×10^{-1}$ | $11,21,3.20×10^{-1}$ | $10,16,2.75×10^{-1}$ | $11,38,7.00×10^{-1}$ |

**D. The average noise correlation between tdT+ and tdT- neurons**

| L2/3 | L5 |
|---|---|
| $14,98,2.32×10^{-3}$ | $26,154,5.85×10^{-1}$ |

**E. The common noise source index between tdT+ and tdT- neurons**

| L2/3 | | | L5 | | |
|---|---|---|---|---|---|
| Sensory | Motor | Outcome | Sensory | Motor | Outcome |
| $6,9,8.44×10^{-1}$ | $5,11,4.38×10^{-1}$ | $1,0,1.00×10^{0}$ | $11,42,4.65×10^{-1}$ | $10,48,3.71×10^{-2}$ | $3,3,1.00×10^{0}$ |

**Table S8. The comparisons of different response properties and correlation between tdT+ and tdT- neurons in the OFC dataset, related to Fig. 6.** We used Fisher’s exact test to compare the proportions of tdT+ and tdT− neurons in different types of functionally defined neuron populations (**A**) and report the corresponding p values. We used Wilcoxon signed rank test to compare the paired differences between tdT+ and tdT- neurons in the decoding performance (model’s AUC) for sensory or outcome information during each trial stage (**B**), the arrival time of each type of information (**C**), the average noise correlation (**D**), and the common noise source index (**E**), and present as: (N, $W_s$, p).

| | | | | | |
|---|---|---|---|---|---|
| **A. Comparison between the intra- and inter-laminar noise correlation for sensory neurons (SN)** | | | | | |
| SL L2/3 ~ SL L4 | SL L2/3 ~ SL L5 | SL L4~ SL L5 | SR L2/3 ~ SR L4 | SR L2/3 ~ SR L5 | SR L4~ SR L5 |
| $12,19,1.29×10^{-1}$ | $13,72,6.81×10^{-2}$ | $14,67,3.91×10^{-1}$ | $15,103,1.25×10^{-2}$ | $15,112,1.53×10^{-3}$ | $15,110,2.62×10^{-3}$ |
| SL L2/3 ~ SR L4 | SL L2/3 ~ SR L5 | SL L4~ SR L5 | SR L2/3 ~ SL L4 | SR L2/3 ~ SL L5 | SR L4~ SL L5 |
| $15,33,1.35×10^{-1}$ | $15,89,1.07×10^{-1}$ | $15,89,1.07×10^{-1}$ | $15,80,2.77×10^{-1}$ | $15,78,3.30×10^{-1}$ | $15,28,7.30×10^{-2}$ |
| **B. Comparison between the intra- and inter-laminar noise correlation for left-motor neurons (LN)** | | | | | |
| L+ L2/3 ~ L+ L4 | L+ L2/3 ~ L+ L5 | L+ L4~ L+ L5 | L- L2/3 ~ L- L4 | L- L2/3 ~ L- L5 | L- L4~ L- L5 |
| $14,79,1.04×10^{-1}$ | $13,38,6.35×10^{-1}$ | $14,37,3.58×10^{-1}$ | $12,30,5.19×10^{-1}$ | $13,42,8.39×10^{-1}$ | $12,53,3.01×10^{-1}$ |
| L+ L2/3 ~ L- L4 | L+ L2/3 ~ L- L5 | L+ L4~ L- L5 | L- L2/3 ~ L+ L4 | L- L2/3 ~ L+ L5 | L- L4~ L+ L5 |
| $15,33,1.35×10^{-1}$ | $14,38,3.91×10^{-1}$ | $14,55,9.03×10^{-1}$ | $15,75,4.21×10^{-1}$ | $14,81,7.85×10^{-2}$ | $14,35,2.96×10^{-1}$ |
| **C. Comparison between the intra- and inter-laminar noise correlation for right-motor neurons (RN)** | | | | | |
| R+ L2/3 ~ R+ L4 | R+ L2/3 ~ R+ L5 | R+ L4~ R+ L5 | R- L2/3 ~ R- L4 | R- L2/3 ~ R- L5 | R- L4~ R- L5 |
| $15,49,5.61×10^{-1}$ | $15,37,2.08×10^{-1}$ | $15,79,3.03×10^{-1}$ | $12,68,2.10×10^{-2}$ | $14,86,3.53×10^{-2}$ | $13,69,1.10×10^{-1}$ |
| R+ L2/3 ~ R- L4 | R+ L2/3 ~ R- L5 | R+ L4~ R- L5 | R- L2/3 ~ R+ L4 | R- L2/3 ~ R+ L5 | R- L4~ R+ L5 |
| $15,41,3.03×10^{-1}$ | $15,109,3.36×10^{-3}$ | $15,80,2.77×10^{-1}$ | $15,68,6.79×10^{-1}$ | $15,106,6.71×10^{-3}$ | $15,70,5.99×10^{-1}$ |
| **D. Comparison between the intra- and inter-laminar noise correlation for outcome neurons (ON)** | | | | | |
| O+ L2/3 ~ O+ L4 | O+ L2/3 ~ O+ L5 | O+ L4~ O+ L5 | O- L2/3 ~ O- L4 | O- L2/3 ~ O- L5 | O- L4~ O- L5 |
| $11,35,8.98×10^{-1}$ | $10,38,3.22×10^{-1}$ | $10,53,5.86×10^{-3}$ | $15,55,8.04×10^{-1}$ | $15,73,4.89×10^{-1}$ | $15,64,8.47×10^{-1}$ |
| O+ L2/3 ~ O- L4 | O+ L2/3 ~ O- L5 | O+ L4~ O- L5 | O- L2/3 ~ O+ L4 | O- L2/3 ~ O+ L5 | O- L4~ O+ L5 |
| $14,71,2.68×10^{-1}$ | $13,52,6.85×10^{-1}$ | $13,39,6.85×10^{-1}$ | $14,41,5.02×10^{-1}$ | $13,51,7.35×10^{-1}$ | $13,58,4.14×10^{-1}$ |

**Table S9. The comparison between the intra- and inter-laminar noise correlation for SN (A), LN (B), RN (C), and ON (D), related to Fig. 7.** We used Wilcoxon signed rank test to compare the paired differences, and present as: (N, $W_s$, p).
